# Organoid-learned inference of microenvironment states reveals niche-directed therapeutic vulnerabilities

**DOI:** 10.64898/2026.12.12.773424

**Authors:** Shady Adnan-Awad, Avery Buchanan, Rhea Bhalla, Hannah Åbacka, Yuqi Shen, Jasmeet S. Reyat, Sandeep Potluri, Kristian Gurashi, Stephanie C. Walton, Peilin Chen, Daniel North, Edmund Watson, Charlotte K. Brierley, Bethan Psaila, Sophie G. Kellaway, Rebecca Crossley, Adam Mead, Sarah Gooding, Abdullah O. Khan

## Abstract

The tumour microenvironment shapes cancer progression and therapeutic resistance yet remains poorly captured in conventional patient profiling. Here, we establish patient-engrafted human bone marrow chimeroids as an experimental reference linking haematopoietic transcription to disease-associated niche states. Paired single-cell sequencing across four blood cancers reveals distinct remodelling programmes, including divergent fibro-inflammatory responses in myelofibrosis and secondary acute myeloid leukaemia (sAML). We develop OLiMPUS (**O**rganoid-**L**earned **iMPU**tation of niche **S**tates), a model that imputes experimentally defined niche programmes from haematopoietic transcription alone. In independent patient datasets lacking direct niche measurements, OLiMPUS recovers selected disease-associated programmes, including a mast-associated state across myeloma progression without directly sampled mast cells. We validate two niche-directed targets: cyclooxygenase-2/prostaglandin signalling in multiple myeloma and activin-associated signalling in sAML, demonstrating that pharmacological inhibition reduces malignant-cell growth. Together, we establish a framework to infer unmeasured niche states from organoid-learned relationships and functionally interrogate therapeutic vulnerabilities in a patient-relevant preclinical model.

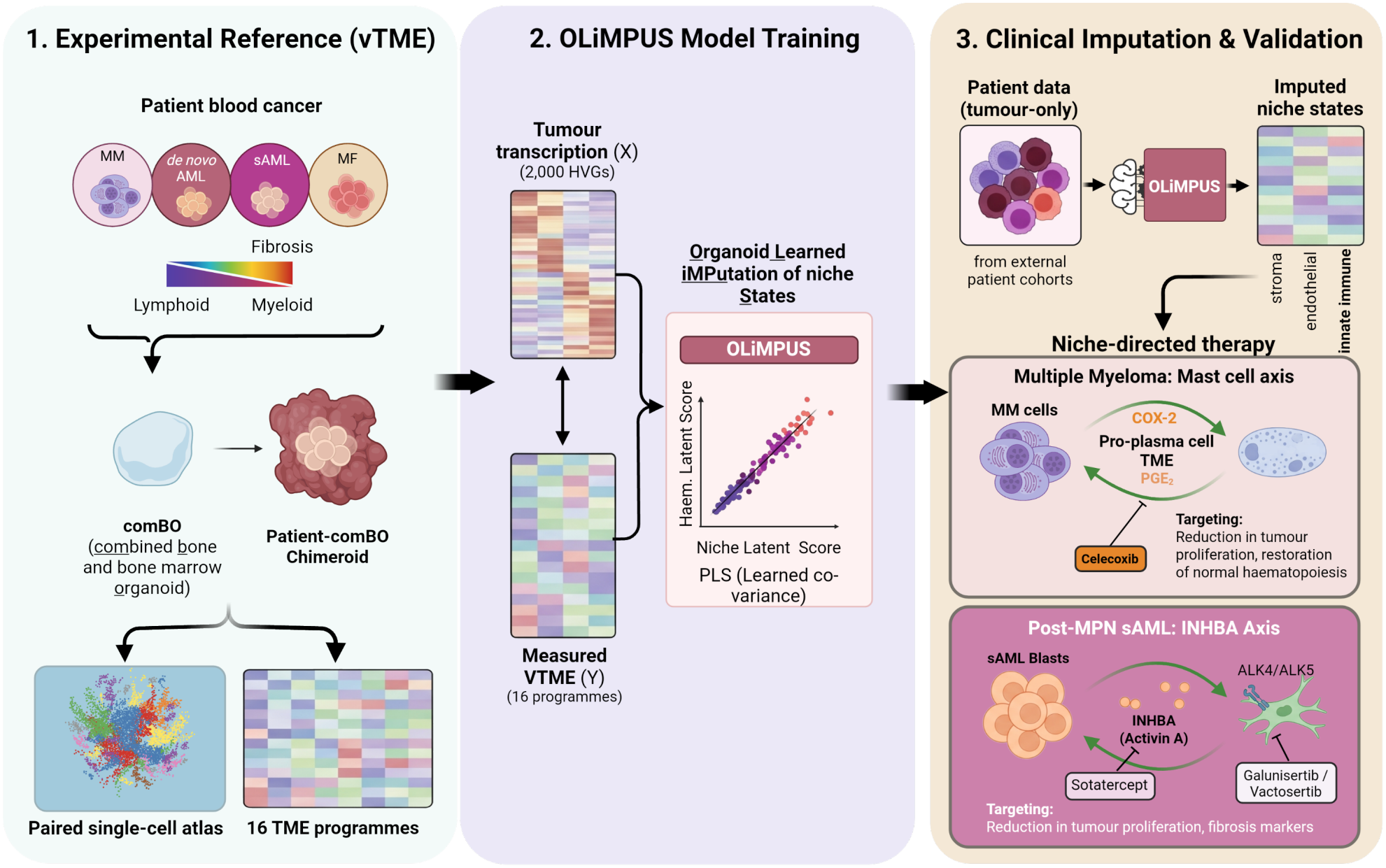

**Highlights:** • Chimeroids generate a paired tumour and niche single cell atlas across four blood cancers

• A virtual tumour microenvironment captures shared and disease-specific niche states

• OLiMPUS imputes niche programmes from patient haematopoietic data alone

• Organoid-guided analysis identifies therapeutic vulnerabilities in myeloma and AML

## Introduction

The tumour microenvironment (TME) is an active determinant of oncogenesis, disease progression and therapeutic response across cancers ^1–3^. Remodelling in the intimately linked immune, stromal and vascular compartments of the TME can both support and constrain malignant clones, contributing to disease evolution, therapeutic resistance and relapse ^4–6^. Yet despite this established relationship, how malignant cells remodel their surrounding microenvironment, and how these responses subsequently influence disease progression and therapeutic resistance, remains poorly understood.

Two interlinked obstacles have limited progress. First, our understanding of the human TME remains predominantly observational. Single-cell atlases have transformed our ability to characterise tissue composition and transcriptional states, but conventional patient datasets represent snapshots of established disease, in which the respective contributions of malignant cells and their surrounding niche are difficult to disentangle ^7^. Furthermore, tissue processing and cell-isolation strategies systematically alter the cellular populations that are recovered, with granulocytes, stromal and vascular populations particularly poorly represented in routine sampling ^8–10^. These sampling biases propagate into the increasingly sophisticated computational models trained on such datasets, including single-cell foundation and virtual-cell models ^11–13^. Recent approaches, including sample-level embeddings, have demonstrated that important biological variation can be recovered from cellular distributions obscured by conventional case-control analyses ^14^. However, even the most sophisticated representation remains constrained by the biological compartments captured in the underlying data and cannot separate cause from effect.

The second obstacle is experimental. Murine niche studies have established much of our understanding of stromal organisation and haematopoietic regulation, yet species-specific differences in immune and stromal biology limit their translation to human disease ^15,16^. Human *in vitro* systems provide an increasingly powerful alternative, but often lack the cellular complexity required to capture interactions across immune, vascular and tissue-specific stromal compartments ^17,18^. Patient-derived tumour organoids retain important features of malignancy but frequently lack the native microenvironment, despite recent progress in incorporating immune and vascular components ^19,20^.

The unmet need is therefore not simply for more complex human models, but for experimental approaches that combine multicompartment tissue complexity with the control required to perturb and resolve disease-associated interactions. Such systems could provide paired measurements of malignant haematopoiesis and its surrounding microenvironment, generating an experimentally defined reference against which disease-specific remodelling can be distinguished from shared niche responses. Integrating these measurements with computational inference offers a route to recovering microenvironmental information absent from conventional patient datasets, enabling new strategies to identify niche-directed therapeutic vulnerabilities.

We set out to address these challenges using blood cancers as an exemplar. Haematological malignancies encompass an exceptionally well-characterised range of genetic drivers and disease phenotypes ^21–23^, yet are shaped by an incompletely understood relationship with the bone marrow microenvironment influencing disease progression, therapeutic resistance and relapse ^24^. Marrow sampling is invasive, aspirates incompletely recover the surrounding stromal and vascular compartments, and *in situ* approaches (e.g. spatial transcriptomic analysis of trephines), while increasingly informative, require extensive tissue processing and capture a microenvironment that may already have undergone profound disease-associated remodelling^25–27^. These challenges are exemplified by myelofibrosis (MF) and its transformation to secondary acute myeloid leukaemia (sAML), where inflammation, fibrosis and clonal evolution are intimately linked, and by multiple myeloma (MM), which engages the same marrow environment through biologically distinct mechanisms ^28,29^. Together, these malignancies offer an opportunity to examine how diverse haematopoietic diseases remodel a shared human microenvironment.

We used combined bone and bone marrow organoids (comBOs), comprising haematopoietic, innate immune, stromal, vascular and bone-lineage compartments within a single culture, as a common experimental reference for disease-associated niche remodelling ^30^. By engrafting primary patient material from MF, sAML, *de novo* AML (*dn*AML) and MM into this system, we generated a unified, multicompartment single-cell atlas in which donor-derived haematopoietic cells and the organoid-derived niche could be independently resolved. This enabled us to measure how a common human microenvironment is remodelled across distinct malignancies, resolving shared and disease-specific niche responses while establishing paired transcriptional measurements of donor-derived cells and the microenvironment they remodel.

We used these paired measurements to construct a virtual tumour microenvironment (vTME), organising experimentally measured niche states into a shared phenotypic landscape defined by 16 transcriptional programmes encompassing canonical niche functions and data-derived disease-associated responses. Using this experimental reference, we developed OLiMPUS (Organoid-Learned iMPUtation of niche States), a machine-learning framework that learns which microenvironmental programmes can be inferred from haematopoietic transcripts alone. We demonstrate that selected niche states remain recoverable in independent patient datasets where the corresponding microenvironment was not directly sampled. Most strikingly, we reveal a mast-associated inflammatory programme across myeloma progression. We then return to the experimental system to functionally interrogate two distinct niche-associated therapeutic vulnerabilities: a mast-associated cyclooxygenase-2 (COX-2)/prostaglandin axis in MM and activin/ transforming growth factor-β (TGF-β) receptor-associated stromal signalling in sAML.

Here, we establish an integrated experimental–computational strategy in which engineered human tissues provide a measured reference for inferring disease-associated microenvironmental states that are not directly accessible from patient samples. By linking experimentally measured niche remodelling to the haematopoietic transcriptional states that accompany it, this approach extends microenvironmental analysis to patient datasets in which the niche is not directly sampled, while enabling the resulting therapeutic hypotheses to be functionally interrogated. Although developed here using blood cancers and the bone marrow niche, the underlying principle is more broadly applicable: engineered human tissues can provide paired experimental measurements from which biological states absent from routine patient sampling may be inferred and functionally interrogated.

## Results

### A single-cell chimeroid atlas of disease-driven bone marrow niche remodelling

To resolve how distinct blood cancers remodel a shared human bone marrow microenvironment, we engrafted comBOs with primary patient cells from four disease contexts: myelofibrosis (MF, n = 4, JAK2^V617F+^), secondary acute myeloid leukaemia (sAML, n = 4, post-blast-phase myeloproliferative neoplasms), *de novo* AML (*dn*AML, n = 2, TP53-mutant), and multiple myeloma (MM, n = 3, all with gain 1q21), alongside healthy donor controls (HD, n = 5) and un-engrafted organoids (n = 6) (**Fig. 1a, Table S1**). Organoids were generated from two independent hiPSC lines under identical experimental conditions (detailed in Materials and Methods). Confocal imaging confirmed engraftment of CFSE-labelled leukaemic cells (**Fig. 1b(i)**), and demonstrated disease-associated tissue remodelling, including collagen deposition and α-smooth muscle actin (α-SMA) expression in MF chimeroids (**Fig. 1b(ii)**), consistent with our previous findings ^31^. After two weeks of co-culture, single-cell RNA sequencing across all chimeroids yielded an integrated atlas of 324,301 cells (238,337 iPSC-derived niche cells and 85,964 donor-derived cells) (**Fig. 1c, Fig. S1a**).

**Figure 1.**
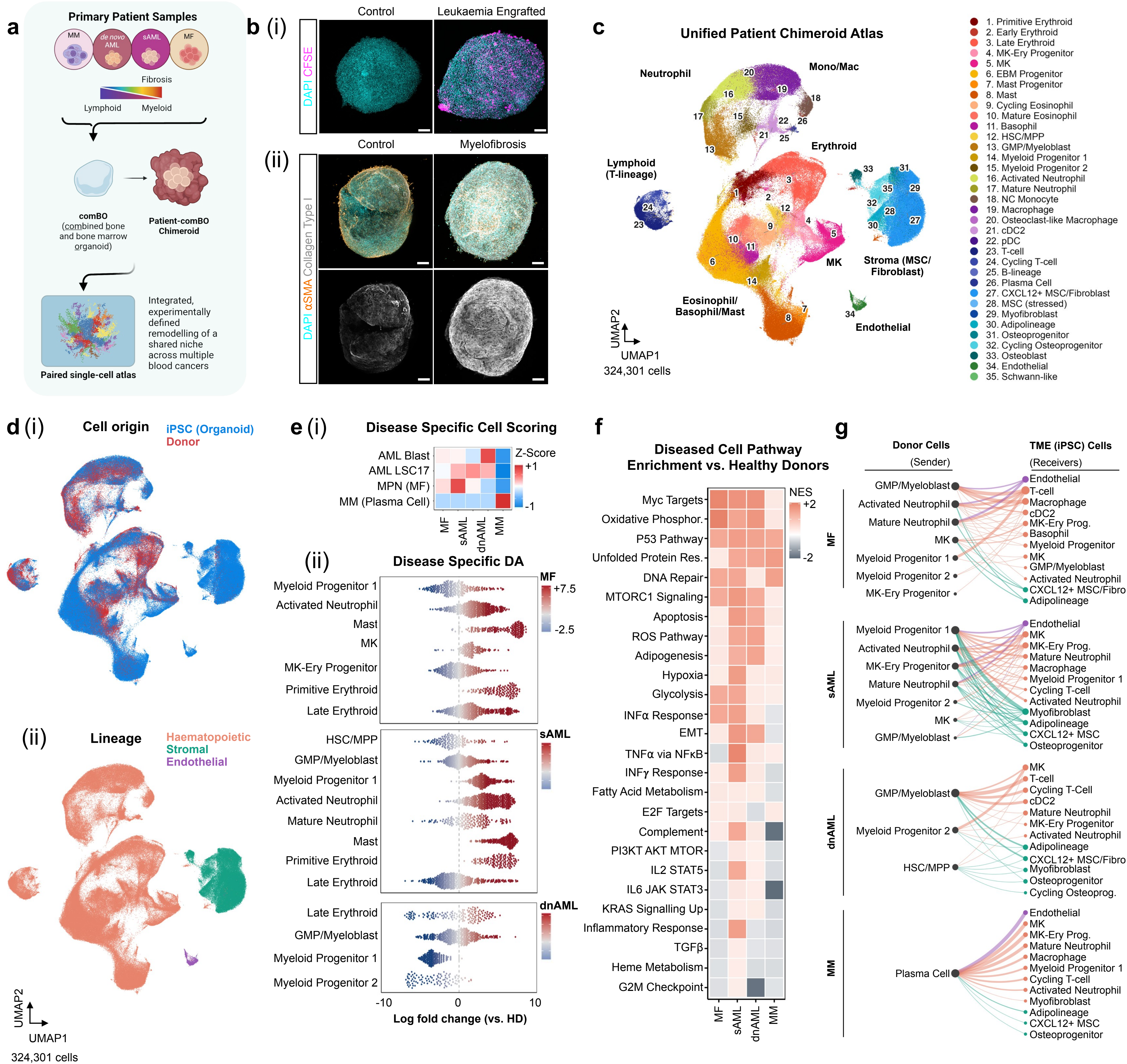
Generation and validation of a patient chimeroid atlas. **(a)** Schematic of experimental design. Primary cells from patients with myelofibrosis (MF, n = 4), secondary acute myeloid leukaemia (sAML, n = 4), *de novo* AML (n = 2), and multiple myeloma (MM, n = 3) were engrafted into comBOs generated from two independent hiPSC lines. Healthy donor (HD, n = 5) and unengrafted (n = 6) comBOs were included as controls. Created using Biorender.com. **(b)** Representative confocal imaging of (**i**) fluorescently labelled donor cells populating the organoid, with (**ii**) patient derived MF cells inducing hallmark remodelling, evident by increased levels of α-smooth muscle actin (αSMA) and type I collagen proteins, in contrast with control organoids. **(c)** Uniform manifold approximation and projection (UMAP) of an integrated chimeroid atlas (324,301 cells) with cluster annotation informed by canonical gene and marker expression. Megakaryocyte (MK), eosinophil-basophil-mast (EBM), haematopoietic stem cell (HSC), multipotent progenitor (MPP), granulocyte-monocyte progenitor (GMP), non-classical (NC), type 2 conventional dendritic cell (cDC2), plasmacytoid dendritic cell (pDC), mesenchymal stromal cell (MSC). **(d)** Three-layer disease-split UMAPs of the integrated chimeroid atlas defining (**i**) donor (red) or iPSC (organoid, blue) origin of cells and (**ii**) lineage (haematopoietic compartment = coral), stromal = green, endothelial = purple). **(e)** (**i**) UCell disease-identity scoring confirms that donor cells retain their disease specific phenotypes. Heatmap of UCell enrichment scores for curated disease signatures (AML blast: *CD34, KIT, CTSG, CD33, CLEC12A, FLT3, HOXA9, MEIS1, WT1*; MPN/MF: *JAK2, CALR, MPL, NFE2, GATA1, TAL1, PIM1, CISH*; MM plasma: *XBP1, PRDM1, IRF4, MZB1, SDC1, TNFRSF17, SLAMF7*). Per-row z-scoring across diseases. (**ii**) MiloR differential abundance beeswarm plots demonstrating disease specific enrichment in the donor compartment (e.g. myeloid/MK-ery expansion in MF-chimeroids, GMP/Myeloblast expansion in sAML). Myeloproliferative neoplasm (MPN), 17-gene leukaemic stem cell (LSC17). **(f)** fast gene set enrichment analysis (fGSEA) heatmap plotting significantly enriched gene sets within the donor compartment of each diseased chimeroid, highlighting disease agnostic pathways (e.g. P53, Myc targets, oxidative phosphorylation, Unfolded protein response, TNFa) enriched in diseased vs. healthy donor engrafted chimeroids. Normalised enrichment score (NES). **(g)** Consensus cell-cell communication (predicted ligand receptor) interactions driven by donor cells across all chimeroid conditions highlighting key driver cells (e.g. plasma cells in MM, myeloblasts in *de novo* AML) and their interactions with the tumour microenvironment as modelled by the organoid system. Tumour microenvironment (TME)

We annotated 35 cell types across haematopoietic (haematopoietic stem cells/multipotent progenitors, myeloid progenitors, eosinophil and mast lineages, neutrophils, monocytes, macrophages, dendritic cells, erythroid, megakaryocyte, T/natural killer cells, and plasma cells) and stromal (mesenchymal stromal subtypes, CXCL12^+^ reticular cells, adipolineage, myofibroblast, endothelial, and Schwann-like populations) compartments based on canonical marker expression (**Fig. S1b,** sample level population distribution in **Fig. S1c,d**). The populations present were consistent with the cellular diversity previously described in comBOs^30^ (Shen et al., 2026, **Fig. S2**). We then used Souporcell demultiplexing to separate donor cells from the iPSC/organoid cells comprising the niche ^32,33^ **(Fig. 1d(i)**).

We next asked whether engrafted donor cells retained their disease-defining transcriptional identity. UCell scoring revealed distinct disease-associated signatures within donor cells across the four sets of chimeroids ^34^ (**Fig. 1e(i)**). An AML transformation signature comprising inflammatory and tumour suppressor axis genes (*TNF, CDKN2A, SOCS1, WT1*) and transformation-associated transcription factors (*VEGFA, MAFG, CEBPB, IL3RA*) was selectively elevated in sAML and AML *de novo* donor cells relative to HD cells. An AML blast signature gene set (e.g., *MNX1, PRDM16, HOX*) was selectively enriched in *dn*AML donor cells. A myeloproliferative neoplasm-associated megakaryocyte (MPN/MK) signature built from megakaryocyte (MK) and erythroid lineage markers (*GATA1, NFE2, PF4, VWF, HBB, SELP, THBS1*) was highest in MF, consistent with Janus kinase 2 (JAK2) related aberrant expansion of these lineages. Post-myeloproliferative neoplasm (MPN) sAML retained an intermediate signal for these gene sets consistent with its post-MPN origin. MM donor cells showed the expected selective enrichment of a malignant plasma cell identity signature (*XBP1, PRDM1, IRF4, MZB1, SDC1, TNFRSF17, SLAMF7*) ^35^ (**Fig. 1e(ii)**). Together, these findings demonstrate that donor cells retain distinct disease-associated transcriptional signatures after engraftment.

Differential abundance analysis (MiloR) revealed disease-specific population expansions and depletions relative to HD chimeroids ^36^ (**Fig. 1e(ii)**). MF donor populations demonstrated an enrichment of myeloid lineages consistent with the lineage bias characteristic of MPN ^37^. sAML donor cells showed differential abundance across blast/progenitor, consistent with blast expansion, alongside residual MPN-associated MK/erythroid expansion. In contrast, *dn*AML showed expansion of granulocyte-monocyte progenitor (GMP)/myeloblast, haematopoietic stem cell (HSC)/multipotent progenitor (MPP) and macrophage populations. As MM engrafted cells were primarily plasma cells, donor level MiloR was not plotted for these samples.

HD engraftment itself substantially altered niche composition, but in a markedly different direction to disease. Compared to unengrafted organoids, HD chimeroids demonstrated a depletion of resident immune populations and an enrichment of cycling osteoprogenitors (**Fig. S3**). We therefore used HD-engrafted chimeroids as the reference for disease-associated comparisons, allowing the effects of malignant engraftment to be distinguished from those associated with the process of donor cell engraftment.

Gene set enrichment analysis (fGSEA)^38^ of donor haematopoietic cells revealed distinct pathway architectures across diseases when compared to HD cells (**Fig. 1f**): MF donor cells were dominated by oxidative phosphorylation and mitochondrial electron transport (normalised enrichment score (NES) +2.4–2.6, significant across 17/18 clusters), consistent with the metabolic demands of expanded MK-erythroid lineages. In contrast, sAML donor cells showed enrichment of tumour necrosis factor-α (TNFα) signalling via nuclear factor κB (NF-κB) (NES +1.96) and nuclear factor erythroid 2-related factor 2 (NRF2)-mediated oxidative stress response (NES +1.99), reflecting an inflammatory transformation programme. *dn*AML shared proteasomal and ubiquitin-dependent degradation signatures with sAML but showed additional enrichment of cell-cycle and mRNA-regulatory programmes, consistent with blast proliferation. These pathway signatures (metabolic in MF, inflammatory in sAML, proliferative in *dn*AML) reinforce that donor haematopoietic cells maintain distinct biology when cultured in comBO.

To measure disease-specific interactions between malignant patient cells and the engineered bone marrow microenvironment, we applied LIgand-receptor ANalysis frAmework (LIANA), a computational framework for inferring cell-cell communication from single-cell transcriptomic data. LIANA identified disease-specific patterns of predicted cell-cell communication between donor haematopoietic cells and the organoid-derived niche ^39^ (**Fig. 1g**). In MF and sAML, myeloid cells interacted with receiver cells across the haematopoietic and stromal compartments, while in *dn*AML, GMP/myeloblast, HSC/MPP and myeloid progenitors were the main donor source of signal. In MM samples, plasma cells drove significant remodelling across the organoid haematopoietic and stromal compartments. Together, these analyses establish that engrafted donor cells retain their disease-defining biology on a shared organoid background. Consequently, the microenvironmental differences dissected below can be attributed to the engrafted disease rather than to donor-intrinsic variation.

### Distinct malignancies drive divergent remodelling of a shared bone marrow niche

We next examined how each malignancy remodelled the same experimental bone marrow niche, comprising innate, stromal and endothelial compartments (**Fig. 2**). Differentially expressed gene (DEG) analysis of niche cells revealed both pan-disease and disease-restricted transcriptional responses (**Fig. 2a**). DEG overlap (UpSet) analysis identified 1,390 MM-specific, 201 sAML-specific, 109 dnAML-specific and 39 MF-specific differentially expressed genes, alongside a core of 273 genes shared across all four malignancies (adjusted P < 0.05). Thus, although all four malignancies induced a common set of transcriptional changes within the same experimental niche, each also elicited a disease-restricted response.

**Figure 2.**
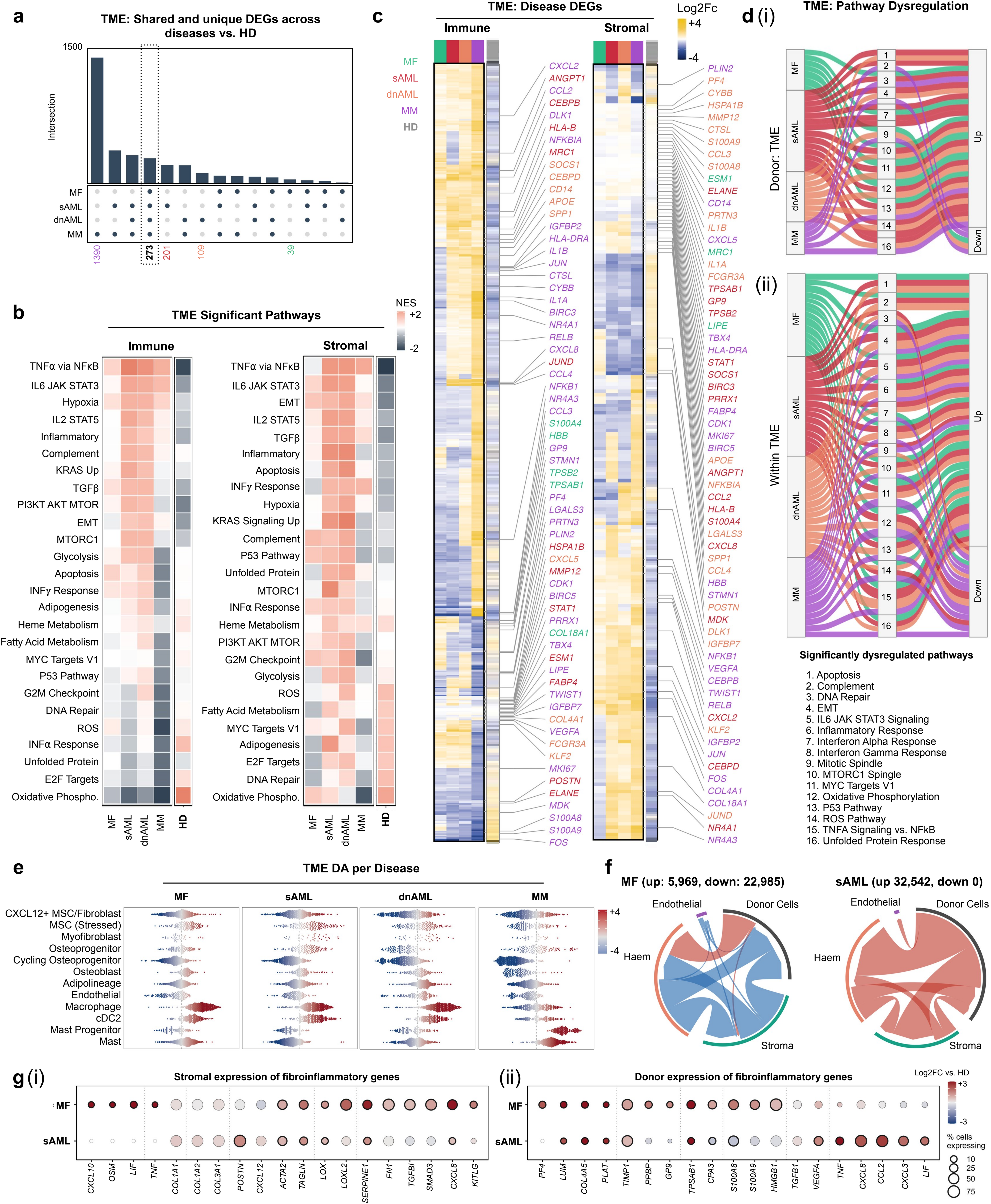
Disease-specific remodelling of the chimeroid tumour microenvironment. **(a)** UpSet plot of DEG overlap across disease chimeroids (vs. healthy donor, HD). Niche remodelling is predominantly disease-private: 1,390 MM-specific, 201 sAML-specific, 109 *de novo* AML-specific and 39 MF-specific DEGs against a shared core of 273 genes common to all four (per-cluster Wilcoxon within the iPSC niche, |log2FC| > 0.5, Padj < 0.05). Myelofibrosis (MF), secondary acute myeloid leukaemic (sAML), *de novo* acute myeloid leukaemia (dnAML), multiple myeloma (MM). Differentially expressed genes (DEGs). **(b)** fGSEA heatmaps of Hallmark pathway enrichment within the TMEs of patient engrafted chimeroids organoids (immune and stromal). (Colour coded by normalized enrichment scores (NES)). Tumour microenvironment (TME). **(c)** Heatmaps of differentially expressed genes across disease chimeroids within both immune and stromal compartments. Callouts are colour coded by disease. **(d)** Sankey plots of major cell-cell interaction pathways within disease TMEs. **(e)** Differential abundance beeswarm plots mapping the enrichment of TME cells within each chimeroid setting. Mesenchymal stromal cell (MSC), type 2 conventional dendritic cell (cDC2). **(f)** Circos plots focusing on dysregulation in MF and sAML compared to HD, wherein dramatically different effects on the microenvironment are observed. **(g)** Compartment-resolved remodelling distinguishes MF from sAML. Expression changes relative to healthy-donor controls in (i) pooled iPSC stroma and (ii) pooled donor haematopoietic compartment, for MF and sAML. Fill, log2 fold change versus HD (capped at ±3); size, percentage of cells in the disease arm expressing the gene; black ring, strong differential expression (padj < 0.05 and |log2FC| ≥ 0.5); open grey circle, gene not returned by the test. Wilcoxon rank-sum, 5,000 cells per arm, downsampled per sample. Dotted lines separate gene groups.

fGSEA further characterised the pathways underlying these niche responses across immune and stromal compartments ^38^ (**Fig. 2b**). Canonical inflammatory and remodelling pathways, including TGF-β, TNFα/NF-κB and interleukin-6 (IL-6)/JAK/signal transducer and activator of transcription 3 (STAT3) signalling, were enriched across multiple malignancies, but their enrichment patterns varied between diseases. These differences were particularly apparent between MF and post-MPN sAML, which exhibited contrasting inflammatory, proliferative and stromal remodelling signatures despite their shared disease origins. Conversely, sAML shared several pathway enrichment signatures with dnAML, despite its closer disease relationship to MF.

To resolve these pathway-level differences at the individual gene level, we assessed differential expression of individual genes in the innate and stromal compartments. We found disease-dependent inflammatory, matrix-associated and vascular transcriptional responses across diseases when compared to HD engrafted comBOs (**Fig. 2c**). Disease-associated transcriptional differences encompassed inflammatory mediators, immediate-early response genes, extracellular matrix components and vascular-associated transcripts. In the stromal compartment, MF was associated with differential expression of *NR4A1*, *NR4A3* and *KLF2*, while sAML showed changes in *CXCL8*, *VEGFA*, *TWIST1* and *PRRX1*. Within the immune compartment, MF demonstrated an NF-κB/immediate-early response signature, including *NFKB1*, *NFKBIA*, *FOS* and *JUN*. These responses differed from those by induced by HD engraftment **(Fig. 2b, 2c**). On average, 71-82% of disease-associated DEGs were not shared with the healthy-engraftment response, indicating that most malignancy-associated transcriptional changes were not observed in HD engrafted samples **(Fig. S3**).

These transcriptional differences were accompanied by disease-dependent patterns of predicted intercellular communication. Ligand–receptor analysis using LIANA indicated disease-specific communication architectures between donor haematopoietic cells and the iPSC-derived niche, as well as within the niche itself ^39^ (**Fig. 2d**). Pathway-level decomposition of differentially ranked ligand–receptor pairs revealed distinct functional biases: MF exhibited both increased and decreased predicted interactions across chemokine, adhesion and inflammatory pathways, whereas sAML and *dn*AML showed broader increases across chemokine, immune-recognition and inflammatory signalling axes. In MM, increased interactions were preferentially associated with extracellular matrix and adhesion pathways from the niche towards donor haematopoietic cells. Relative to HD controls, 4,398 donor-to-niche interactions were enriched across the four malignancies (MF 1,511; MM 1,136; sAML 1,056; *dn*AML 695), distributed across the haematopoietic (2,344), stromal (1,655) and endothelial (399) compartments of the organoid-derived niche.

Disease-associated transcriptional remodelling was accompanied by changes in niche cellular composition (**Fig. 2e**). Notable examples included the enrichment of mast cells and mast progenitors alongside depletion of osteoprogenitor populations in MM, while myeloid malignancies showed enrichment of innate immune populations, particularly macrophages.

These findings indicate that disease-associated niche remodelling involves both changes in cellular abundance and altered transcriptional activity within retained populations.

### Related myeloid malignancies exhibit divergent fibro-inflammatory niche responses

We next focused on MF and post-MPN sAML, representing chronic and leukemically transformed states of MPN-associated disease, respectively, in which inflammation, fibrosis and malignant evolution are closely associated ^28^. Despite this relationship, MF and sAML exhibited different patterns of predicted intercellular communication, prompting us to examine how each disease engaged the shared experimental niche. Delta-rank-weighted chord diagrams resolved these differences to specific cellular routes (**Fig. 2f**). MF exhibited a predominance of reduced predicted interactions relative to HD controls, whereas sAML showed broader increases in inferred signalling between donor haematopoietic cells and the organoid-derived niche. Thus, despite their related disease origins and shared association with marrow fibrosis, MF and sAML exhibited different patterns of predicted haematopoietic-niche communication ^40^.

To investigate the transcriptional correlation of these signalling differences, we examined fibro-inflammatory gene expression across donor haematopoietic and organoid-derived stromal compartments (**Fig. 2g**). Both MF and sAML exhibited inflammatory and matrix-associated transcriptional responses, but the contributing genes and their distribution between compartments differed. Within the stromal compartment, inflammatory mediators (*CXCL10*, *TNF*, *OSM*, *LIF*) and genes associated with extracellular matrix organisation and remodelling (*LOXL2*, *FN1*, *TGFBI*, *SMAD3*) exhibited disease-dependent expression patterns. In the donor compartment, MF showed prominent expression of matrix and matrix-turnover-associated genes (*LUM*, *COL4A5*, *PLAT*, *TIMP1*), alongside megakaryocyte granule genes (*PF4*, *PPBP*, *GP9*) and inflammatory alarmins (*S100A8*, *S100A9*, *HMGB1*). By comparison, sAML exhibited a different inflammatory profile, including *TNF*, *CXCL8*, *CCL2* and *LIF*. These findings indicate that MF and sAML engage overlapping fibro-inflammatory processes through different patterns of haematopoietic and stromal gene expression.

Both MF and sAML engraftment induced structural and protein-level fibrosis, consistent with the fibrotic remodelling associated with these malignancies ^31,41^ (**Fig. 1b**). Despite this shared phenotype, their fibro-inflammatory transcriptional responses differed in their distribution across donor haematopoietic and organoid-derived stromal compartments, alongside contrasting patterns of predicted intercellular communication. These findings suggest that a common fibrotic niche phenotype can arise alongside different cellular organisations of fibro-inflammatory signalling. Such differences are difficult to resolve in primary marrow, where haematopoietic and stromal compartments share an extended history of disease-associated remodelling.

### A virtual tumour microenvironment resolves disease-specific remodelling across a shared phenotypic landscape

To capture disease-associated niche remodelling beyond individual cell types and genes, we constructed a vTME comprised of 16 transcriptional modules (**Fig. 3a**). This framework combines eight literature-curated programmes representing established niche functions with eight data-driven programmes derived from the chimeroid transcriptomic atlas. Together, these modules provide a common transcriptional reference for quantifying disease-associated changes across the immune, stromal and vascular compartments.

**Figure 3.**
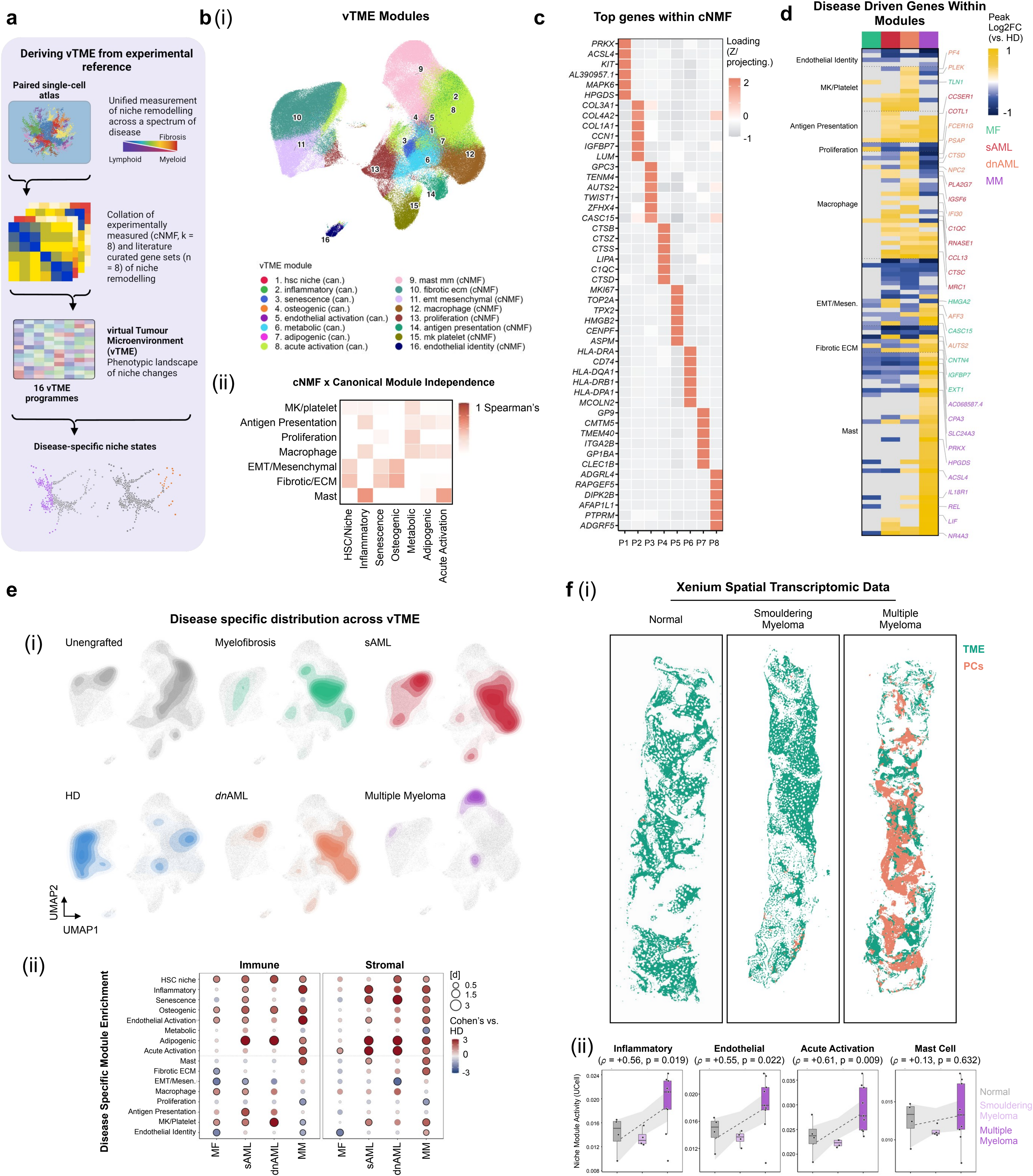
A virtual tumour microenvironment (vTME) resolves disease-associated remodelling across a shared phenotypic niche landscape. **(a)** Schematic of vTME construction. Eight data-driven transcriptional programmes derived by consensus non-negative matrix factorisation (cNMF) of the integrated patient-chimeroid atlas were combined with eight literature-curated canonical niche programmes to generate a 16-module reference for quantifying disease-associated microenvironmental states. Created using Biorender.com **(b)** (**i**) UMAP embedding of niche cells in the 16-dimensional vTME programme-score space (eight curated and eight cNMF modules; z-scaled), coloured by dominant cNMF programme (K = 8). The landscape is continuous rather than discretely clustered, with condition groups overlapping extensively (mean silhouette = −0.048; PERMANOVA R² = 0.058, P = 0.005, the minimum attainable with 199 permutations; adonis2 on 15,000 cells, 2,500 from each of six condition groups). (**ii**) Pairwise Spearman correlations between per-cell AUCell scores, cNMF versus curated programmes, showing limited cross-family redundancy (median cross-family ρ = 0.04; mean |ρ| = 0.17). Within-family correlations, not plotted, are no lower (median ρ = 0.10). The strongest cross-family association was between the mast and canonical inflammatory programmes (ρ = 0.60), which share five NF-κB genes. Haematopoietic stem cell (HSC), epithelial-mesencyman transition (EMT), megakaryocyte (MK), extracellular matrix (ECM). **(c)** Heatmap of the highest-loading genes defining each of the eight cNMF programmes (P1–P8). Genes are grouped by programme, with colour indicating standardised gene-loading values. **(d)** Disease-associated transcriptional changes within vTME modules. Heatmap of module-associated genes differentially expressed relative to healthy-donor (HD) chimeroids (adjusted P < 0.05; |log₂FC| ≥ 0.5). Colour indicates the peak log₂ fold change across significant niche-cell clusters; grey denotes genes without significant differential expression. Genes are grouped by their corresponding vTME programme. MF, n = 4; sAML, n = 4; dnAML, n = 2; MM, n = 3; HD, n = 5. **(e)** (**i**) Disease-specific distribution of niche cells across the shared vTME landscape, shown as UMAP density projections for unengrafted organoids, HD, MF, secondary AML (sAML), *de novo* AML (dnAML) and multiple myeloma (MM). (**ii**) Compartment-resolved disease-associated shifts in vTME programme activity relative to HD, shown separately for immune and stromal niche populations. Colour indicates the magnitude and direction of the standardised effect (Cohen’s d), with point size representing effect magnitude. Programmes are grouped by functional annotation. **(f)** Independent spatial assessment of vTME programmes in primary human marrow using Xenium spatial transcriptomics (GSE299207; 19 captures). (**i**) Representative spatial maps of normal marrow, smouldering myeloma and established MM, distinguishing tumour microenvironment (teal) from plasma-cell/tumour regions (coral). (**ii**) Distribution of UCell module scores across disease stages for inflammatory/NF-κB, endothelial activation, acute activation and mast-associated programmes. Plasma cells (PCs).

The literature-curated modules encompassed HSC niche, inflammatory, senescence, osteogenic, endothelial, metabolic, adipogenic and acute-activation programmes ^15,16,42–46^ (**Fig. 3b; Table S3**). To complement these, we performed consensus non-negative matrix factorisation (cNMF) on 30,000 sample-balanced niche cells (1,250 cells from each of 24 samples), identifying eight additional programmes encompassing MK/platelet activity, antigen presentation, proliferation, macrophage-associated responses, mesenchymal remodelling, fibrotic extracellular matrix and mast-cell-associated transcription (**Fig. 3b,c; Table S3, Fig. S4a**). Across 238,337 cells, per-cell AUCell scores showed limited correlation between the curated and cNMF programme families (median cross-family Spearman ρ = 0.04; mean |ρ| = 0.17), comparable to correlations within either family (median ρ = 0.10). Together with minimal gene-set overlap (maximum cross-family Jaccard index = 0.07), these findings support the complementarity of curated and data-driven programmes, while retaining biologically meaningful associations between selected modules (**Fig. 3b(ii)**). The strongest cross-family association was observed between the mast and canonical inflammatory programmes (ρ = 0.60), partly reflecting shared NF-κB-associated genes (*NFKBIZ, PTGS2, REL, TNFAIP3* and *TRAF1*).

Programme-specific gene loadings further resolved the transcriptional features defining each data-driven module (**Fig. 3c**).

Having established the vTME architecture, we examined how disease-associated transcriptional changes mapped onto these shared programmes. Differential expression across MF, sAML, *dn*AML) and MM revealed distinct patterns of gene regulation within individual modules (**Fig. 3d**). Shared niche programmes therefore captured distinct disease-associated transcriptional responses within a common phenotypic framework.

Projection of niche cells onto the vTME landscape revealed overlapping but distinct distributions across the four malignancies, indicating that disease-associated remodelling alters the representation of shared transcriptional states rather than generating entirely disease-restricted populations (**Fig. 3e(i)**). Quantification of module enrichment relative to HD controls further resolved disease-associated differences across immune and stromal compartments (**Fig. 3e(ii)**). Within the immune compartment, HSC-niche, osteogenic and endothelial-activation programmes were represented across multiple diseases, whereas adipogenic activity was prominent in both AML groups. MK/platelet and macrophage-associated programmes were enriched predominantly in myeloid malignancies, while the mast-associated programme was dominant in MM. Within the stromal compartment, both AML groups shared adipogenic, acute-activation and senescence-associated signatures. Inflammatory and HSC-niche programmes were also represented across diseases, although the magnitude of their enrichment relative to HDs varied by disease context. These findings demonstrate that malignant engraftment produces distinct combinations of shared niche programmes, with disease-dependent differences in their magnitude, cells of origin, and driver genes.

We next assessed whether the chimeroid-defined programmes were detectable in primary human marrow. Conventional haematological datasets are obtained from bone marrow aspirate, which incompletely captures stromal and other niche populations ^47^. We therefore examined an independent spatial transcriptomic dataset spanning normal marrow, smouldering myeloma and established MM (GSE299207; 10x Xenium 5K panel, 19 captures) ^26^. Despite incomplete representation of the vTME gene sets in the Xenium panel (650 vTME genes detected after thresholding out of 5K), UCell scoring identified associations with disease stage for inflammatory/NF-κB (ρ = 0.56, P = 0.019), endothelial-activation (ρ = 0.55, P = 0.022) and acute-activation programmes (ρ = 0.61, P = 0.009). The mast-associated programme showed a non-significant trend across disease stages (ρ = 0.13, P = 0.632), although only 19 of its 50 genes were represented in the spatial data, limiting interpretation (**Fig. 3f**; **Fig. S4d-g**).

Although selected programmes showed concordant disease-associated trends in primary marrow, incomplete gene representation, tumour-burden-associated variation in transcript detection and reduced programme dynamic range limited direct comparison with the chimeroid-derived states (**Fig. S4**). These findings highlight the technical challenges of independently validating niche remodelling in targeted spatial transcriptomic datasets, despite evidence of shared disease-associated transcriptional features.

Together, these analyses establish the vTME as a biologically interpretable transcriptional reference for disease-associated niche remodelling. By integrating canonical niche functions with data-driven programmes, the framework captures molecular and compartment-specific differences across malignancies, with selected signatures supported by independent spatial measurements. Having established an experimentally measured reference of disease-associated niche states, we next addressed a central limitation of patient transcriptomic studies: whether the transcriptional information retained in haematopoietic cells could be used to infer microenvironmental programmes in compartments that were never directly sampled.

Having established the vTME as a transcriptional reference for disease-associated niche remodelling, we next asked whether these experimentally measured states could be inferred from haematopoietic transcription alone. Routine marrow aspirates and peripheral blood sampling provide extensive information on haematopoietic populations, but incompletely capture the stromal, vascular and other niche compartments that contribute to malignant behaviour ^47–49^. Patient-engrafted chimeroids provide paired measurements of donor-derived haematopoietic cells and the organoid-derived niche within the same experimental system, allowing their transcriptional relationships to be learned ^32,50^.

We developed OLiMPUS (Organoid-Learned iMPUtation of niche States), a partial least-squares (PLS) regression framework that learns the covariance between haematopoietic transcription and experimentally measured vTME programmes (Detail in Supplementary Methods, **Fig. 4a**). Once trained, OLiMPUS estimates niche programme activity in independent patient datasets using haematopoietic transcription alone, without requiring direct measurements of the surrounding microenvironment.

**Figure 4.**
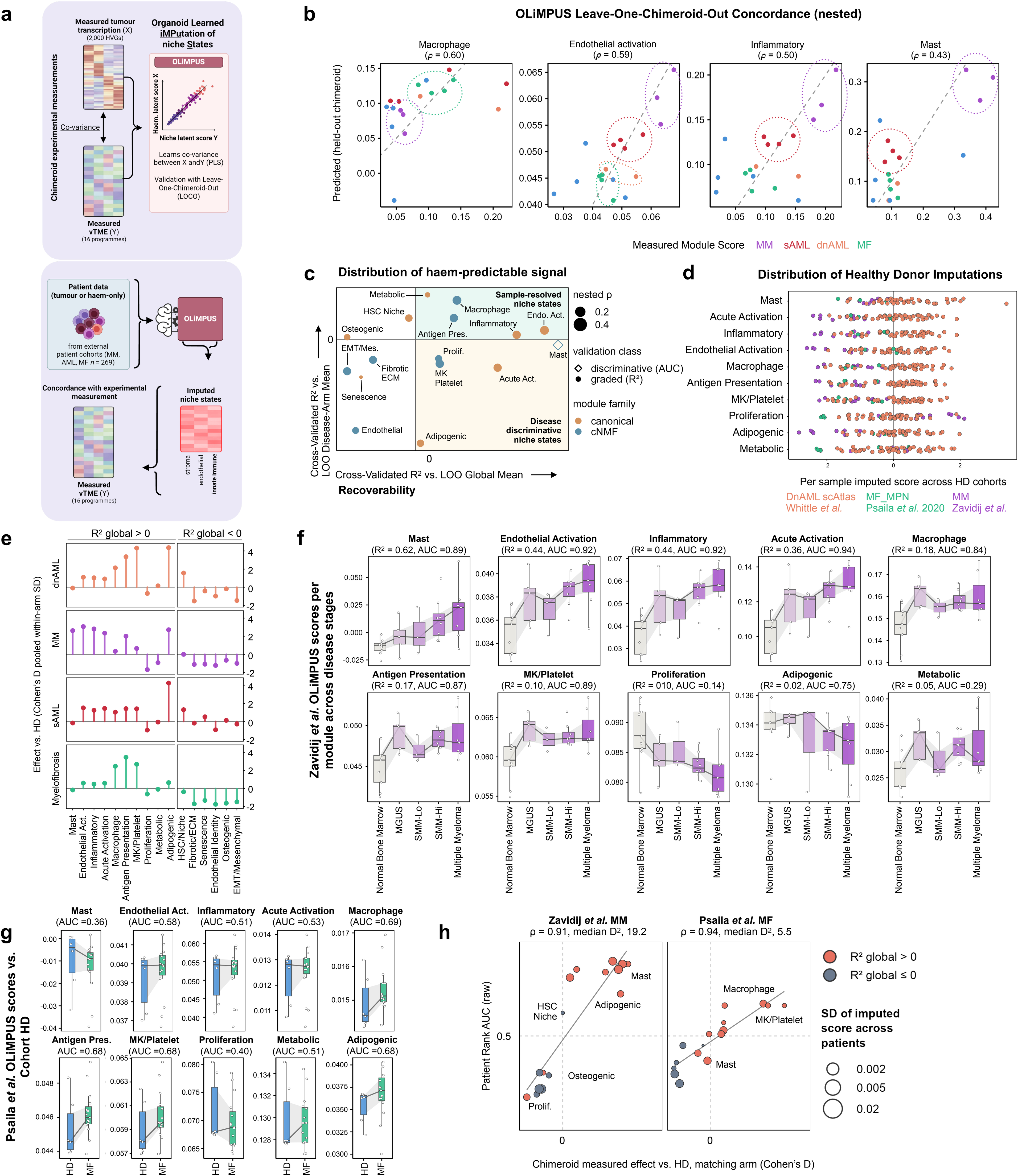
| OLiMPUS learns haematopoietic–niche relationships in patient chimeroids to infer disease-associated microenvironmental states. **(a)** Schematic of the OLiMPUS (Organoid-Learned iMPUtation of niche States) framework. Donor-derived haematopoietic transcription (X) and independently measured iPSC-derived niche programme activity (Y) are paired within patient-engrafted chimeroids to train a partial least-squares (PLS) regression model. The trained model is subsequently applied to independent patient haematopoietic transcriptomes to infer the 16-module virtual tumour microenvironment (vTME). Multiple myeloma (MM), acute myeloid leukaemia (AML), mylofibrosis (MF). **(b)** Nested leave-one-chimeroid-out cross-validation of OLiMPUS predictions against experimentally measured niche states. Representative measured versus predicted module scores are shown for macrophage (Spearman ρ = 0.60), endothelial activation (ρ = 0.59), inflammatory (ρ = 0.50) and mast-associated (ρ = 0.43) programmes. Each point represents an individual chimeroid held out from preprocessing, model selection and fitting; colours denote disease arms and dashed lines indicate identity. Complete validation across all 16 programmes is shown in **Fig. S5**. Secondary acute myeloid leukaemia (sAML), *de novo* acute myeloid leukaemia (dnAML). **(c)** Distribution of haematopoietically recoverable niche information across vTME programmes. Cross-validated R² relative to the global leave-one-out (LOO) mean quantifies prediction beyondthe overall niche baseline, whereas R² relative to the disease-arm-specific LOO mean assesses additional resolution of within-disease variation. Positive R² relative to the global baseline defines haem-informative programmes for downstream patient projection (10/16 modules). Point size indicates nested cross-validation Spearman ρ; colour denotes canonical or consensus non-negative matrix factorisation (cNMF) programme origin. The two axes distinguish disease-associated discrimination from sample-resolved niche prediction. Area under the curve (AUC), extracellular matrix (ECM), megakaryocyte (MK), epithelial- mesenchymal transition (EMT), haematopoietic stem cell (HSC). **(d)** OLiMPUS projections of healthy-donor haematopoietic samples from Whittle, Psaila and Zavidij cohorts ^51,52,54^. Each point represents an individual donor. Absolute imputed scores vary between cohorts, while relative programme profiles remain broadly conserved, supporting within-cohort referencing for subsequent disease-associated comparisons. **(e)** Experimentally measured disease-associated vTME effects in MF, sAML, dnAML and MM chimeroids relative to healthy-donor (HD) controls. Effect sizes are expressed as Cohen’s d using pooled within-arm standard deviations. These measurements define the biological niche phenotypes against which patient-level inference is evaluated and are distinct from predictive recoverability. dnAML (n = 2 chimeroids) is shown descriptively. **(f)** OLiMPUS-imputed vTME programmes across the MM disease spectrum in CD45-selected, CD138-depleted marrow from Zavidij et al. (n = 32). Box plots show patient-level scores across normal bone marrow (NBM), monoclonal gammopathy of undetermined significance (MGUS), low-risk smouldering MM (SMM-Lo), high-risk smouldering MM (SMM-Hi) and established MM. Ten haem-informative modules are displayed, with AUC values indicating MM-versus-internal- healthy-donor discrimination. The mast-associated programme shows prominent disease- associated separation despite the absence of directly sampled mast-cell or stromal populations. **(g)** OLiMPUS-imputed niche programmes in CD34-enriched MF marrow from Psaila et al.^52^ (n = 21; 15 MF and 6 healthy donors). Box plots show patient-level scores, with AUC values indicating within-cohort MF-versus-HD discrimination. Macrophage, antigen-presentation and MK/platelet programmes show the strongest disease-associated separation. **(h)** Cross-system correspondence between experimentally measured chimeroid disease effects and patient-level disease discrimination. For each vTME programme, the measured chimeroid effect relative to HD (Cohen’s d) is plotted against the raw patient rank AUC in Zavidij MM and Psaila MF. Spearman correlations are shown for MM (ρ = 0.91) and MF (ρ = 0.94). Point colour indicates haem-informativeness and point size denotes the standard deviation of imputed scores across patients. Raw AUCs retain their disease direction without orientation using the chimeroid reference. Standard deviation (SD).

We selected a rank-5 PLS model following matched-complexity comparisons with unsupervised principal component regression (PCR) and random projections of equivalent dimensionality. In held-out chimeroids, PLS achieved higher concordance between predicted and measured niche programme scores than PCR across all 16 vTME programmes (median Spearman ρ = 0.498 versus 0.220), with aggregate performance exceeding the 95th percentile of the random-projection benchmark (**Fig. S5a**). We also evaluated k-nearest-neighbour (k-NN) allocation over reference chimeroids, but allocation was diffuse (mean own-disease-arm weight = 0.451), with correct highest-weighted assignment in 12 of 18 held-out samples (**Fig. S5b**). Relative to a disease-arm mean baseline, k-NN improved predictions for only 9 of 16 programmes and reduced performance for others (including the MM-associated mast programme by 23%) (**Fig. S5c**). We therefore applied the supervised PLS model directly to patient haematopoietic pseudo bulk, avoiding an intermediate allocation step that provided inconsistent predictive benefit.

We then evaluated predictive performance using nested leave-one-out (LOO) cross-validation, withholding each chimeroid from all stages of model development before predicting its experimentally measured niche programmes from haematopoietic transcription alone. Held-out predictions showed concordance with measured chimeroid data - macrophage (Spearman ρ = 0.60), endothelial-activation (ρ = 0.59), inflammatory (ρ = 0.50) and mast-associated (ρ = 0.43) programmes (**Fig. 4b**). Across all 16 modules, median concordance was ρ = 0.44 (**Fig. S6**), ranging from ρ 0.11 to 0.6, establishing that selected aspects of niche variation were recoverable from haematopoietic transcription under cross-validation. Notably, several programmes showed disease-associated clustering despite broader variation among HD controls, suggesting that the model captures coherent malignancy-associated niche responses within a heterogeneous experimental background.

To determine whether predictive performance primarily reflected differences between diseases or also captured variation between individual chimeroids within the same disease, we compared cross-validated predictions against two LOO reference models: the global mean niche state and the corresponding disease-arm mean (**Fig. 4c**). Improvement over the global mean indicates recovery of variation across the full cohort, whereas improvement over the disease-arm mean demonstrates additional predictive information beyond that captured by disease identity alone. This comparison allowed us to distinguish programmes whose predictive performance was largely attributable to disease-associated differences from those capturing additional variation between individual chimeroids within the same disease.

Ten of the 16 vTME programmes outperformed the global mean predictor under cross-validation (R²_global > 0) and were retained for downstream patient analysis (**Fig. 4c**). These were predominantly immune and activation-associated states, whereas programmes associated with stromal identity, extracellular matrix remodelling and niche-support functions were less readily predicted. Importantly, this threshold reflects predictive performance within the current experimental system, rather than whether a programme is biologically remodelled or relevant to disease.

To examine whether chimeroid-learned transcriptional relationships extended to independent patient data, we applied OLiMPUS to five cohorts comprising 269 samples (61 healthy and 208 disease-associated) and 421,153 cells across four haematological malignancies. These cohorts differed in disease context, cell-enrichment strategy and sequencing platform, providing a heterogeneous test of the model’s applicability.

For MM, Zavidij et al. profiled CD45-selected, CD138-depleted bone marrow cells (n = 32 samples; 25,548 cells), spanning healthy donors (n = 9), monoclonal gammopathy of undetermined significance (MGUS; n = 5), low-risk smouldering myeloma (n = 3), high-risk smouldering myeloma (n = 8) and newly diagnosed MM (n = 7) ^51^. This provided a disease continuum largely excluding malignant plasma cells and non-haematopoietic stroma. For MF, Psaila et al. profiled CD34-enriched marrow (n = 21; 15 MF and 6 healthy donors; 120,196 cells), preferentially capturing haematopoietic stem and progenitor populations ^52^, whereas Jung et al. (n = 19; 108,413 cells) sampled a broader haematopoietic compartment without internal healthy controls ^53^.

For *dn*AML, Whittle et al. provided a haematopoietic atlas (n = 186 analysed samples; 149,141 cells), including 46 healthy donors. However, the AML-versus-healthy comparison showed a broad, near-uniform shift across imputed vTME programmes, suggesting a potential dataset-associated effect that limited interpretation of this contrast ^54^. We therefore focused subsequent analyses on the European LeukaemiaNet (ELN) adverse-versus-favourable molecular-risk comparison. Finally, Rodriguez-Meira et al. (n = 11; 17,855 cells) profiled secondary AML-associated haematopoiesis without an internal healthy comparator ^28^. These cohorts provided a heterogeneous test of OLiMPUS across disease contexts, cell-enrichment strategies and sequencing datasets, allowing us to examine the extent to which chimeroid-learned relationships were retained in independent patient data.

### OLiMPUS recovers disease-associated niche programmes in independent single-cell RNASeq patient haematopoietic datasets

Having established that selected niche programmes could be inferred from haematopoietic transcription under cross-validation, we next asked whether these experimentally learned relationships were retained across independent patient cohorts with differing disease contexts and sampling strategies. We first assessed OLiMPUS predictions across independent HD cohorts from our external data sets. Despite substantial variation in absolute imputed scores between Whittle, Psaila, and Zavidij HD data, the relative distribution of niche programmes remained broadly conserved without consistent, module-specific shifts (**Fig. 4d**, **Fig. S6**).

These differences emphasised the importance of within-cohort healthy controls for interpreting disease-associated changes in imputed programme scores.

We then quantified the experimentally measured disease-associated vTME effects across the four chimeroid disease arms relative to HD controls (**Fig. 4e**). The clearest external recapitulation was observed in MM. Despite depletion of the malignant CD138+ plasma-cell compartment and the absence of direct stromal measurements, OLiMPUS identified coordinated changes in imputed niche programmes across the myeloma disease spectrum (**Fig. 4f**). Seven predicted niche programmes were imputed as dysregulated in primary myeloma: mast-associated, inflammatory, endothelial-activation, acute-activation, macrophage, antigen-presentation and MK/platelet states (AUC 0.84–0.94).

The mast-associated programme provided a particularly striking example. Experimentally enriched in MM chimeroids, its imputed activity in the Zavidij CD45+ dataset increased across the myeloma disease spectrum and distinguished established MM from healthy marrow with an AUC of 0.89 (**Fig. 4f**) ^51^. Thus, OLiMPUS imputed a disease-linked mast-associated niche programme from primary patient transcriptional data which did not directly measure that compartment. The Zavidij dataset was primarily composed of patient T-cells, B-cells (and progenitors), and a smaller fraction of monocytes, DCs, NK cells and HSPCs.

Finally, we tested whether the haematopoietically informative programmes defined by chimeroid cross-validation were preferentially associated with disease discrimination in patients. In Zavidij, these programmes showed stronger MM-versus-healthy separation than those failing the predictive threshold (median chimeroid-direction-adjusted AUC 0.881 versus 0.762; permutation P = 0.0476; **Fig. S6**) ^51^. Thus, predictive information established against experimental niche measurements was associated with stronger disease discrimination in independent patient data. The mast-associated programme also covaried with inflammatory, acute-activation and endothelial-activation states, consistent with a coordinated MM-associated niche phenotype rather than independent biomarkers.

Next, we examined MF in the CD34-enriched marrow dataset of Psaila et al ^52^. OLiMPUS recovered a weaker, but directionally coherent, disease-associated phenotype (**Fig. 4g**). Macrophage showed the strongest separation between MF and internal healthy donors (AUC = 0.69), followed by antigen-presentation and MK/platelet programmes (both AUC = 0.68). These findings indicate that selected niche-associated signals remain detectable within a restricted progenitor-enriched haematopoietic compartment, although their discrimination was more modest than in MM.

We further examined whether experimentally measured niche remodelling corresponded to disease-associated programme differences in independent patients. Across vTME modules, the relative ordering of chimeroid disease-associated effect sizes was strongly associated with patient rank-based AUCs in the two internally controlled cohorts (Spearman ρ = 0.91 in MM and ρ = 0.94 in MF; **Fig. 4h**), supporting concordance in programme-level disease associations across experimental and patient datasets. The limits of cross-system inference were evident in the remaining cohorts. In Whittle et al., *dn*AML, the ELN adverse-versus-favourable molecular-risk comparison did not reproduce the chimeroid-defined disease-versus-healthy programme orientation (Spearman ρ = −0.779), reflecting a biological contrast distinct from that represented in the chimeroid reference ^54^. Jung et al., MF and Rodriguez-Meira et al., sAML lacked internal healthy comparators and were therefore evaluated descriptively (**Fig. S6**) ^28,53^. These analyses highlight the importance of cellular composition and the biological contrast being examined when interpreting inferred niche states.

Together, these findings demonstrate that experimentally learned relationships between haematopoietic cells and their microenvironment can be applied to independent patient datasets to infer selected niche-associated programmes without directly sampling the corresponding niche compartments. The strongest evidence emerged in MM, where a mast-associated programme was recovered across the disease spectrum, with more modest but supportive findings in MF. By linking patient haematopoietic transcription to experimentally defined microenvironmental states, OLiMPUS provides a framework for prioritising disease-associated niche pathways for functional investigation. We next tested whether these nominated pathways represented therapeutically actionable vulnerabilities in patient-engrafted chimeroids

### Functional OLiMPUS validation: Targeting a mast-associated COX-2/prostaglandin axis in multiple myeloma

Our analyses identified a prominent mast-associated programme in the MM microenvironment, detectable in both experimentally measured chimeroids and independent patient haematopoietic datasets. Examination of this programme highlighted enrichment of prostaglandin-endoperoxide synthase 2 (PTGS2), encoding COX-2, alongside prostaglandin biosynthetic pathways associated with prostaglandin E₂ (PGE₂) and prostaglandin D₂ (PGD₂) production (**Fig. 5a**).

**Figure 5.**
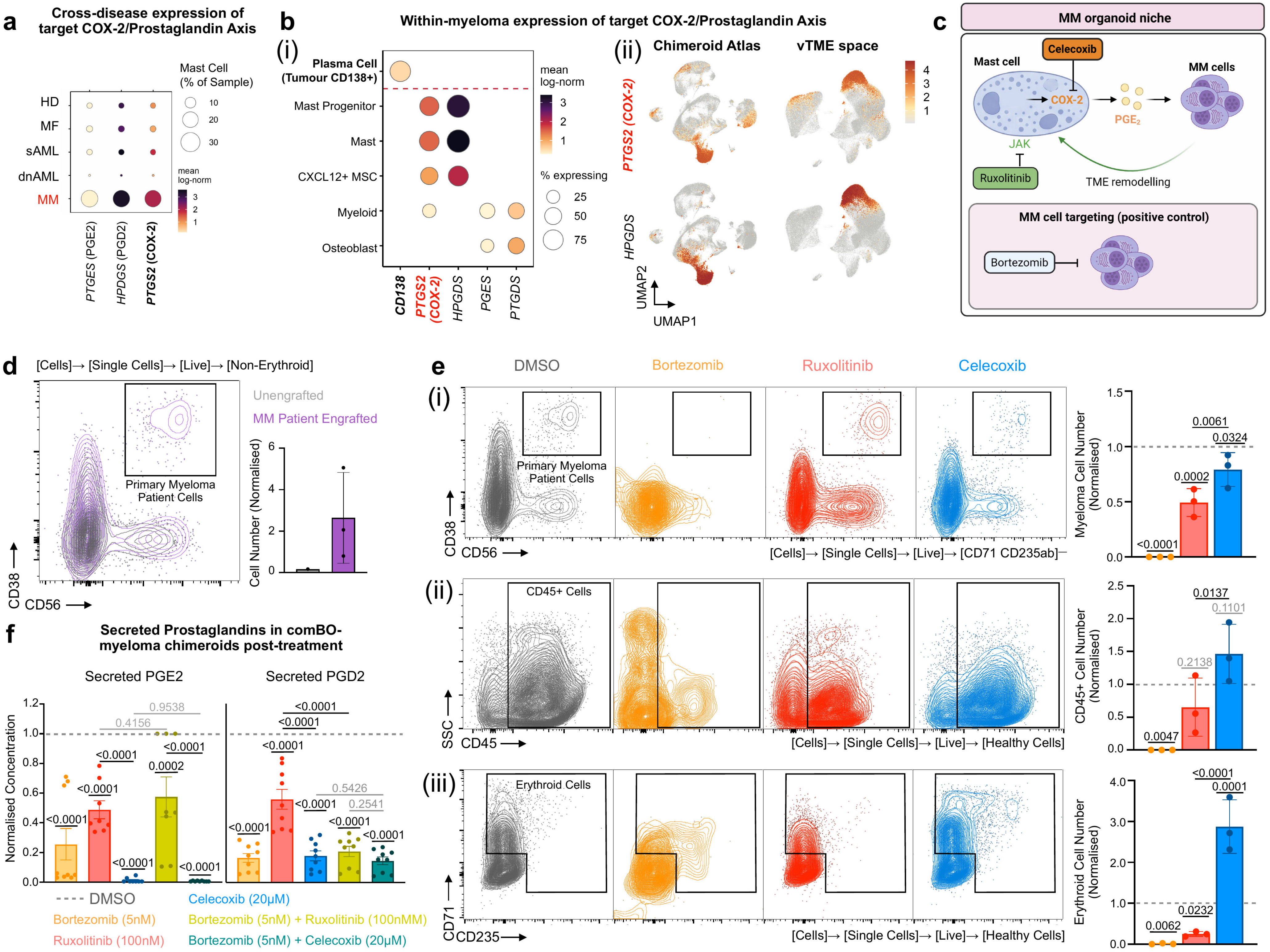
| A mast-associated COX-2/prostaglandin axis nominates a niche-directed therapeutic vulnerability in multiple myeloma. **(a)** Cross-disease expression of genes associated with COX-2/prostaglandin (PTG) biosynthesis in the organoid-derived niche. Bubble plots show *PTGS2* (COX-2), *HPGDS* (PGD₂ synthesis) and *PTGES* (PGE₂ synthesis) across healthy-donor (HD), myelofibrosis (MF), secondary acute myeloid leukaemia (sAML), *de novo* acute myeloid leukaemia (dnAML), and multiple myeloma (MM) chimeroids. Colour indicates mean log-normalised expression and point size represents mast-cell abundance as a percentage of each sample. The mast-associated programme highlights a prominent prostaglandin biosynthetic axis in MM. **(b)** Compartment-resolved expression of COX-2/prostaglandin-associated genes within MM- engrafted chimeroids. Bubble plots show expression across malignant CD138+ plasma cells, mast progenitors, mature mast cells, CXCL12+ mesenchymal stromal cells, myeloid cells and osteoblasts. (**i**) Colour indicates mean log-normalised expression and point size denotes the proportion of cells expressing each gene. Prostaglandin biosynthetic machinery is associated with non-malignant niche populations, including mast-associated PGD₂ and stromal-associated PGE₂ pathways. (**ii**) Feature plots of both measured chimeroid atlas and projected virtual tumour microenvironment (vTME) expression of PTGS2 and HPGDS confirming elevated expression and mast cell specificity. Mesenchymal stromal cell (MSC). **(c)** Schematic of the proposed MM niche-associated COX-2/prostaglandin axis and experimental treatment strategy. Primary MM cells from three independent patients with 1q- associated disease were engrafted into combined bone and bone marrow organoids (comBOs). Following five days of engraftment, chimeroids received three treatment administrations at 72- hour intervals with DMSO, bortezomib (5 nM), ruxolitinib (100 nM) or celecoxib (20 µM), alongside bortezomib–ruxolitinib and bortezomib–celecoxib combination arms. Bortezomib served as a standard-of-care antimyeloma comparator, while ruxolitinib and celecoxib targeted JAK and COX-2 signalling, respectively. Created using Biorender.com. **(d)** Representative flow cytometry demonstrating identification of engrafted primary MM cells within the live, non-erythroid population using CD38 bright and CD56 expression, full gating strategy shown in **Fig. S7a**. Quantification shows MM cell recovery in unengrafted (n = 1) and MM-engrafted organoids (n = 3). Normalised MM cell counts (y-axis of the bar plot) were calculated according to the methods section. Engrafted organoids show an average normalised MM cell number 3 ± 2, while the unengrafted organoid has a normalised MM cell number of 0.1748. Error bars and ranges indicate standard deviation. Graphs were generated using FlowJo v10.10.0 and Prism v11.1.0. **(e)** Compartment-resolved treatment responses in MM-engrafted chimeroids. Representative flow cytometry plots and quantification of absolute normalised cell numbers for (**i**) MM, (**ii**) non- malignant CD45+, and (**iii**) erythroid populations following bortezomib, ruxolitinib or celecoxib treatment. Absolute cell numbers were normalised to matched patient DMSO controls (Methods); gating strategies are shown in **Fig. S7a**. All treatments significantly reduced MM cell recovery (bortezomib: 0.0004 ± 0.0006, P < 0.0001; ruxolitinib: 0.5 ± 0.1, P = 0.0002; celecoxib: 0.8 ± 0.2, P = 0.0324). Bortezomib also significantly reduced non-malignant CD45+ (0.0010 ± 0.0007, P = 0.0047) and erythroid (0.01 ± 0.01, P = 0.0062) cell recovery, while ruxolitinib reduced erythroid recovery (0.25 ± 0.06, P = 0.0232). In contrast, celecoxib increased erythroid recovery (2.9 ± 0.7, P = 0.0001), with a non-significant increase in non-malignant CD45+ cells (1.5 ± 0.5, P = 0.1101). Although ruxolitinib reduced MM cell recovery more strongly than celecoxib (P = 0.0061), celecoxib preserved significantly greater non-malignant CD45+ (P = 0.0137) and erythroid (P < 0.0001) cell recovery. Data represent mean ± SD (n = 3 biological replicates). Statistical analysis was performed using one-way ANOVA with uncorrected Fisher’s LSD comparisons (Prism v11.1.0). Significant P values are shown in black and non-significant values in grey; P values above individual bars indicate comparisons with DMSO. Plots were generated using FlowJo v10.10.0 and Prism v11.1.0. Side scatter (SSC). **(f)** Quantification of secreted PGE₂ and PGD₂. Prostaglandin concentrations are normalised to DMSO controls (shown by the dashed grey line). When compared to DMSO, celecoxib significantly reduced the expression of both PGE_2_ and PGD_2_ to 0.01 ± 0.02 and 0.2 ± 0.1, respectively (P < 0.0001; P < 0.0001). In its combination therapy with bortezomib, celecoxib significantly reduces both the PGE_2_ and PGD_2_ fractions to 0.007 ± 0.003 and 0.15 ± 0.08, respectively (P < 0.0001; P < 0.0001). Celecoxib also significantly reduced both the PGE_2_ and PGD_2_ fractions when compared to ruxolitinib (P < 0.0001; P < 0.0001) which only brought the fractions to 0.5 ± 0.2 and 0.5 ± 0.2, respectively. Statistical analysis by one-way ANOVA with uncorrected Fisher’s LSD comparisons. Error bars and ranges indicate standard deviation. Significant P values shown in black, insignificant in grey. P values centred on a single bar plot show that bar’s comparison to DMSO.

Compartment-resolved expression localised prostaglandin biosynthetic machinery predominantly to non-malignant niche populations rather than CD138+ plasma cells (**Fig. 5b**), implicating a tumour-extrinsic source of prostaglandin production. We therefore hypothesised that pharmacological COX-2 inhibition would disrupt this niche-associated pathway and reduce myeloma growth.

We generated MM-engrafted chimeroids from three independent patients with gain(1q) (Table S1) and treated them with bortezomib (5 nM; standard myeloma therapy), ruxolitinib (100 nM; JAK1/2 inhibitor) or celecoxib (20 µM; selective COX-2 inhibitor), alone or in combination (**Fig. 5c**). Following treatment, we quantified MM cell recovery alongside changes in the non-malignant haematopoietic compartments. Flow cytometry distinguished engrafted MM cells from surrounding organoid-derived populations (**Fig. 5d**), enabling compartment-resolved assessment of treatment response.

As expected, bortezomib significantly reduced MM cell numbers by 2,715-fold relative to MM-engrafted DMSO controls (n = 3, P < 0.0001; **Fig. 5e(i)**). Both ruxolitinib and celecoxib also reduced MM cell recovery, by 2.028-fold and 1.264-fold, respectively (ruxolitinib: n = 3, P = 0.0002; celecoxib: n = 3, P = 0.0324; **Fig. 5e(i)**). These findings indicate that pharmacological inhibition of JAK signalling or COX-2 can reduce MM cell accumulation in the chimeroid system.

We next assessed whether these antimyeloma effects were accompanied by changes in non-malignant haematopoietic recovery. Relative to MM-engrafted DMSO controls, bortezomib markedly depleted both erythroid (CD71+CD235+) and CD45+ populations, by 106.3-fold and 985.2-fold, respectively (erythroid: n = 3, P = 0.0062; CD45+: n = 3, P = 0.0047; **Fig. 5e(ii,iii)**). Ruxolitinib also reduced erythroid recovery by 4.047-fold (n = 3, P = 0.0232), with reduced recovery of both erythroid and CD45+ populations relative to MM-engrafted DMSO controls (erythroid: P = 0.0139; CD45+: P = 0.0263).

In contrast, celecoxib reduced MM cell recovery while preserving or increasing non-malignant haematopoietic populations. Relative to MM-engrafted DMSO controls, erythroid recovery increased 2.9-fold (n = 3, P < 0.0001), with no significant change in CD45+ population (P = 0.1101). We further compared these populations with unengrafted organoids to assess recovery relative to the non-malignant baseline. Following celecoxib treatment, erythroid and CD45+ populations exceeded unengrafted controls by 7 ± 2-fold and 130 ± 20-fold, respectively (both n = 3, P < 0.0001; **Fig. S7b**). Although ruxolitinib also increased CD45+ recovery relative to unengrafted controls (60 ± 30-fold, n = 3, P = 0.0030), both erythroid and CD45+ recovery remained lower than in MM-engrafted DMSO controls. Thus, celecoxib reduced MM cell accumulation while supporting greater non-malignant haematopoietic recovery than the comparator treatments.

To determine whether these responses were accompanied by inhibition of the nominated prostaglandin pathway, we quantified secreted PGE₂ and PGD₂ in treated chimeroid supernatants (**Fig. 5f**). Celecoxib markedly reduced PGE₂ secretion, both as monotherapy (0.013 ± 0.016, n = 8, P < 0.0001) and in combination with bortezomib (0.007 ± 0.003, n = 9, P < 0.0001), relative to DMSO-normalised controls. PGD₂ secretion was similarly reduced following celecoxib monotherapy (0.178 ± 0.098, n = 9, P < 0.0001) and combined celecoxib/bortezomib treatment (0.145 ± 0.076, n = 9, P < 0.0001). Ruxolitinib produced smaller reductions in PGE₂ (monotherapy: 0.488 ± 0.170, n = 8, P < 0.0001; combination with bortezomib: 0.575 ± 0.381, n = 8, P = 0.0002) and PGD₂ (monotherapy: 0.557 ± 0.201, n = 9, P < 0.0001; combination: 0.207 ± 0.105, n = 9, P < 0.0001), relative to DMSO-normalised controls.

Together, these findings demonstrate that COX-2 inhibition reduces prostaglandin secretion and MM cell accumulation while supporting non-malignant haematopoietic recovery in patient-engrafted chimeroids. This provides functional evidence supporting the mast-associated prostaglandin pathway nominated through OLiMPUS as a candidate niche-associated therapeutic vulnerability.

### Functional OLiMPUS validation: Targeting activin/TGF-β receptor signalling in secondary AML

We next asked whether the disease-dependent niche remodelling observed in post-MPN sAML could reveal a therapeutic vulnerability. Our compartment-resolved analyses identified differences in fibro-inflammatory transcription and predicted intercellular communication between MF and sAML, despite their related disease origins and shared fibrotic phenotype (**Figs. 2, 3**). In the absence of an external sAML dataset with an appropriate internal healthy donor (HD) comparator, we examined the experimentally measured vTME programme differences across MF and sAML. Relative to both HD and MF, sAML showed enrichment of adipogenic (d = +4.23 vs HD, +1.93 vs MF), HSC-niche (+1.29, +3.21) and endothelial-activation programmes (+1.49, +2.15; **Fig. 6a**).

**Figure 6.**
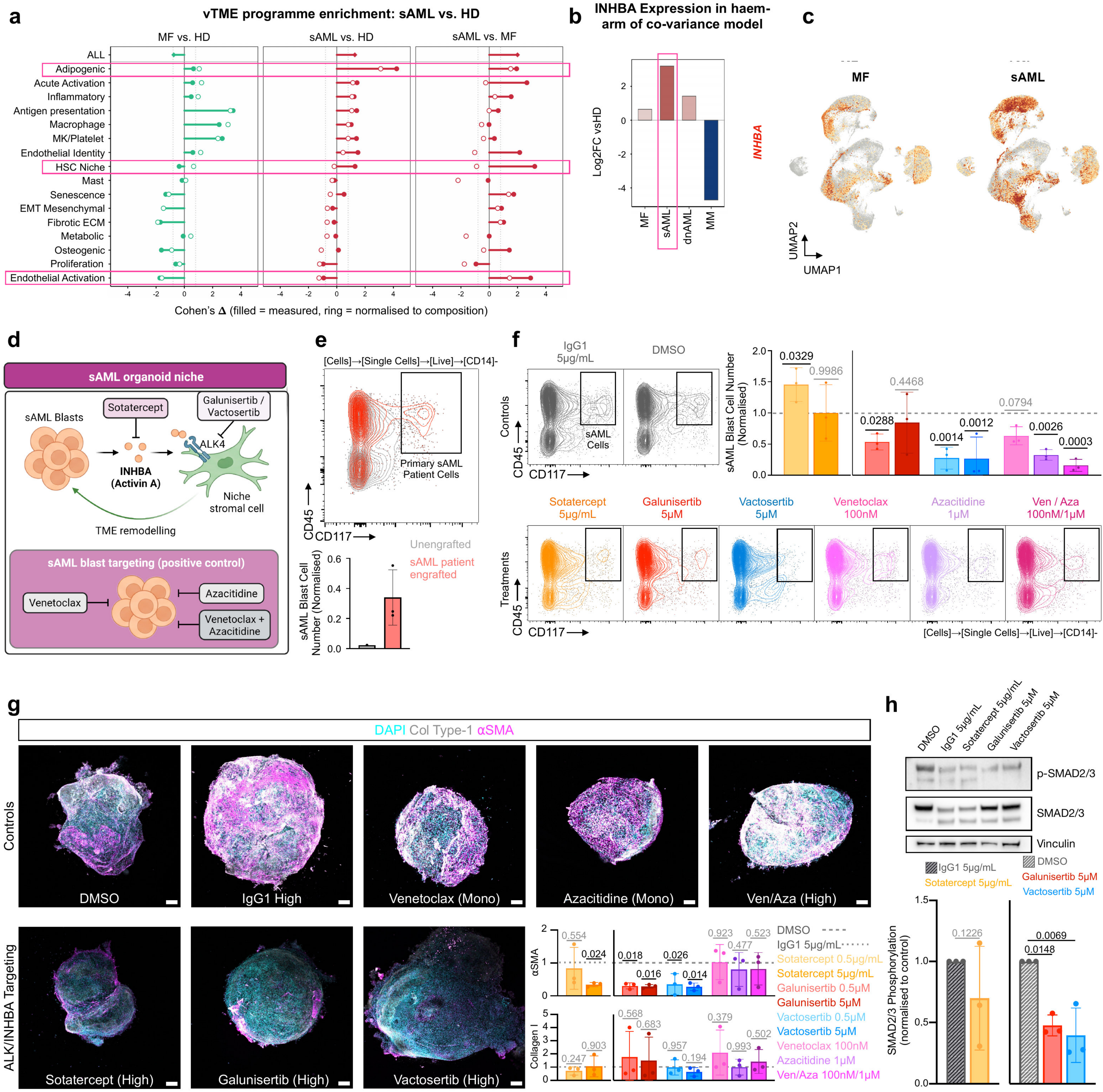
| Activin/TGF-β receptor signalling nominates a niche-directed therapeutic vulnerability in secondary AML. **(a)** Differential virtual tumour microenvironment (vTME) programme activity between myelofibrosis (MF) and post-myeloproliferative neoplasm (MPN) secondary acute myeloid leukaemia (sAML). Points show differences in experimentally measured disease-associated effect sizes relative to healthy-donor chimeroids, expressed as Cohen’s Δacross all 16 vTME modules. Positive and negative values indicate relative enrichment in MF and sAML, respectively. Megakaryocyte (MK), haematopoietic stem cell (HSC), epithelial-mesenchymal transition (EMT), extracellular matrix (ECM), healthy donor (HD). **(b)** Donor-derived *INHBA* expression across MF, sAML, *de novo* AML (dnAML) and MM chimeroids, shown as log₂ fold change relative to HD controls. Increased *INHBA* expression in sAML nominates activin A-associated signalling as a candidate mediator of haematopoietic– niche interactions. **(c)** Feature plots highlighting measured differences in *INHBA* expression in the donor- compartment of sAML and MF engrafted chimeroids. **(d)** Schematic of the proposed sAML activin/TGF-β signalling axis and experimental treatment strategy. Primary cells from three independent sAML patients were engrafted into comBOs and allowed to establish for five days before three treatment administrations at 72-hour intervals. Treatment arms comprised DMSO and matched IgG controls, sotatercept (activin receptor ligand trap), galunisertib and vactosertib (TGF-β receptor kinase inhibitors). Venetoclax and azacitidine, alone and in combination, served as clinically relevant anti-leukaemic comparators. Created using Biorender.com. **(e)** Representative flow cytometry plots demonstrating identification of donor-engrafted sAML blasts with CD117+, CD45+ and CD14- expression profiles, full gating strategy in **Fig. S7a**. Quantification shows sAML recovery in unengrafted (n = 1 biological replicates) and sAML- engrafted organoids (n = 3 biological replicates). Normalised sAML cell numbers (y-axis of bar plot) were calculated according to the methods section. Engrafted organoids show an average normalised sAML cell number of 3000 ± 2000, while the unengrafted organoid has a normalised sAML cell number of 230. Error bars and ranges indicate standard deviation. Graphs were generated using FlowJo v10.10.0 and Prism v11.1.0. **(f)** Quantification of sAML blast recovery following treatment with sotatercept (low: 0.5 µg/mL and high: 5 µg/mL), galunisertib (low: 0.5 µM and high: 5 µM), vactosertib (low: 0.5 µM and high: 5 µM), venetoclax (100 nM), azacitidine (1 µM) and venetoclax–azacitidine combination therapy (100 nM/1 µM). Full gating strategy is depicted in **Fig. S7a.** Absolute cell counts are calculated according to the methods section, subsequently normalised to match DMSO or IgG (5 µg/mL) controls and plotted on the y-axis of the bar plot. All conditions have n = 3 biological replicates. The treatments that show a significant decrease in sAML blasts are galunisertib low (0.5 ± 0.1 normalised sAML cell number, -1.875-fold, P = 0.0288), vactosertib low (0.3 ± 0.2 normalised sAML cell number, -3.643-fold, P = 0.0014) and high (0.3 ± 0.3 normalised sAML cell number, -3.765-fold, P = 0.0012), azacitidine (0.32 ± 0.08 normalised sAML cell number, - 3.079-fold, P = 0.0026), and venetoclax-azacitidine (0.16 ± 0.08 normalised sAML cell number, - 6.361-fold, P = 0.0003). Sotatercept low shows a significant increase in the sAML blasts (+1.6 ± 0.3-fold, P = 0.0329). Sotatercept high (1.0 ± 0.5-fold, P = 0.9986), galunisertib high (0.8 ± 0.5 normalised sAML cell number, -1.183-fold, P = 0.4468), and venetoclax (0.6 ± 0.1 normalised sAML cell number, -1.581-fold, P = 0.0794) did not show a significant change from DMSO. Statistical analysis by one-way ANOVA with uncorrected Fisher’s LSD comparisons. Error bars and ranges indicate standard deviation. Significant P values shown in black, unsignificant in grey. P values centred on a single bar plot show that bar’s comparison to DMSO. Graphs were generated using FlowJo v10.10.0 and Prism v11.1.0. Non-malignant haematopoietic-cell recovery are included in **Fig. S6d**. Assessment of stromal fibrosis-associated responses following pharmacological intervention. Representative confocal immunofluorescence images show DAPI (nuclei), α- smooth muscle actin (αSMA) and type I collagen in control and treated sAML-engrafted chimeroids. Dashed lines show relevant DMSO and IgG1 controls. Both doses of galunisertib (0.5 µM: 0.31 ± 0.09 normalised intensity, -3.261-fold, P = 0.0177; 5µM: 0.29 ± 0.06 normalised intensity, -3.448-fold, P = 0.0155) and vactosertib (0.5 µM: 0.4 ± 0.3 normalised intensity, - 2.830-fold, P = 0.0259; 5 µM: 0.3 ± 0.1 normalised intensity, -3.614-fold, P = 0.0138) are associated with significantly reduced αSMA staining compared with matched controls. Sotatercept 5 µg/mL also shows a significant reduction in αSMA (0.34 ± 0.06 normalised intensity, -2.913-fold, P = 0.0239). The remaining conditions have no significant effect on αSMA or collagen I levels. The remaining normalised intensities for αSMA are: sotatercept 0.5 µg/mL = 0.8 ± 0.6, venetoclax = 1.0 ± 0.5, azacitidine = 0.8 ± 0.5, and venetoclax-azacitidine = 0.8 ± 0.5. For collagen I, the normalised intensities are: sotatercept 0.5 µg/mL = 0.7 ± 0.3, sotatercept 5 µg/mL = 1.1 ± 0.8, galunisertib 0.5 µg/mL = 2 ± 2, galunisertib 5 µg/mL = 1 ± 2, vactosertib 0.5 µg/mL = 1.0 ± 0.6, vactosertib 5 µg/mL = 0.6 ± 0.3, venetoclax = 2 ± 2, azacitidine = 1.0 ± 0.6, and venetoclax-azacitidine = 1.4 ± 0.9. Statistical analysis by one-way ANOVA with uncorrected Fisher’s LSD comparisons. Error bars and ranges indicate standard deviation. Significant P values shown in black, unsignificant in grey. P values centred on a single bar plot show that bar’s comparison to DMSO. Graphs were generated using FlowJo v10.10.0 and Prism v11.1.0. Assessment of downstream TGF-β/activin receptor signalling by immunoblotting for phosphorylated SMAD2/3 at Ser465/467 following treatment with DMSO, IgG1, sotatercept, galunisertib and vactosertib (n=3). Representative immunoblots and densitometric quantification show pathway responses to ligand trapping and receptor kinase inhibition. Graph shows ratio of lower-band phosphorylated SMAD2/3 to lower-band total SMAD2/3 levels, both initially normalized to Ponceau S total protein staining. Resulting ratios were subsequenly normalized to IgG1 control for sotatercept (0.70 of control, -1.43-fold, P = 0.1226) and DMSO control for galunisertib (0.48 of control, -2.10-fold, P = 0.0374) and vactosertib (0.40 of control, -2.52-fold, P = 0.0377). (Additional detail and unedited blots can be found in **Fig. S7**).

Within the OLiMPUS feature space, *INHBA*, encoding the βA subunit of activin A, emerged as a candidate donor-derived signal associated with these sAML-enriched niche programmes.

Among the 2,000 variable haematopoietic genes used by OLiMPUS, *INHBA* carried positive PLS coefficients for the adipogenic and HSC-niche programmes (**Fig. 6b**). Consistent with this association, donor-derived *INHBA* was more strongly upregulated in sAML than in the other malignancies (+3.20 log₂FC vs HD, compared with +0.65 in MF, +1.42 in *dn*AML and −4.72 in MM; **Fig. 6c**). Resolved to individual cell types, no other cluster in either compartment carried a complete receptor set, and in the hiPSC-derived niche only the ligand changed — implicating an activin/TGF-β axis amplified within the malignant compartment and acting on a constitutively receptive niche. Further examination dissected the ligand/receptor distribution: the receptor complement rose specifically in malignant myeloblasts: sAML GMP/myeloblasts increased *TGFBR2* (+1.33 log₂FC), *TGFBR1*/*ALK5* (+0.67), *ACVR1B*/*ALK4* (+0.76) and *ACVR2A* (+1.20) relative to healthy donors (all adjusted P < 10⁻⁴), together with the ligand *INHBA* (+2.42) **(Fig. S8**). Together this data supports a different receptor-ligand architecture in secondary AML vs. Myelofibrosis as previously discussed (**Fig. S8**). Notably, *INHBA* ranked 132nd by effect size among 2,045 upregulated genes in conventional sAML-versus-HD donor differential expression (**Fig. S6**). Thus, the niche-informed OLiMPUS representation prioritised a candidate signalling axis that was not among the most prominent conventional differential-expression hits.

To investigate whether this nominated pathway represented a potential therapeutic vulnerability, we treated sAML-engrafted chimeroids with the activin receptor type-II ligand trap sotatercept and two receptor kinase inhibitors, galunisertib and vactosertib (**Fig. 6d**). Venetoclax and azacitidine, administered individually and in combination, served as clinically relevant treatment comparators ^55–57^. We assessed treatment effects on leukaemic blast recovery, non-malignant haematopoietic populations, stromal activation and downstream SMAD signalling.

Spectral flow cytometry distinguished engrafted leukaemic blasts from organoid-derived cells and confirmed engraftment across three independent sAML patient samples (**Fig. 6e**; engrafted: 3,000 ± 2,000 blasts/µL, n = 3; unengrafted: 230 blasts/µL, n = 1). Azacitidine and combined venetoclax/azacitidine treatment reduced leukaemic blast recovery by 3.079-fold and 6.361-fold, respectively, relative to matched controls (azacitidine: n = 3, P = 0.0026; venetoclax/azacitidine: n = 3, P = 0.0003; **Fig. 6f**). Venetoclax monotherapy produced a smaller, non-significant 1.581-fold reduction (n = 3, P = 0.0794).

Among the pathway-directed interventions, vactosertib and galunisertib reduced blast recovery by 3.765-fold and 1.875-fold, respectively, relative to matched controls (vactosertib high: n = 3, P = 0.0012; galunisertib low: n = 3, P = 0.0288; **Fig. 6f**). Assessment of non-malignant haematopoietic populations detected no significant reductions in erythroid, myeloid or haematopoietic stem and progenitor cell (HSPC) compartments following sotatercept, galunisertib or vactosertib treatment (**Fig. S7d**). These findings indicate that receptor kinase inhibition can reduce leukaemic blast accumulation without detectable depletion of the assessed non-malignant haematopoietic populations under the tested conditions.

We next examined whether pathway inhibition also altered the stromal activation associated with sAML-induced fibrotic remodelling. Confocal immunofluorescence for αSMA and type I collagen demonstrated reduced αSMA-associated stromal activation relative to DMSO following galunisertib (low: 3.261-fold reduction, n = 3, P = 0.018; high: 3.448-fold reduction, n = 3, P = 0.016) and vactosertib treatment (low: 2.830-fold reduction, n = 3, P = 0.026; high: 3.614-fold reduction, n = 3, P = 0.014; **Fig. 6g**). In contrast, venetoclax and azacitidine, alone or in combination, did not produce comparable reductions in αSMA staining, with increases observed under selected conditions. None of the treatment arms significantly altered type I collagen intensity. Thus, receptor kinase inhibition attenuated αSMA-associated stromal activation without detectable changes in collagen I, distinguishing this response from the effects of conventional anti-leukaemic treatment.

Finally, we assessed biochemical pathway engagement by measuring SMAD phosphorylation following treatment. Immunoblot analysis demonstrated 2.1-fold and 2.5-fold reductions in SMAD2/3 phosphorylation relative to DMSO following galunisertib (n = 3, P = 0.0374) and vactosertib treatment (n = 3, P = 0.0377), respectively (**Fig. 6h**). In contrast, sotatercept did not produce a statistically significant reduction relative to its IgG1 control (n = 3, P = 0.1226). These results provide biochemical evidence of receptor pathway inhibition accompanying the observed reductions in blast recovery and stromal activation.

These findings identify activin/TGF-β receptor-associated signalling as a candidate therapeutic vulnerability in sAML. Receptor kinase inhibition reduced leukaemic blast accumulation and αSMA-associated stromal activation, alongside suppression of downstream SMAD phosphorylation, supporting the functional relevance of the signalling axis nominated through the niche-informed analysis. Together, the COX-2/prostaglandin findings in MM and activin/TGF-β receptor inhibition in sAML demonstrate that experimentally defined niche programmes can nominate functionally actionable, disease-associated signalling pathways. By linking compartment-resolved niche remodelling to haematopoietic transcriptional inference and pharmacological perturbation, the chimeroid framework provides a route from microenvironmental characterisation to the identification and experimental evaluation of candidate therapeutic vulnerabilities.

## Discussion

The tumour microenvironment is an active determinant of cancer progression, therapeutic response and relapse ^58^. Yet, the stromal, vascular and innate immune compartments that shape these processes remain incompletely represented in routine patient sampling, limiting the identification of disease-associated microenvironmental mechanisms and therapeutic vulnerabilities.

Here, we establish an experimental and computational framework that addresses this limitation by combining patient-engrafted, multi-compartment human bone marrow organoids (comBOs) with the imputation of niche states from haematopoietic transcription ^30^. Across four haematological malignancies, this approach resolves the disease-dependent remodelling of a shared experimental niche, identifies programmes that leave recoverable signatures in haematopoietic cells, and nominates signalling pathways for functional interrogation in the same patient-engrafted system.

A central advantage of this approach is the ability to resolve the respective contributions of disease-associated haematopoietic cells and the niche they remodel. This is particularly relevant to MF and its transformation to sAML, where inflammation, fibrosis and clonal evolution are closely linked, but their cellular and temporal relationships remain difficult to disentangle ^40^. The importance of inflammation in MF is well established, with mutant haematopoietic populations driving inflammatory and profibrotic signalling through sustained interactions with the surrounding niche ^59^. Indeed, MPN driver mutations can arise *in utero*, decades before clinical presentation ^60,61^, highlighting the prolonged and poorly understood interval over which clonal evolution and microenvironmental remodelling develop. More recently, chronic inflammation has been shown to promote the selective expansion of TP53-mutant clones during transformation to sAML^28^. Against this background, our chimeroid data reveals a striking distinction. Both diseases engage inflammatory and profibrotic programmes, but their relative compartmental organisation differs, with prominent donor-derived haematopoietic responses in MF and a distinct stromal-remodelling response in sAML.

Our findings suggest that related disease states engage the haematopoietic–stromal interface differently when examined against an identical experimental background. Whether these differences reflect the acquisition of new signalling dependencies during transformation, or distinct responses to an evolving inflammatory environment, remains unresolved. Importantly, these findings do not challenge the established contribution of stromal inflammation to MF. The relatively limited stromal transcriptional response to MF engraftment, despite the structural and protein-level fibrosis observed in this and other models, may reflect differences between the acute responses captured in chimeroids and the prolonged inflammatory remodelling characteristic of established MF.

By exposing a shared, initially unperturbed niche to different patient haematopoietic populations, chimeroids resolve disease-associated remodelling independently of much of the pre-existing stromal history present in clinical specimens. The distinct fibrotic-inflammatory response observed in sAML highlights disease-specific patterns of niche remodelling despite a shared fibrotic phenotype, directing attention towards distinct therapeutic vulnerabilities.

Across the four malignancies, these responses were organised within a shared, continuous phenotypic landscape. Disease-associated niche states were not defined primarily by the emergence of entirely new cell populations, but by differences in the representation and activity of common transcriptional programmes. By integrating literature-curated niche functions with data-driven programmes, the virtual tumour microenvironment (vTME) captures established biological processes while retaining the capacity to identify transcriptional features not adequately represented by predefined annotations. The mast-associated programme in MM provides a particularly informative example: emerging from the data-driven component of the vTME alongside inflammatory and endothelial programmes, it illustrates how complex niche responses can be resolved without presupposing which pathways or cellular populations will be most informative. More broadly, the vTME provides a common language for comparing how distinct malignancies remodel the same underlying tissue ecosystem.

One of the most consequential extensions of this framework is the ability to learn relationships between experimentally measured niche states and the haematopoietic cells that accompany them. OLiMPUS uses paired chimeroid measurements to infer selected vTME programmes from haematopoietic transcription alone, rather than attempting to reconstruct the complete cellular composition of an unsampled microenvironment. Ten of the sixteen programmes contained predictive information beyond a global mean reference, but recoverability varied substantially between programmes and at different biological resolutions. Some predictions predominantly captured disease-associated differences, whereas others retained information about variation across individual chimeroids within a disease. Moreover, the magnitude of experimentally measured niche remodelling was not synonymous with its predictability from haematopoietic transcription. Strong biological effects could remain poorly recoverable, while more modest changes could leave informative haematopoietic signatures. OLiMPUS therefore distinguishes two questions that are often conflated: which components of the niche are altered by disease, and which of those alterations can be inferred from the cells routinely sampled in patients.

The external patient analyses establish both the potential and the boundaries of this inference. Across five independent cohorts comprising 269 samples and 421,153 cells, selected chimeroid-defined niche programmes retained disease-associated information despite substantial differences in cellular composition, enrichment strategy and sequencing modality. The clearest evidence arose in MM, where mast-associated, inflammatory and activation programmes distinguished established disease from healthy marrow even in CD138-depleted haematopoietic samples.

Notably, the mast-associated programme was recovered without direct niche measurements, demonstrating that patient haematopoietic profiles retain information predictive of experimentally defined microenvironmental states without establishing mast-cell abundance or reconstructing the patient’s actual niche composition. The data set (Zavidij *et al.*) did not sample mast cells directly, capturing instead an immune milieu primarily composed of lymphoid cells as previously discussed.

The more restricted recovery in CD34-enriched MF samples, together with the discordant AML molecular-risk projection, illustrates the dependence of inference on the biological information retained by the sampled compartment and the clinical contrast under examination. These differences define the scope of what is observable in this data set, rather than establishing the absence of the underlying niche biology. They also highlight the importance of expanding experimental training references across diverse patient genetics and disease backgrounds to extend the predictive power of this approach. In this work, OLiMPUS recovered disease-associated variation across the experimental reference, predictive concordance within individual disease arms was more limited. These findings indicate that the current model is most informative for disease-associated niche programmes rather than precise reconstruction of individual microenvironmental states.

Recent computational frameworks have used single-cell transcriptional data to model regulatory dynamics and nominate perturbations, while sample-level approaches resolve variation obscured by conventional case–control analyses ^14,62^. OLiMPUS addresses a complementary challenge: inferring programmes of biological compartments not directly measured in patient samples. This requires experimentally defined relationships between accessible and inaccessible compartments, rather than increasingly sophisticated representations of observed cells alone.

The expanding application of machine learning to single-cell atlases and patient transcriptomic datasets is generating increasingly sophisticated representations of human disease, yet these models remain constrained by the biological compartments originally sampled. Missing stromal, vascular or immune information cannot be recovered through computational complexity alone. Experimentally reconstructed human tissues offer a complementary strategy, providing paired measurements through which relationships between accessible and inaccessible biology can be learned and independently tested.

The therapeutic implications of this approach are illustrated by the distinct niche states identified in MM and sAML. In MM, the convergence of a mast-associated transcriptional programme with COX-2/prostaglandin biosynthesis nominated a candidate niche-supporting pathway. Mast cells have long been implicated in myeloma-associated angiogenesis and microenvironment remodelling, although their relationship with patient outcome is context dependent ^63^. Previous work has also established that COX-2 activity in bone marrow stromal cells can promote myeloma proliferation, adhesion and therapeutic resistance through PGE₂- and TNF-associated signalling ^64^. Our findings extend this biology by resolving the prostaglandin axis across the cellular compartments of a patient-engrafted human niche, including mast-associated PGD₂ machinery and stromal-associated PGE₂ biosynthesis. The reduction in myeloma cell recovery following celecoxib treatment, accompanied by suppression of secreted prostaglandins, provides functional support for the involvement of this pathway in the remodelled microenvironment.

The relative preservation of non-malignant haematopoietic populations compared with conventional antimyeloma treatment further suggests that targeting niche-supporting pathways may reduce malignant-cell recovery without equivalent suppression of surrounding haematopoiesis.

We identified a distinct therapeutic vulnerability in sAML. Compartment-resolved analysis identified an activin/TGF-β-associated programme marked by INHBA, receptor-pathway engagement and downstream fibrotic remodelling. TGF-β signalling has an established role in marrow fibrosis, and ALK5 inhibition has previously attenuated fibrotic disease in preclinical MF models ^65^. Activin receptor ligand traps have also been investigated clinically for ineffective erythropoiesis, including in MF ^66^. Our findings place these established signalling mechanisms into a different disease context: the pronounced stromal response associated with post-MPN sAML. Pharmacological inhibition of TGF-β receptor signalling reduced markers of stromal activation and SMAD2 phosphorylation, with selected interventions also reducing leukaemic blast recovery. The response to receptor kinase inhibition, compared with the more limited effect observed with sotatercept, suggests that the relevant signalling dependence may extend beyond the ligands effectively sequestered by an activin receptor trap under these experimental conditions. Given that sotatercept does not directly neutralise TGF-β ligands and the kinase inhibitors target related receptors, these findings do not resolve the relative contributions of ALK4 and ALK5, which will require receptor-selective perturbation.

These findings also support the biology-driven design of combination therapies. In MM, prostaglandin inhibition reduced malignant-cell recovery while exerting distinct effects on non-malignant haematopoiesis compared with bortezomib or ruxolitinib. In sAML, TGF-β receptor inhibition altered stromal activation in ways not uniformly reproduced by venetoclax and azacitidine. These compartment-specific responses highlight the value of assessing malignant and non-malignant populations together and support combination strategies that target disease-associated microenvironmental dependencies alongside malignant-cell-intrinsic vulnerabilities.

Engineered human tissues can serve not only as disease models, but as experimental references from which otherwise inaccessible biology can be inferred. By coupling compartment-resolved measurements with computational inference and functional interrogation, our framework connects unmeasured microenvironmental states to therapeutic vulnerabilities, providing a strategy to investigate and target the tumour microenvironment beyond the limits of conventional patient sampling.

### Limitations of the study

Several limitations define the scope of these findings. First, although the chimeroid system incorporates haematopoietic, innate immune, stromal and vascular compartments, it does not fully reproduce the cellular, spatial or temporal complexity of adult human bone marrow. Its adaptive immune repertoire is incomplete, limiting the investigation of T- and B-cell-mediated interactions, immune surveillance and therapy-associated immune responses. The hiPSC-derived niche also differs from mature patient stroma in terms of prior disease exposure which likely pre-conditions that niche. The two-week engraftment period captures relatively acute remodelling and cannot fully reproduce the chronic inflammatory, fibrotic and evolutionary processes underlying established marrow malignancy. These factors may contribute to differences between chimeroid and primary-tissue responses, including the relatively limited MF stromal transcriptional response observed here. Incorporating adaptive immune populations and longitudinal sampling will be important extensions of the model.

Second, the number of independent biological samples remains modest relative to the complexity of the disease states being modelled. In particular, the *dn*AML arm comprises only two chimeroids, limiting the resolution of genetically heterogeneous disease and the interpretation of its experimentally measured niche effects. OLiMPUS was trained on 18 paired chimeroid samples, constraining the number of independent biological observations available for estimation of haematopoietic–niche relationships. We therefore selected PLS regression as a relatively parsimonious and interpretable approach. Although this limits model flexibility and it also avoids introducing unnecessary complexity into a small, paired training dataset. Larger chimeroid atlases, spanning more patients, genotypes, treatment histories and disease stages, will be essential for determining the generalisability and biological resolution of these relationships. An extension of the computational method into more sophisticated machine learning strategies and AI approaches would be enabled by larger scale data acquisition.

Third, OLiMPUS is constrained by the transcriptional information captured in both its training reference and external patient datasets. The use of a fixed highly variable gene space may exclude lower-variance features that nevertheless carry important information about particular niche programmes. Moreover, differences in cellular enrichment, transcript detection and sequencing strategy introduce substantial variation between cohorts, limiting absolute score comparability. The external datasets do not provide matched direct measurements of each patient’s niche and consequently establish disease-associated discrimination rather than patient-level reconstruction accuracy. The restricted cellular composition of some cohorts, particularly CD45-selected, CD138-depleted MM samples, also creates a substantial difference between the patient input and the chimeroid training reference. Future models could incorporate complementary gene spaces, spatially resolved interactions and additional molecular modalities, including proteomic or epigenomic measurements. These extensions may improve predictive resolution, although their benefits will need to be evaluated against increased experimental complexity and data requirements.

Finally, the pharmacological experiments nominate therapeutic vulnerabilities but do not establish complete pathway specificity or clinical efficacy. COX-2 and TGF-β receptor inhibition can influence multiple cellular compartments, and the observed changes in malignant-cell recovery cannot yet be attributed exclusively to niche-mediated effects. Similarly, the differential responses to sotatercept, galunisertib and vactosertib do not independently establish ALK4-specific signalling dependence. Cell-type-restricted genetic perturbation, pathway-rescue experiments and expanded pharmacological profiling will be required to distinguish direct malignant-cell effects from microenvironment-mediated responses and to define the precise signalling nodes responsible. Although simultaneous measurement of malignant and non-malignant populations provides an initial assessment of therapeutic selectivity, short-term cell recovery and viability cannot establish clinical safety. These studies should therefore be viewed as functional validation of nominated candidate pathways, rather than definitive preclinical evidence for a treatment strategy.

The next step is to combine larger and more diverse experimental references with matched patient molecular and spatial data, enabling inferred niche states to be evaluated against direct measurements and, ultimately, longitudinal clinical outcomes. Whether these states predict progression, therapeutic response or relapse remains to be established. It is precisely this distinction, between measuring a disease-associated state and demonstrating its prospective clinical utility, that future studies will focus on resolving.

## Materials and methods

### hiPSC lines and maintenance

Two independent hiPSC lines were used to generate organoids for this study: BU3 (deposited as BU3-10-Cre02 or BU3-10, RRID: CVCL_JW26) and Gibco hiPSC (ThermoFisher, Cat. no. A18945; RRID: CVCL_RM92). Multiple myeloma chimeroid data integrated from our previously published comBO dataset were generated on the Gibco line. Cells were maintained on Geltrex-coated plates in StemFlex medium (ThermoFisher, Cat no. A3349401) at 37°C and 5% CO₂, with routine clump passaging performed using ReLeSR (Stemcell Technologies, Cat no. 100-0483). Lines were mycoplasma tested at one-month intervals and karyotyped on import.

### comBO generation

Combined bone and bone marrow organoids (comBOs) were generated as previously described in Shen et al., with the media schedule below ^30^. On day −1, hiPSC colonies were single cell dissociated with TryPLE (Thermo Fisher, Cat no. 12604013) and seeded at a density of 4.5 x 10^5^ per well in a AggreWell 800 (Stem Cell Technologies, Cat no. 34815) as per manufacturer guidance. On day 0 of the protocol, the resulting embryoid bodies were collected by centrifugation (100 × g, 3 min, room temperature) and resuspended in STEMdiff APEL2 (Stem Cell Technologies, Cat no. 05275) supplemented with 50 ng/mL BMP4, FGF2 and VEGFA, and CHIR99021 (3 µM). Cultures were transferred to 5% O₂. On day 3, embryoid bodies were collected by gravitation and resuspended in APEL2 supplemented with 50 ng/mL VEGFA, FGF2 and VEGFC, and 25 ng/mL hSCF and FLT3L (Cytokine supplier details and catalogue numbers detailed in Olijnik et al. and Shen et al.)^30,67^.

On day 5, aggregates were embedded in a granular microgel. Per 96-well plate, a hydrogel was prepared on ice from 171 µL reduced growth factor Matrigel (Corning, Cat no. 354230), 114 µL mixed type I (Advanced Biomatrix, cat. no. 5008) and type IV collagen (Advanced Biomatrix, cat. no. 5022) (3 mg/mL and 1 mg/mL respectively), 86 µL VitroCol (Advanced Biomatrix, Cat no. 5007) (3 mg/mL type I collagen), 29 µL fibrinogen (MP Bio, Cat no. 154165) (20 mg/mL), 14 µL hydrogel diluent, 4.3 µL 1 M NaOH to neutralise to approximately pH 7.4, and 0.6 µL thrombin (Merck, Cat no. 605157) (2 U/µL), giving approximately 419 µL total gel volume. The hydrogel diluent was prepared as 69.6 mL Ham’s F12 (ThermoFisher, Cat no.11765054), 2 mL GlutaMAX (ThermoFisher, Cat no. 35050061), 3.34 mL 7.5% (w/v) sodium bicarbonate (ThermoFisher, Cat no. 25080094), 4.2 mL HEPES (ThermoFisher, Cat no.15630080) and 20.86 mL 10× PBS (Severn Biotech, Cat no. 20-7400-10), made to 100 mL. The mixture was transferred to a sealed sterile syringe, polymerised at 37°C for 90 min, then fragmented by passing through a descending needle series (18G, 21G, 23G, 25G, 27G), a minimum of three passes per gauge. Fragmented gel was diluted in 5 mL of day 5 medium per 96-well plate together with 120 iPSC aggregates and dispensed at approximately 52 µL per well into 96-well ULA plates (Corning, Cat no. 7007).

Day 5 medium was APEL2 supplemented with 10% KnockOut Serum Replacement (ThermoFisher Cat no. 10828028) (KOSR) and 5 U/mL heparin (Merk, Cat no. H3149), with 100 ng/mL VEGFA; 50 ng/mL VEGFC, FGF2, FLT3L, hSCF and BMP4; and 20 ng/mL TPO, EPO, IL3 and IL6. On day 7, a 50 µL top-up of the same medium at half these cytokine concentrations was added per well. From day 10 onwards, 50:50 partial media changes were performed, replacing half the conditioned medium with fresh medium to preserve secreted factors. Day 10 was the final APEL2 feed: APEL2 with 2% KOSR, 50 ng/mL VEGFA, VEGFC, FGF2, FLT3L and IL7, and 10 ng/mL IL3 and IL6.

From day 13, the base medium was StemPro-34 SFM (ThermoFisher, Cat no. 10639011) supplemented with 0.5% B27 (Gibco, Cat no. A1895601), 2% KOSR, L-ascorbic acid-2-phosphate (Sigma, Cat no. 49752-10G), β-glycerophosphate and calcium chloride. Feed intervals were 3-4 days (day 13, 17, 20, 24, 27, 31 and onwards). The day 13 feed contained 25 ng/mL hSCF, FLT3L and IL7; 10 ng/mL IL3, IL6, VEGFA, VEGFC, mCSF, FGF2 and EPO; and 1 ng/mL TPO. O₂ was increased to 10% at day 17 and held there for the remainder of culture. Days 17–20 used the same cytokine composition as day 13. From day 20, the cocktail was 25 ng/mL hSCF, FLT3L, IL7 and EPO; 10 ng/mL IL3, IL6, VEGFA, VEGFC, mCSF, FGF2 and gmCSF; 1 ng/mL TPO; and holotransferrin at 1:1000. From day 27, organoids were maintained in terminal medium: 20 ng/mL EPO; 5 ng/mL FLT3L and IL7; 2.5 ng/mL IL3, IL6 and hSCF; 1 ng/mL TPO; with holotransferrin at 1:1000.

### Ethics and human samples

Samples were acquired through studies that were compliant with the Declaration of Helsinki and Good Clinical Practice, and that were approved by regional ethics committees. Healthy donor CD34+, myelofibrosis, and secondary AML cells were obtained through the INForMed Study, University of Oxford (IRAS 199833; REC 16/LO/1376). Multiple myeloma patient material was provided by the Oxford Radcliffe Biobank (REC 19/SC/0173). *De novo* AML cells were obtained through IRAS:130811; REC 07Q1206/25, University of Birmingham. Written informed consent was received from all participants for the donation of human samples. Patient information is given in **Table S1**.

### Patient cell engraftment

Primary patient and healthy donor cells were engrafted on day 21 of organoid culture. Cryopreserved mononuclear cells were thawed and 1,000 viable cells engrafted per organoid. For imaging experiments, cells were labelled with CFSE (ThermoFisher, Cat no. C34564) prior to engraftment as per manufacturer’s recommendations (20-minute incubation in serum free conditions protected from light). Unengrafted organoids from the same differentiation batch were carried in parallel as controls. Chimeroids were maintained in terminal medium with 50:50 partial media changes at 3-4 day intervals and harvested 14 days after engraftment for single-cell RNA sequencing.

### Drug treatments

Chimeroids were allowed to establish for five days after engraftment, then received three treatment administrations at 72 h intervals, delivered with each 50:50 media change. All small-molecule compounds were obtained from MedChemExpress (MCE) and prepared as 10 mM stock solutions in DMSO where applicable. Multiple myeloma-engrafted chimeroids were treated with bortezomib (5 nM; MedChemExpress, Cat. No. HY-10227), ruxolitinib (100 nM; MedChemExpress, Cat. No. HY-50856) or celecoxib (20 µM; MedChemExpress, Cat. No. HY-14398), alone or in the indicated combinations, against a DMSO vehicle control. Secondary AML-engrafted chimeroids were treated with sotatercept (0.5 or 5 µg/mL; MedChemExpress, Cat. No. HY-P99590), galunisertib (0.5 or 5 µM; MedChemExpress, Cat. No. HY-13226), vactosertib (0.5 or 5 µM; MedChemExpress, Cat. No. HY-19928), venetoclax (100 nM; MedChemExpress, Cat. No. HY-15531) and azacitidine (1 µM; MedChemExpress, Cat. No. HY-10586), alone or in the indicated combinations, against matched DMSO or IgG controls.

### Imaging

Organoids were transferred from 96-well plates to 15 mL tubes using Pasteur pipettes, pooling 4-6 organoids per condition, and allowed to settle by gravitation. Medium was aspirated and organoids resuspended in 5 mL PBS for 5 min; this wash was repeated twice. Organoids were then fixed in 2 mL 4% paraformaldehyde for 30 min at room temperature, washed twice as above, and stored in PBS at 4°C until staining.

For immunostaining, two organoids per condition were transferred to 1.5 mL tubes and blocked in 1 mL organoid block buffer (described in Olijnik et al.) for 4–6 h at room temperature on rollers ^67^. Primary antibodies were diluted 1:250 in block buffer and 250 µL of diluted antibody solutions were added per tube, followed by incubation for 48 h at 4°C on rollers. Samples were washed three times in PBS before 250 µL secondary antibody cocktails were prepared and added (secondaries at 1:250, DAPI 1:1000, in PBS) for overnight incubation at 4°C on rollers. Samples were washed three times in PBS and transferred to 8-well ibidi chamber slides (ibidi, Cat no. 80827), positioned centrally, and embedded in 0.5% agarose in two layers: 20 µL to secure the organoid, set for 5 min, then 50 µL overlaid and set for 30 min at room temperature in the dark. Antibodies are listed in **Table S8**.

Samples were dehydrated through a sequential ethanol series, adding 150 µL per well for 15 min at each of 30%, 50%, 70% and 90%, followed by two 15 min steps in 100% ethanol.

Ethanol was aspirated and samples cleared in 150 µL ethyl cinnamate for 20 min at room temperature. Slides were sealed with parafilm and imaged immediately.

Imaging was performed on a Zeiss LSM 880 Axio Observer Z1 confocal microscope running Zen 2.3 SP1 FP3 (Black), using a Plan-Apochromat 10×/0.45 or C-ACHROPLAN 32×/0.85 W Korr VIS-IR objective at 0.6× zoom, acquiring Z-stacks. Quantification of αSMA and type I collagen signal was performed as described on maximum intensity projections of acquired data, with randomised 200 px x 200 px field of views sampled.

### Organoid dissociation

Organoids were collected by gravitation and washed twice in PBS. Dissociation was performed in collagenase D (Roche, Cat no. 11088866001) (2.5 mg/mL in HBSS) supplemented with 1% FBS and 1000 U/mL DNase I (Roche, Cat no. 10104159001) in IMDM, using approximately 1 mL of dissociation solution per 10 organoids. Samples were incubated at 37°C for 15–30 min with pipette trituration every 5–8 min until a single-cell suspension was obtained. Digestion was stopped by adding an equal volume of stopping buffer (PBS, 10% FBS and 20 mM EDTA).

### Flow cytometry

Dissociated organoids and the released cell fraction were combined, centrifuged at 300 × g for 5 min and resuspended in cold PBS. Samples were passed through a 50 µm filter into a V-bottom 96-well plate and washed with a further 200 µL cold PBS. Viability staining used Zombie NIR (BioLegend, Cat no. 423106) at 1:500 in PBS, 100 µL per sample, for 10 min at 4°C in the dark. Samples were washed twice in 200 µL cold PBS and blocked for 10 min at 4°C in 50 µL 2% FBS-PBS containing 1.5 µL Human TruStain FcX (BioLegend, Cat no. 422302). The staining mix was prepared in 50 µL BD Horizon Brilliant Stain Buffer (BD, Cat no. 566349) per sample and added directly to the blocking solution for 30 min at 4 °C in the dark. Samples were washed three times in 2% FBS-PBS, resuspended in 175 µL 2% FBS-PBS, and 25 µL CountBright Absolute Counting Beads (Invitrogen, Cat no. C36950) added for absolute quantification.

Samples were acquired and unmixed immediately on a Sony ID7000 spectral flow cytometer. Antibody panels and gating strategies are given in **Table S7** and **Fig. S7a**, respectively. From MM chimeroids, engrafted myeloma cells were identified within the live, non-erythroid population by CD38 and CD56 expression. The non-malignant haematopoietic compartment was quantified as CD45+ and erythroid cells as CD71+CD235ab+. From sAML chimeroids, sAML blasts were identified as CD117+, CD45+, CD14-. The remaining healthy compartment was broken into erythroid (CD71+ and/or CD235+), HSPCs (non-erythroid, CD34+, CD45+), and myeloid (non-erythroid, CD34-, CD45+, CD33+ and/or CD13+). Data were analysed in FlowJo v10.10.0.

Absolute cell counts were determined using CountBright Absolute Counting Beads. Raw cell counts were multiplied by the number of beads added (determined by the concentration listed for that bead lot and the volume added to the sample), divided by the raw bead count and the sample volume. The working equation is as follows:

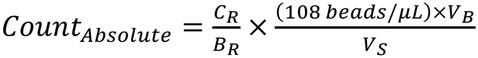

Where C_R_ is the raw cell count determined by flow cytometry. B_R_ is the raw bead count determined by flow cytometry. V_B_ is the volume of beads added, and V_S_ is the volume of the sample. This value is referred to as the normalised cell number.

### Prostaglandin quantification

Prostaglandin levels were quantified in chimeroid culture supernatants by ELISA using PGE₂ and PGD₂-Mox ELISA kits (Cayman Chemicals, Cat no. 514010 and 512011 respectively) following the manufacturer’s instructions. Supernatant was collected at the experimental endpoint, 14 days post-engraftment and 9 days after start of drug treatment. Media containing organoids were transferred from 96-well plates (Typically 6-8 wells) and pooled into 1.5ml Eppendorf tubes, followed by centrifugation at 300 x g for five minutes. The supernatant was then transferred into a clean tube and spined for another 5 minutes at 300 x g. The supernatant was then stored in – 80°C to be thawed on the ELISA experimental day. For the three donors, supernatant from different treatment conditions were tested in triplicates. Prostaglandin concentrations were then calculated based on the absorbance values following manufacturer instructions. Quantification of secreted PGE₂ and PGD₂ was performed in supernatants from MM-engrafted chimeroids following single-agent and combination treatment. For each treatment condition, supernatant was pooled from six chimeroid wells, and prostaglandin concentrations were quantified in technical triplicates across three MM-patient engrafted chimeroid samples

### Immunoblotting

A total of six chimeroids per condition/sample were lysed in RIPA Lysis and Extraction Buffer (Thermo Scientific™, Cat no. 10017003), supplemented with 1% Halt™ Protease and Phosphatase Inhibitor Cocktail (Thermo Scientific™, Cat no. 78441). Protein concentration was determined with pierce BCA Protein Assay Kit (ThermoFisher, Cat no. 23225). Equal amounts of protein across samples within the same patient (18, 28 and 26 ug per lane, respectively) were run on a 4-12% Bis-Tris gel and blotted onto nitrocellulose membranes. Membranes were stained with Ponceau S (Cell Signalling Technology, Cat no. 59803) and blocked with skim milk (10% w/v, 1.5 h, RT), followed by incubation with primary antibodies against SMAD2 (1/800, Cell Signalling Technology, Cat no. 5339), p-SMAD2 Ser465/467 (1/500, Cell Signalling Technology, Cat no. 3108), Vinculin (1/800, Cell Signalling Technology, Cat no. 13901) and HSP90 (1/1000, Santa Cruz Biotechnology, Cat no. sc-13119) at 4 C O/N. After washing membranes were incubated with secondary HRP-conjugated antibody (1/5000, Cell Signalling Technology, Cat no. 7074 or 1/5000, Cell Signalling Technology, Cat no. 7076) for 2 hours at RT. All antibodies used were diluted in skim milk (5% w/v) except anti-p-SMAD2 which was kept in BSA (5% w/v). Bands were detected with SuperSignal West Pico Plus and SuperSignal West Femto chemiluminescent substrates (ThermoFisher, Cat No. 34580 and Cat No. 34094) and SMAD2 and p-SMAD2 intensities were normalized to Ponceau S, Vinculin or HSP90 loading controls, followed by normalization of p-SMAD2 to total SMAD2 in Fiji (ImageJ version 2.9.0/1.53t).

### Single-cell RNA sequencing

Chimeroids were harvested 14 days after engraftment and dissociated as above. 8-12 organoids were pooled per sequenced samples, including released haematopoietic cells. Libraries were prepared using 10x Genomics 3’ chemistry as previously described, targeting a minimum of 20k cells per lane, and sequenced on through Novogene’s servies for a target depth of 50k reads per cell. Samples engrafted with genetically distinct donors were multiplexed where indicated and resolved computationally by genotype.

### Computational analysis

Full computational methods and related references, package versions and other details are given in the Supplementary Computational Methods. Briefly: reads were aligned with Cell Ranger and the atlas built on the intersection gene set across locally processed and deposit-derived samples. Cells were filtered on mitochondrial fraction and detected gene count, doublets identified by genotype demultiplexing (Souporcell) in multiplexed samples and by scDblFinder in single-genotype samples, and the 24 samples integrated with Harmony over sample identity and processing route after log-normalisation and selection of 3,000 variable features. Clustering at resolution 1.2 yielded 57 clusters which were condensed and annotated into 35 cell types across haematopoietic, stromal and endothelial compartments. Donor and organoid-derived cells were separated by genotype, and all donor analyses additionally gated on haematopoietic compartment identity. Differential abundance was computed with miloR, run separately on the donor haematopoietic and organoid-derived layers. Differential expression used the Wilcoxon rank-sum test on depth-matched cells within three compartment layers, with pathway enrichment by fgsea against MSigDB Hallmark and disease-identity scoring by UCell. Ligand-receptor analysis used a four-method rank consensus (CellPhoneDB-, NATMI-, Connectome- and log fold change-based) against the OmniPath Consensus resource, computed separately per compartment.

The virtual tumour microenvironment comprises 16 modules - eight literature-curated canonical niche programmes and eight data-driven programmes derived by consensus NMF at K = 8 on sample-balanced organoid-derived cells - scored per cell with AUCell across the organoid-derived compartment. OLiMPUS predicts these 16 module scores from donor haematopoietic pseudobulk by partial least squares regression across the 18 engrafted chimeroids, with generalisation estimated by fully nested leave-one-chimeroid-out cross-validation in which gene selection, scaling and component number are recomputed within each fold. The frozen estimator was applied to five external patient cohorts (269 patients) at the sample level with no refitting, with projection support reported per query as a continuous covariate. Chimeroid-defined modules were additionally scored with UCell in primary Xenium and Visium data, restricted in each capture to detected module genes with coverage reported alongside every score.

### Statistics and numerical reporting

Fold changes are calculated relative to the vehicle control, with increases expressed directly as the normalised ratio and decreases expressed as the negative reciprocal (1 / normalised ratio). These are reported as either directional (unsigned) fold change (with directionality defined by ‘increase’ or ‘decrease’) or a symmetric fold change (with directionality defined by positive and negative numbers). Data is presented as mean ± SD or mean alone. Statistics were conducted in GraphPad Prism v11.1.0.

### Resource Availability Lead contact

Further information and requests for resources and reagents should be directed to the lead contact: Abdullah O. Khan.

## Materials availability

Cell lines and other unique resources in this study may be available under reasonable request, with a completed materials transfer agreement. Note that further experimental details and troubleshooting is available through: https://groups.google.com/g/morerganoids.

## Supporting information

Supplemental computational methods

## Acknowledgements

The authors would like to acknowledge patients and their families for the generous provision of patient material. The authors would also like to thank and acknowledge the WIMM core facilities, in particular sequencing (Advanced Single Cell Omiocs Facility), flow cytometry and imaging (Wolfson Imaging Centre), for their contributions and support.

## Data availability statement

Single-cell RNA-sequencing data generated in this study have been deposited in the NCBI Gene Expression Omnibus under accession GSE355844 (reviewer access token mlypkgkajdefrat). This includes raw data and an annotated R object from which analysis herein was primarily performed. Six further chimeroid libraries were deposited previously under GSE287648 (GSM8749352–GSM8749357) and are cross-referenced rather than re-deposited. The integrated annotated atlas (324,301 cells across 24 samples) and the frozen imputation model object are provided as series-level supplementary files.

Previously published datasets reanalysed here are available under GSE144568 (Psaila et al.), GSE124310 (Zavidij et al.), GSE226340 (Rodriguez-Meira et al.), PRJNA1070224 (Jung et al.) and https://doi.org/10.48420/27269946 (Whittle *et al.* - note that this is a metanalysis with the results accessible through the DOI. The full accessions for all 20 constituent data sets are available through the publication).

All analysis code is available at https://github.com/khanaswimm/OLiMPUS_v1. The repository is private during peer review and is available through the reviewer access token supplied to the journal for reviewers.

## Author Contributions

AOK conceived of the project, authored the manuscript and funded the study. SAA, AOK, YS and JR performed cell culture, patient engraftment, and drug treatment experiments. AOK performed computational analysis with support from KJ. AB performed flow cytometry and wet related analysis. RB performed imaging experiments. HA performed and quantified western blots. RC reviewed the manuscript and machine learning methodology. AM, DN SG, SK, and CB advised on and provided patient samples. KG assisted with the computational pipeline. All authors reviewed the manuscript prior to submission.

## AI usage statement

Anthropic’s Claude AI was used to facilitate the code base for this project, and to refine language and messaging in the manuscript. Oxford University’s ChatGPT Edu account was used to review the manuscript and refine language. The authors confirm that they were responsible for conceptualisation and development, with assistance and support from the aforementioned AIs.

