## Supplemental computational methods for "Organoid-learned inference of microenvironment states reveals niche-directed therapeutic vulnerabilities"

### Supplementary Computational Methods

**Chimeroid atlas: sample set and definitions**

The chimeroid atlas comprises 24 samples: six unengrafted combined bone and bone marrow organoids (comBOs), five healthy-donor-engrafted chimeroids (HD) and 13 disease-engrafted chimeroids (MF, n = 4; sAML, n = 4; MM, n = 3; de novo AML, n = 2). The 18 engrafted samples constituted the training set for OLiMPUS. Three of the five HD samples were multiplexed two-donor preparations and were treated as single biological samples in analyses of HD and engraftment-associated variation.

Following quality control and filtering, the integrated atlas contained 324,301 cells. These comprised 238,337 iPSC-derived cells and 85,964 donor-derived cells. By compartment, the atlas contained 255,898 haematopoietic, 65,798 stromal and 2,610 endothelial cells. Cell numbers by experimental arm were MF (84,736), unengrafted (80,772), sAML (54,304), HD (45,623), MM (31,550) and de novo AML (27,321). Clustering at resolution 1.2 identified 57 clusters, which were annotated into 35 cell types based on marker expression.

The organoid-derived niche was defined as all cells with cell_origin == "iPSC", encompassing both stromal and haematopoietic populations. The stromal compartment was defined separately as compartment == "stromal". Donor-derived analyses were restricted to cells with cell_origin == "Donor" and compartment == "haem"; a small number of donor-labelled stromal cells were excluded as demultiplexing artefacts.

Ten cell types were detected in fewer than three HD samples: T cells, cycling T cells, osteoprogenitors, stressed mesenchymal stromal cells (MSCs), myofibroblasts, plasma cells, Schwann-like cells, B-lineage cells, plasmacytoid dendritic cells (pDCs) and osteoclast-like macrophages. These populations were excluded from analyses requiring per-sample comparisons. In particular, differential-abundance signals for the two T-cell populations were assessed using neighbourhood-level analyses only and could not be corroborated by per-sample contrasts.

**Atlas assembly, quality control and integration**

Sequencing reads were aligned and quantified using Cell Ranger against the GRCh38 reference transcriptome (refdata-gex-GRCh38-2020-A). Samples were processed across three acquisition groups. The CSC_2024 batch comprised 93,969 cells (ANGEL_13–ANGEL_20), while the EGO_2025 batch comprised 215,326 cells (ANGEL_1–ANGEL_12 and ANGEL_21). An additional 15,011 cells were obtained from three multiplexed healthy-donor samples processed using an earlier pipeline.

CSC_2024 and EGO_2025 data were processed using Cell Ranger v9.0.0; the additional healthy-donor samples were processed using Cell Ranger v7.0.0. To maintain a consistent feature space, integration was performed using the intersection of genes quantified across both processing pipelines (32,417 genes). Ambient RNA correction was performed using CellBender v0.3.0. Genotype-based demultiplexing and doublet identification were performed using Souporcell and scDblFinder, respectively.

Cells were excluded if they contained more than 20% mitochondrial reads, fewer than 300 detected genes or more than 9,000 detected genes. Multiplexed samples were demultiplexed using Souporcell with k = 2 or k = 3, according to the number of genotypes represented, using the GRCh38 common-variant reference (common_variants_grch38.fixed.vcf). This was applied to 12 samples (ANGEL_1–ANGEL_12). Cells assigned ambiguously to two genotypes were flagged as doublets. Single-genotype iPSC-only samples, which could not be genotype-demultiplexed, were assessed using scDblFinder.

Following integration, 981 Souporcell-flagged cells were additionally removed by post-integration filtering. These represented 6.6% of the cells in the affected samples and less than 0.3% of the integrated atlas.

Counts were normalised, 3,000 variable features were selected, and principal components were calculated. Batch correction was performed using Harmony v1.2.4, incorporating sample identity and acquisition batch as grouping variables.

Cell types were annotated using canonical marker expression, as detailed in **Fig. S1**. Additional healthy-donor samples were annotated by label transfer from the established atlas, transferring cell-type, compartment and cluster identities using 3,000 variable features and log-normalised expression matrices for both reference and query datasets. Transferred labels were checked against canonical marker expression.

**Differential abundance**

Differential abundance was assessed using miloR on the Harmony-corrected embedding. A k-nearest-neighbour graph was constructed using k = 30 and d = 30, with neighbourhoods defined at a proportion of 0.1. Sample-level neighbourhood counts were tested using edgeR, with correction for multiple testing by spatial false discovery rate (FDR).

Analyses were performed independently for two cellular compartments: donor-derived haematopoietic cells (6,645 neighbourhoods) and the iPSC-derived niche (18,015 neighbourhoods). Neighbourhoods were considered differentially abundant at spatial FDR < 0.1, unless an alternative threshold is specified in the relevant figure legend. Differential-abundance testing of donor-derived MM cells was not performed because this compartment consisted almost entirely of malignant plasma cells.

**Differential expression and pathway enrichment**

Differential expression was assessed using the Wilcoxon rank-sum test, independently across three compartments: iPSC-derived stroma, donor-derived haematopoietic cells and iPSC-derived haematopoietic cells. Cells were sampled across contributing samples to a maximum of 5,000 per cell group before testing.

Genes were considered differentially expressed at adjusted P < 0.05, with strongly differentially expressed genes additionally requiring an absolute log₂ fold change ≥ 0.5. Fold-change thresholds were applied after statistical testing. Analyses used the Seurat implementation throughout.

Pseudobulk differential expression was performed in parallel using DESeq2 as a sample-level comparison. Gene-set enrichment analysis was performed using fgsea, with genes ranked by their differential-expression statistic and tested against the MSigDB Hallmark collection.

**Cell–cell communication**

Ligand–receptor analysis was performed using a four-method consensus approach implemented within the LIANA framework, using the OmniPath consensus ligand–receptor resource.

The four scoring methods comprised: (1) a CellPhoneDB-style mean of ligand expression in the source population and receptor expression in the target, subject to an expression-fraction filter; (2) NATMI-style specificity weighting, based on expression relative to the mean across cell types; (3) a Connectome-style product of z-scored ligand and receptor expression; and (4) the summed log fold changes of ligand and receptor relative to the global mean.

Interactions were considered if at least 10% of cells in both source and target populations expressed the corresponding ligand or receptor, with a minimum of 10 cells per cell type. Each analysis was downsampled to 50,000 cells. Scores were converted to within-method percentile ranks and averaged to generate an aggregate consensus rank, avoiding direct comparison of the different scoring scales.

Analyses were performed separately for donor-derived haematopoietic and iPSC-derived populations. Differentially ranked interactions were subsequently grouped by pathway and direction of signalling for downstream analysis.

**Consensus non-negative matrix factorisation programme derivation**

Data-driven transcriptional programmes were identified by consensus non-negative matrix factorisation (cNMF) using the complete iPSC-derived compartment, encompassing haematopoietic, stromal and endothelial niche populations. A total of 30,000 cells were selected with equal representation from each of the 24 samples (1,250 cells per sample). The resulting dataset comprised 19,944 haematopoietic, 9,696 stromal and 360 endothelial cells. Unengrafted organoids were included.

Before factorisation, four gene classes were excluded: haemoglobin genes; HLA class I, B2M, MIC, KIR and LILR genes; ribosomal genes; and mitochondrial and chromosome-Y genes. This reduced the influence of allogeneic-mismatch-associated transcription and non-specific high-variance genes on programme derivation. The 3,000 remaining high-variance genes were retained for analysis.

Consensus factorisation was performed over K = 5–12, with 200 iterations per rank and a local density threshold of 0.1, using the cNMF Python package. Eight programmes were selected based on programme resolution and biological interpretability. Mean silhouette scores differed by 0.005 between K = 6 and K = 8 (0.877 and 0.871, respectively), whereas reconstruction error decreased monotonically with increasing K. Each final programme was represented by its 50 highest-scoring genes.

**Virtual tumour microenvironment construction**

The initial vTME comprised 17 gene-set modules: nine literature-curated canonical programmes and eight data-driven cNMF programmes. The canonical programmes encompassed fibrotic extracellular matrix (ECM), HSC niche, inflammatory, senescence, osteogenic, endothelial, metabolic, adipogenic and acute-activation functions. These gene sets contained 16–33 genes and were defined using NMF decomposition, Gene Ontology enrichment, and Jaccard overlap with published bone marrow niche signatures (Baccin et al., 2020; Baryawno et al., 2019; Tikhonova et al., 2019).

The eight cNMF programmes represented mast/MM, fibrotic ECM, EMT/mesenchymal, macrophage, proliferation, antigen presentation, MK/platelet and endothelial-associated transcription. Each comprised 50 genes selected by cNMF programme loading.

All 17 modules were initially scored, but the canonical fibrotic ECM module was excluded from downstream analyses because of substantial overlap with the cNMF fibrotic ECM programme (Spearman ρ = 0.74). The cNMF module showed stronger leave-one-out predictive performance (ρ = 0.54 versus 0.30). The final vTME therefore comprised 16 modules (eight canonical and eight cNMF programmes; designated canon-16).

Module activity was quantified per cell using AUCell (Aibar et al., 2017), applied to 238,337 iPSC-derived cells and 30,826 genes. The default aucMaxRank parameter was used, corresponding to the top 5% of genes (1,542 genes). Scores were calculated in batches of 40,000 cells using SerialParam (BiocParallel). Gene sets required a minimum of five detected genes. Module scores were subsequently z-scaled across cells.

A UMAP embedding of the vTME score space was generated using uwot (n_neighbors = 30, min_dist = 0.3, metric = Euclidean, n_components = 2, seed = 42), using a random subsample of 30,000 cells.

**Niche imputation: OLiMPUS model training and validation**

OLiMPUS predicts niche programme activity from donor-derived haematopoietic transcription using partial least-squares (PLS) regression. Model training used the 18 engrafted chimeroids, for which matched haematopoietic and experimentally measured niche profiles were available.

The predictor matrix (X) consisted of sample-level donor haematopoietic pseudobulk expression. Single-cell counts were normalised to counts per million (CPM), log1p-transformed and averaged to generate a pseudobulk expression profile for each sample. The 2,000 genes with the highest variance across donor haematopoietic expression profiles were retained as model features.

Per-gene centring and scaling parameters were calculated from the training-cell expression data and applied consistently to the sample-level predictors. The response matrix (Y) comprised the sample-level mean AUCell scores for the 16 canon-16 modules, scaled per module. The resulting training matrices comprised 18 samples by 2,000 predictor genes (X) and 18 samples by 16 niche programmes (Y).

PLS regression was performed using the pls R package (Mevik and Wehrens, 2007; method = oscorespls). The number of latent components was selected using the minimum leave-one-out root-mean-square error of prediction (RMSEP), averaged across the 16 modules, subject to a prespecified minimum and maximum number of components. The final model was fitted using five components.

The frozen OLiMPUS estimator contains the selected gene features, per-gene centring and scaling parameters, regression coefficients, training reference scores, the out-of-distribution diagnostic settings and the model application function. These parameters were retained for consistent projection of independent patient datasets.

Generalisation performance was assessed using fully nested leave-one-chimeroid-out cross-validation. In each of the 18 folds, one chimeroid was held out, and feature selection, centering, scaling, and component selection were repeated using only the remaining 17 samples. The selected model was then applied to the held-out sample to predict its 16-module vTME profile. Predictive performance was quantified for each module by Spearman correlation between predicted and measured scores across the 18 held-out chimeroids. Concordance varied by module: nested ρ ranged from 0.11 (senescence) to 0.60 (macrophage), with a median of 0.44 across the 16 modules, and 9 of 16 modules remained significant after Benjamini–Hochberg correction of permutation P values (**Fig. S5A**; **Table S4**). Because each ρ is computed across all chimeroids pooled, it reflects separation between disease arms as well as variation within them; these two contributions are distinguished using the global-mean and arm-mean baselines (**Fig. 4C**). Relative to the non-nested estimate, nesting lowered ρ for 12 of 16 modules (median change −0.08; **Fig. S5B**). When scores were averaged within disease arm, predicted and measured arm means were positively rank-correlated for all 16 modules (median ρ = 0.70; five arms), consistent with recovery of disease-level niche state.

**External patient projection and model-support diagnostics**

External patient datasets were projected using the frozen OLiMPUS estimator. For each patient, donor-derived haematopoietic cells were pseudobulked using the same cell-level normalisation and averaging procedure applied during model training. Expression profiles were aligned to the frozen 2,000-gene feature set, with missing genes assigned zero values. Training-derived centering and scaling parameters and regression coefficients were then applied to generate the predicted 16-module niche profile.

Two diagnostics were calculated to characterise the relationship between each patient sample and the chimeroid training reference. First, Mahalanobis distance (D²) was calculated between each query sample and the 18 training samples in the five-component PLS score space. Second, the reconstruction residual was calculated as the proportion of the standardised query vector lying outside the PLS subspace:

$$Recon_{residual} = \frac{\left| \left| z - W\left( W^{T}W \right)^{-1}W^{T}z \right| \right|}{\left| \left| z \right| \right|}$$

Where z is the standardized query vector and W defines the retained PLS subspace.

The proposed distance threshold was not used to exclude external samples. Assessment against a deliberately incompatible stromal pseudobulk control showed that Mahalanobis distance alone did not reliably identify incompatible inputs. The stromal control had D² = 1.41, below the median of the held-out reference-derived null distribution (4.11). Reconstruction residuals provided a complementary measure (0.925 for the stromal control and 0.616 for Zavidij). Both diagnostics were therefore retained as continuous measures of projection support rather than used as admission criteria.

Gene-set coverage was assessed for each projected sample using loading-weighted coverage (min_Cpk) and the proportion of model input genes detected (hvg_frac).

Absolute imputed scores were not directly compared between cohorts because differences in cellular composition, enrichment strategy and sequencing platform resulted in cohort-wide shifts in score magnitude. Disease-associated inference was therefore performed within each cohort using internal healthy controls wherever available (**Fig. 4d**). For the two cohorts without internal healthy donors (Jung MF and Rodriguez-Meira sAML), programme scores were standardised to the median and standard deviation of healthy donors pooled from the Zavidij, Psaila and Whittle cohorts (n = 9, 6 and 46) and multiplied by the sign of the measured chimeroid difference for the corresponding disease arm. Because this projection has no matched control, its validity was assessed with three control analyses on the ten programmes with R²_global > 0. First, each healthy-donor cohort was held out in turn, standardised to the other two and oriented identically, and the number of programmes lying on the predicted side and outside the range of the reference cohort medians was counted. Second, for cohorts with internal healthy donors (Psaila MF, Zavidij MM and Whittle AML), disease-group medians were standardised to the cohort’s own healthy donors and, separately, to the other two healthy cohorts, and the two profiles were compared by sign agreement and Spearman correlation. Third, Jung MF and Psaila MF were compared directly in units of Psaila healthy-donor standard deviation.

#### External patient cohorts

Five publicly available single-cell RNA-seq cohorts totalling **269 patients** were projected: 61 healthy donors and 208 with disease across four cancers. These are listed with links in Table S5 Cohort provenance.

| cohort | n | strata | accession | cells |
| --- | --- | --- | --- | --- |
| Psaila et al., 2020 (MF) | 21 | 15 MF, 6 HD; CD34-selected | E-MTAB-9801 | 120,196 |
| Zavidij et al., 2020 (MM) | 32 | 9 healthy, 5 MGUS, 3 SMM-low, 8 SMM-high, 7 MM; CD138-depleted, CD45-selected (138N45P) | GSE124310 | 25,548 |
| Rodriguez-Meira et al., 2023 (sAML) | 11 | sAML; TARGET-seq, MNC 90.5% + CD34⁺ 5.3% | GSE226340 | 17,855 |
| Jung et al., 2025 (MF) | 19 | MF; whole marrow MNC (Ficoll) | PRJNA1070224 | 108,413 |
| Whittle et al., 2026 (de novo AML) | 186 of 188 | 46 HD, 56 favourable, 17 intermediate, 38 non-TP53 adverse, 8 TP53, 21 unclassified; integrated from 20 studies | GEO (h5ad) | 149,141 |

Cell annotations and metadata were standardised using a common schema, retaining disease, patient identity, cell-type, lineage, stage and compartment information. Raw integer count matrices were verified and log-normalised expression layers were generated where absent. Original cell-type annotations were retained where available; otherwise, lineage assignments were derived from marker expression at the cluster level.

Patient queries comprised haematopoietic cells, with malignant populations retained as part of the predictor. Non-haematopoietic populations were excluded where identified: 57 stromal cells (0.038% of the Whittle dataset) were removed, while no cells were excluded from the other cohorts.

#### **Disease contrasts and transport analysis**

For each patient cohort, OLiMPUS predictions were used to calculate rank-based AUCs for the relevant clinical comparison. Expected programme direction was defined independently from the chimeroid reference as the sign of the measured disease-arm versus HD contrast. For directional concordance analyses, modules with a negative expected direction were reflected (1 − AUC), such that scores above 0.5 indicated patient-group separation in the direction predicted by the chimeroid reference.

The primary transport analysis assessed the association between experimentally measured niche effects and patient disease separation. For each module, the standardised chimeroid effect (Cohen's d, calculated as the disease-arm versus HD contrast using the pooled within-arm standard deviation) was correlated across modules with the corresponding raw, unreflected patient AUC. Spearman correlation was used as the primary measure.

Statistical significance was assessed using within-cohort permutation testing. Clinical group labels were reassigned, and AUCs across all 16 modules were recalculated jointly for each permutation, preserving covariance between module scores. Permutations were enumerated completely for Zavidij (11,440 assignments) and Psaila (54,264 assignments). For Whittle, permutations were sampled under a fixed random seed.

Modules with near-zero chimeroid effects (absolute Δ < 0.005) were excluded from directional-concordance summaries because their expected orientation was not defined. This excluded three modules from Zavidij (13 of 13 remaining modules concordant), two from Psaila (12 of 14 concordant) and one from Whittle (5 of 15 concordant).

Three additional analyses were performed. First, Pearson correlations were calculated as a sensitivity analysis alongside the prespecified Spearman statistic. Second, concordance was assessed among modules with the largest measured chimeroid effects (|d| > 1). Third, the difference in median direction-adjusted AUC between haem-informative modules (positive cross-validated R² against the global baseline) and modules not meeting this criterion was calculated. This comparison was designated T and was used to assess whether predictive classification in chimeroids was associated with stronger patient-level discrimination.

Disease comparisons were defined as follows: Zavidij, MM versus internal healthy donors; Psaila, MF versus internal healthy donors; and Whittle, ELN adverse-risk (non-TP53 adverse and TP53-mutant samples combined) versus favourable-risk AML. The unclassified Whittle group was excluded from the ELN comparison. Although Whittle contained 46 healthy donors, the AML-versus-healthy contrast was not used for primary transport analysis because it showed a broad, near-uniform shift across programmes and was not the same biological contrast represented by the chimeroid disease-versus-healthy reference. Jung and Rodriguez-Meira lacked internal healthy controls and were therefore projected descriptively.

The mast-associated programme was additionally assessed as a disease-specific MM exemplar by calculating its univariate AUC for MM versus internal healthy marrow.

#### **Within-cohort displacement analysis**

Within-cohort displacement was assessed by projecting patient scores onto a direction defined by the difference between the chimeroid disease-arm and HD mean profiles. This reference-derived direction was normalised before application to patient data and was not estimated from the patient cohorts.

Disease and healthy-donor samples were treated as independent groups. Differences along the reference-defined direction were quantified using a Welch two-sample statistic to account for unequal sample sizes and variances. Statistical significance was assessed using within-cohort permutation of group labels, with at least 100,000 permutations per comparison. The ordinary Welch-test P value was also reported for reference. Results included the estimated effect relative to the control-group standard deviation, Monte Carlo error, leave-one-out sensitivity analyses and patient-level bootstrap intervals.

#### **Dimensionality of the imputed vTME profile**

The dimensionality analysis assessed whether imputed niche profiles retained variation across multiple programmes rather than collapsing onto a single dominant axis.

The effective number of contributing dimensions was quantified using the participation ratio (PR) calculated from the eigenvalues of the module-score covariance matrix:

$$PR = \frac{\left( \Sigma\lambda\right)^{2}}{\Sigma\lambda^{2}}$$

Where λ denotes the eigenvalues of the covariance matrix. Values approaching 1 indicate that variation is dominated by a single component, whereas values approaching the total number of modules indicate a more evenly distributed covariance structure.

Because PR depends on sample size, external cohorts were repeatedly subsampled to match the 18-sample chimeroid reference (2,000 resamples). The nested leave-one-chimeroid-out prediction profiles were used as the comparator for patient-level predictions to account for the reduction in dimensionality expected from regression.

#### **Commensurability of gene-level and module-level analyses**

The gene-level target panel comprised 109 genes, of which 48 (44%) were included in the frozen 2,000-gene OLiMPUS feature set. The remaining genes were therefore not directly represented in the module-level predictor. Gene-level and module-level analyses were consequently treated as separate measurements and were not combined. Gene-set coverage was assessed using the overlap between each module's defining genes and the model feature set, alongside the proportion of model features detected in each patient cohort.

#### **Primary spatial validation**

Chimeroid-defined vTME programmes were evaluated in a Xenium MM bone marrow dataset (GSE299207; 5,000-gene panel, 19 captures).

Programme activity was quantified using UCel. For each dataset, scoring was restricted to module genes represented on the platform and detected in the relevant capture. Gene coverage was calculated and reported alongside module scores. Following detection filtering, 650 genes from the vTME gene space were represented in the Xenium panel. The mast-associated module had the lowest coverage, with 19 of its 50 genes detected.

For Xenium analyses, tumour and microenvironment regions were defined within individual captures and scored separately. Comparisons across disease stages were matched for transcript-detection depth to account for differences in coverage between captures.

#### **Statistics, software and reproducibility**

Analyses were performed in R and Python on the Oxford CCB cluster. The atlas processing and downstream cell-level analyses were conducted using R 4.5.3, including quality control, integration, annotation, differential abundance, differential expression, pathway enrichment and cell–cell communication. OLiMPUS model development, cross-validation, external patient projection, support diagnostics and transport analyses were conducted using R 4.6.1.

The atlas analysis used the following principal software versions: Seurat 5.5.0, SeuratObject 5.4.0, harmony 1.2.4, Matrix 1.7-4, msigdbr 25.1.1, scDblFinder 1.24.0, UCell 2.14.0, AUCell 1.32.0, GSEABase 1.72.0, BiocParallel 1.44.0, SpatialExperiment 1.20.0, miloR 2.6.0, edgeR 4.8.2, DESeq2 1.50.2, fgsea 1.36.2, decoupleR 2.16.0, uwot 0.2.4, presto 1.0.0, FNN 1.1.4.1 and irlba 2.3.5.1.

The OLiMPUS analysis used pls 2.9.0, Matrix 1.7.5 and data.table 1.18.4.

Consensus NMF was performed in Python using the cnmf package. The analysis environment comprised Python 3.11.17, cnmf 1.7.0, scanpy 1.11.5, anndata 0.12.6, numpy 2.2.5, scipy 1.15.3, pandas 2.3.3 and scikit-learn 1.7.2.

Random seeds were specified in analysis scripts for sampling steps, including cNMF input selection, vTME embedding generation and balanced downsampling for differential expression.
