## Supplemental material for "Organoid-learned inference of microenvironment states reveals niche-directed therapeutic vulnerabilities"

**Supplementary Figures and Legends**

**Supplementary Table 1. Patient and chimeroid sample characteristics.** Table documenting details of primary patient material used for both sequencing and functional testing.

**Supplementary Table 2. Single-cell atlas composition by sample and compartment.** Post-quality control cell counts for each of the 24 chimeroid samples in the integrated atlas (324,301 cells), split into hiPSC-derived niche cells (stromal, haematopoietic, endothelial) and donor-derived haematopoietic cells.

**Supplementary Table 3. Canonical and cNMF-derived vTME programme gene sets.** Gene lists defining the 16 virtual tumour microenvironment (vTME) programmes (eight curated canonical sets and eight consensus non-negative matrix factorisation-derived programmes (K = 8)) with the rank of each gene within its programme; 598 gene–programme assignments in total. These are the frozen definitions used throughout.

**Supplementary Table 4. Nested leave-one-chimeroid-out OLiMPUS performance.** Per-programme Spearman concordance between held-out predicted and measured virtual tumour microenvironment (vTME) activity across the 18 engrafted chimeroids, with highly variable genes, centring, scaling and component number recomputed inside each fold (primary validation estimate), permutation P values with Benjamini–Hochberg correction, leave-one-out R² against global-mean and disease-arm-mean baselines, and area under the curve for the multiple myeloma-discriminative mast programme. The non-nested historical ρ is reported alongside as a sensitivity/reproduction estimate only.

**Supplementary Table 5. External patient cohort characteristics and provenance.** The five independent patient cohorts (269 patients) by accession, platform, assay chemistry, cell-selection strategy, patient and cell numbers, and median fraction of the reference highly variable genes detected. Cohort chemistry differs materially (plate-based and droplet; sorted, CD34-selected and whole-marrow), which underlies the gene-coverage spread in **Table S6** and should not be read as a biological difference.

**Supplementary Table 6. External cohort gene coverage and model applicability diagnostics.** Per patient and cohort: number of cells, fraction of the 2,000 reference highly variable genes observed, minimum loading-weighted coverage across retained latent components (C_pk), and Mahalanobis distance from the 18-chimeroid training distribution in latent space. Pre-declared applicability thresholds: C_pk ≥ 0.60 on every retained component and distance within the 95th percentile of the reference distribution.

**Supplementary Table 7. Spectral flow cytometry antibody panel.** Fluorophore, marker, clone, supplier, catalogue number, dilution and detector assignment for the panel used to phenotype chimeroid output.

**Supplementary Table 8. Immunofluorescence antibodies and staining reagents.** Primary and secondary antibodies and nuclear stain used for immunostaining, with supplier, catalogue number, clone and working dilution.

**Supplementary Figures:**

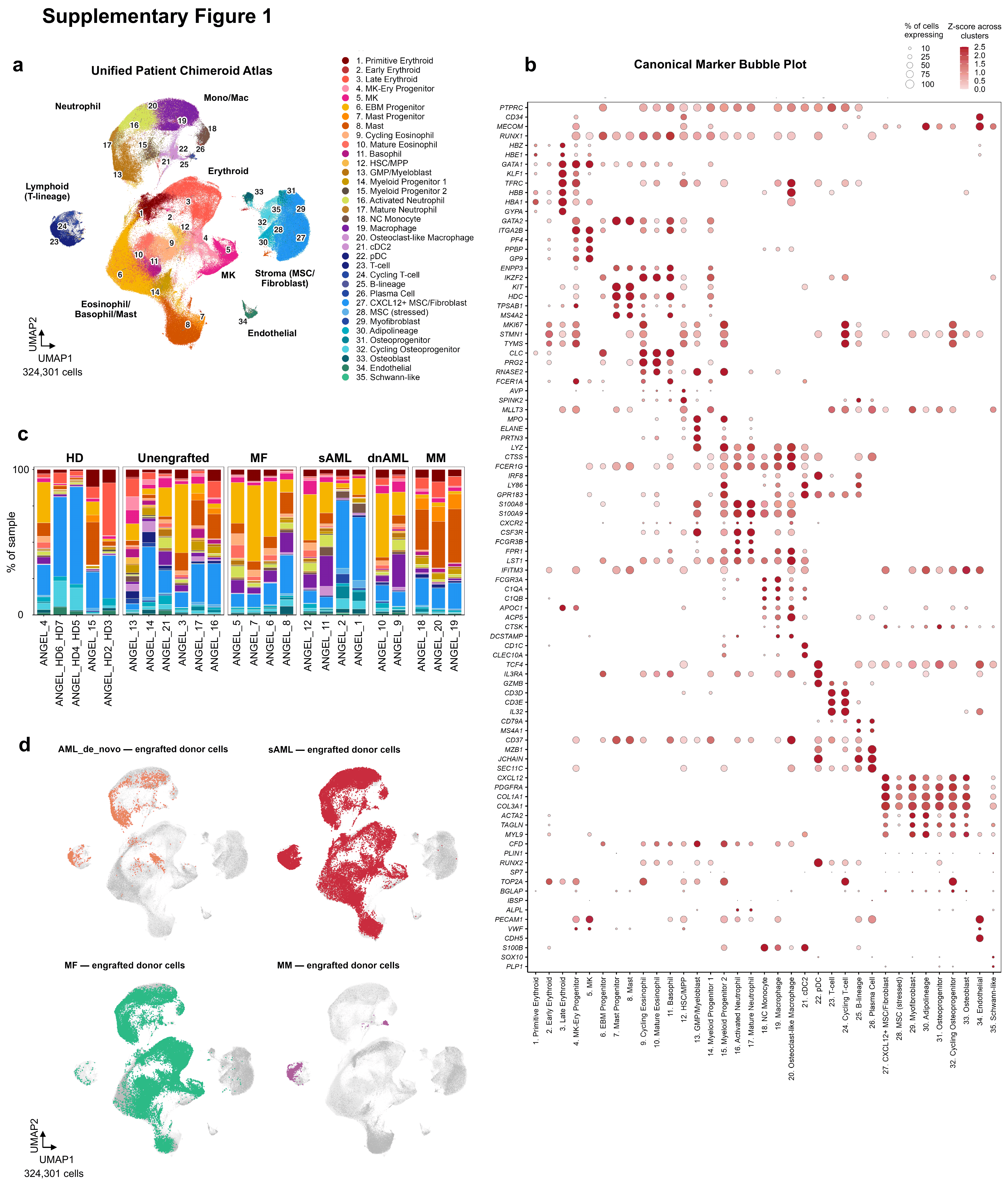

**Supplementary Figure 1. Single-cell characterisation of the patient chimeroid atlas.**

**(a)** UMAP representation of the integrated patient chimeroid atlas comprising 324,301 cells from 24 samples. 324,301 cells from 24 samples (unengrafted comBOs, n = 6; healthy-donor (HD) chimeroids, n = 5; myelofibrosis (MF), n = 4; secondary acute myeloid leukaemia (sAML), n = 4; *de novo* AML (dnAML), n = 2; multiple myeloma (MM), n = 3), integrated with Harmony over sample identity and acquisition batch. Each point is one cell, coloured by its annotated cell state. 57 clusters were initially identified (resolution 1.2) and categorized into the 35 annotated. Megakaryocyte (MK), eosinophil-basophil-mast (EBM), haematopoietic stem cell (HSC), multipotent progenitor (MPP), granulocyte-monocyte progenitor (GMP), non-classical (NC), type 2 conventional dendritic cell (cDC2), plasmacytoid dendritic cell (pDC), mesenchymal stromal cell (MSC).

**(b)** Canonical lineage-marker expression across annotated cell populations. Dot size represents the percentage of cells expressing each marker, and colour represents the scaled expression score (Z-scored across the 35 cell types). Marker combinations support the assignment of haematopoietic, endothelial and stromal identities. Only above-average gene–state combinations (z > 0) are drawn. Cells are pooled per state across all 24 samples and include donor-derived cells

**(c)** Relative cell-type composition of individual chimeroids, grouped by donor type and split by sample. Colours correspond to the cell identities in (a), each bar shows the percentage of that sample’s cells assigned to each of the 35 annotated sample types. Bars reflect both donor- and hiPSC derived cells (whole sample composition).

**(d)** UMAP representations highlighting donor-derived haematopoietic cells within selected disease groups, separated by Souporcell demultiplexing, illustrating the distribution of engrafted populations across the integrated atlas. Donor cells for each disease are colour coded and overlaid on gray points representing the whole sample.

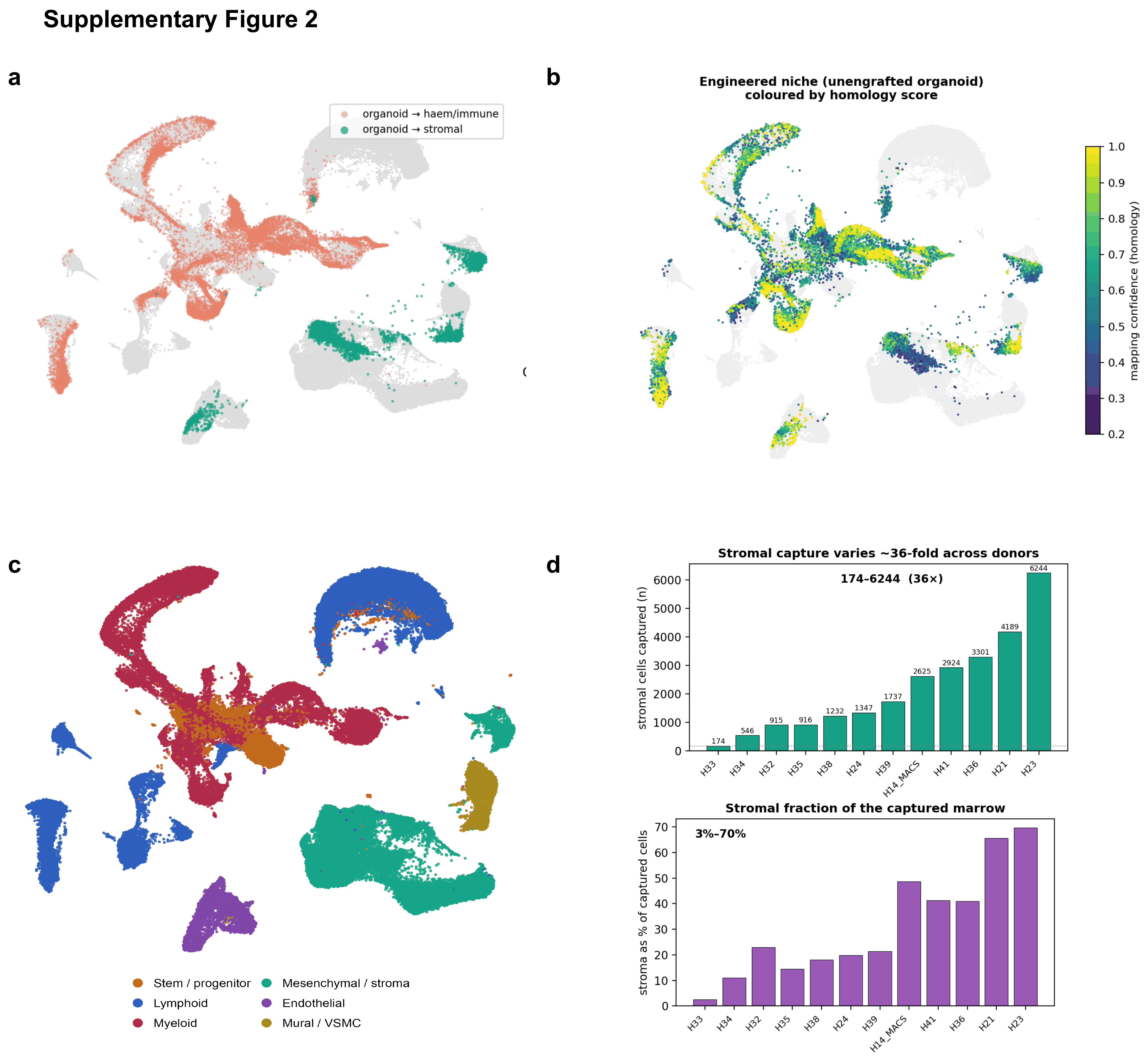
**Supplementary Figure 2. Transcriptional homology between combined bone and bone marrow organoids (comBOs) and primary human bone marrow.**

**(a)** UMAP of unengrafted combined bone and bone marrow organoid (comBO) cells and reference primary bone marrow cells (Bandhopadyay *et al.*) following Symphony integration, coloured by dataset of origin. 30,000 combo cells were randomly sampled across the data set and projected onto the 82,742 cell atlas. 26,301 cells mapped with high confidence.

**(b)** Cell-level transcriptional correspondence between organoid populations and the primary bone marrow reference, assessed using Symphony mapping scores (0.1-1 values colour coded in viridis). Median homology score was 0.85 *(n =* 30000 randomly sampled cells).

**(c)** Integrated UMAP coloured by broad cell-lineage annotation. 82,742 reference cells on the same coordinates, coloured by six lineage classes: stem/progenitor (HSC, MPP and cycling HSPCs only; 5,158 cells), lymphoid (including CLP and plasma cells; 27,727), myeloid (including GMP, MEP, erythroid, megakaryocyte and dendritic-cell labels; 20,532), mesenchymal/stroma (including osteoblast; 21,264), endothelial (sinusoidal and arterial; 4,886) and mural/vascular smooth muscle (VSMC; 3,175).

**(d)** Quantification of stromal cell capture across donors, including the number of stromal cells recovered and the proportion of captured marrow cells assigned to the stromal compartment, highlighting heterogeneity and capture difficulty in high-quality bone marrow atlases. Top: number of stromal cells captured per donor (n; bar labels give exact counts). The range is 174–6,244, a 36-fold difference. Bottom: stroma as a percentage of all captured cells per donor, ranging from 3% to 70%. This panel shows how unevenly primary atlases sample marrow stroma. The density of organoid-to-stroma mapping in (a) and (b) should therefore not be read as relative abundance.

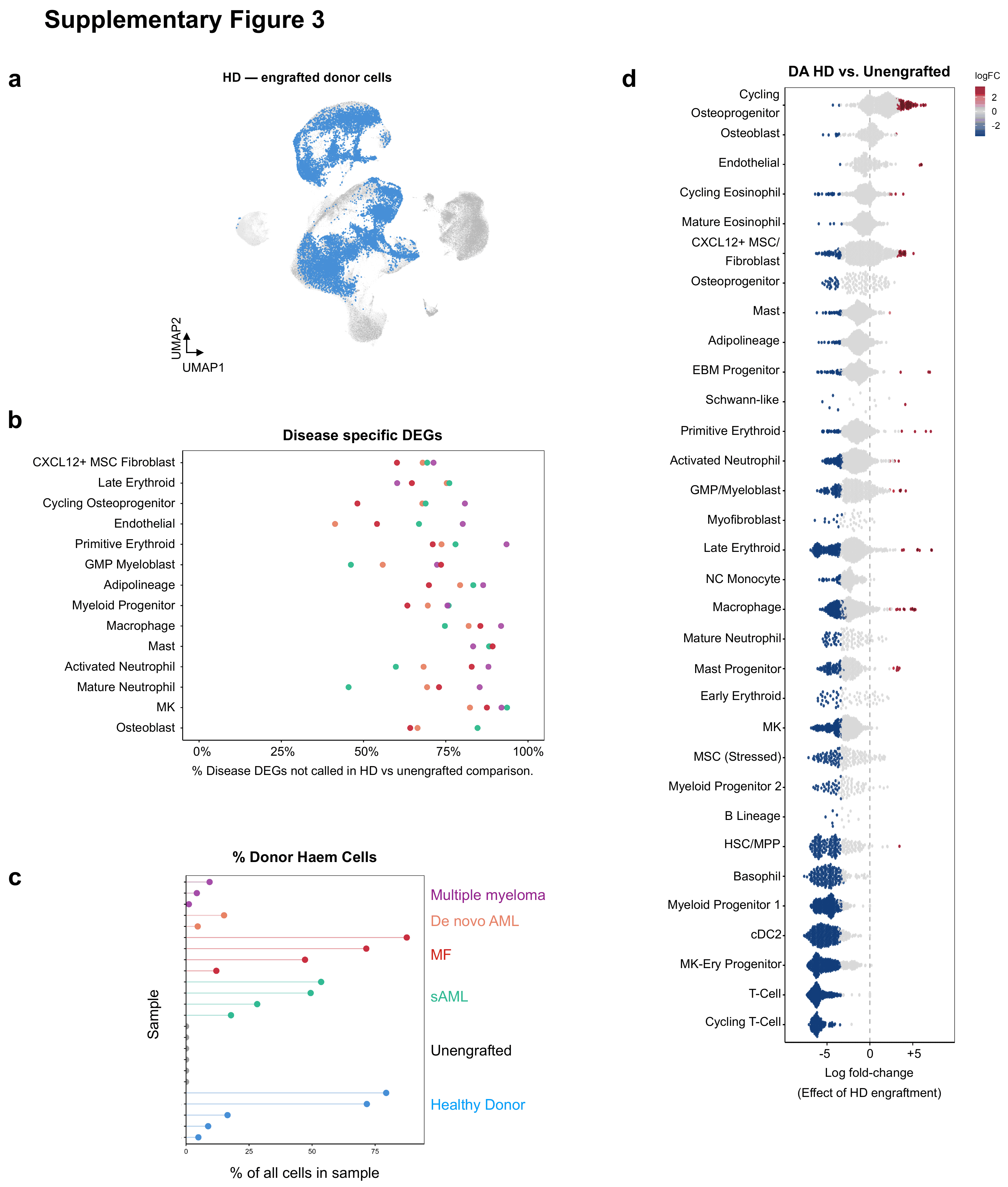
**Supplementary Figure 3. Healthy-donor engraftment responses and their distinction from disease-associated niche remodelling.**

**(a)** UMAP representation of donor-origin cells in healthy-donor (HD)-engrafted chimeroids, displayed within the integrated chimeroid atlas. Blue cells are HD derived cells overlaid over the gray of the atlas.

**(b)** Measure of overlap between differentially expressed genes (DEGs) detected in disease states vs. HD engrafted organoids. On average, 74% of DEGs were not found in HD engrafted samples (HD vs. Unengrafted).

**(c)** Plot of the % of total cells per engrafted sample marked as donor cells. Myelofibrosis (MF), secondary acute myeloid leukaemia (sAML).

**(d)** Differential abundance (DA; Milo) of hiPSC-derived niche neighbourhoods in HD chimeroids (n = 5) relative to unengrafted organoids (n = 6). Each point is one of 18,015 neighbourhoods (k = 30, d = 30, sampling proportion 0.1, Harmony embedding), grouped by majority cell type (32 rows, ordered by median). The x axis is log-fold change (logFC), signed as the effect of HD engraftment (negative = depleted in HD). Coloured points are significant (logFC scale −2 to +2, capped). Counts per neighbourhood were tested with edgeR (~condition) using spatial false discovery rate (FDR; neighbour-distance weighting). At spatial FDR < 0.1, 2,134 of 18,015 neighbourhoods (11.8%) were differentially abundant. Each row is one of the 24 samples, grouped and coloured by arm (MM, dnAML, sAML, MF, unengrafted, HD, top to bottom). The x axis is donor-derived haematopoietic cells (cell_origin = Donor AND compartment = haem) as a percentage of all cells in the sample. Ranges: HD 4.9–79.4%; sAML 12.0–87.6%; MF 17.8–53.6%; dnAML 4.6–15.1%; MM 1.1–9.4%. Unengrafted organoids contain no donor cells by definition and are plotted at zero. HD engraftment spans the range of the disease arms and are therefore used as controls.

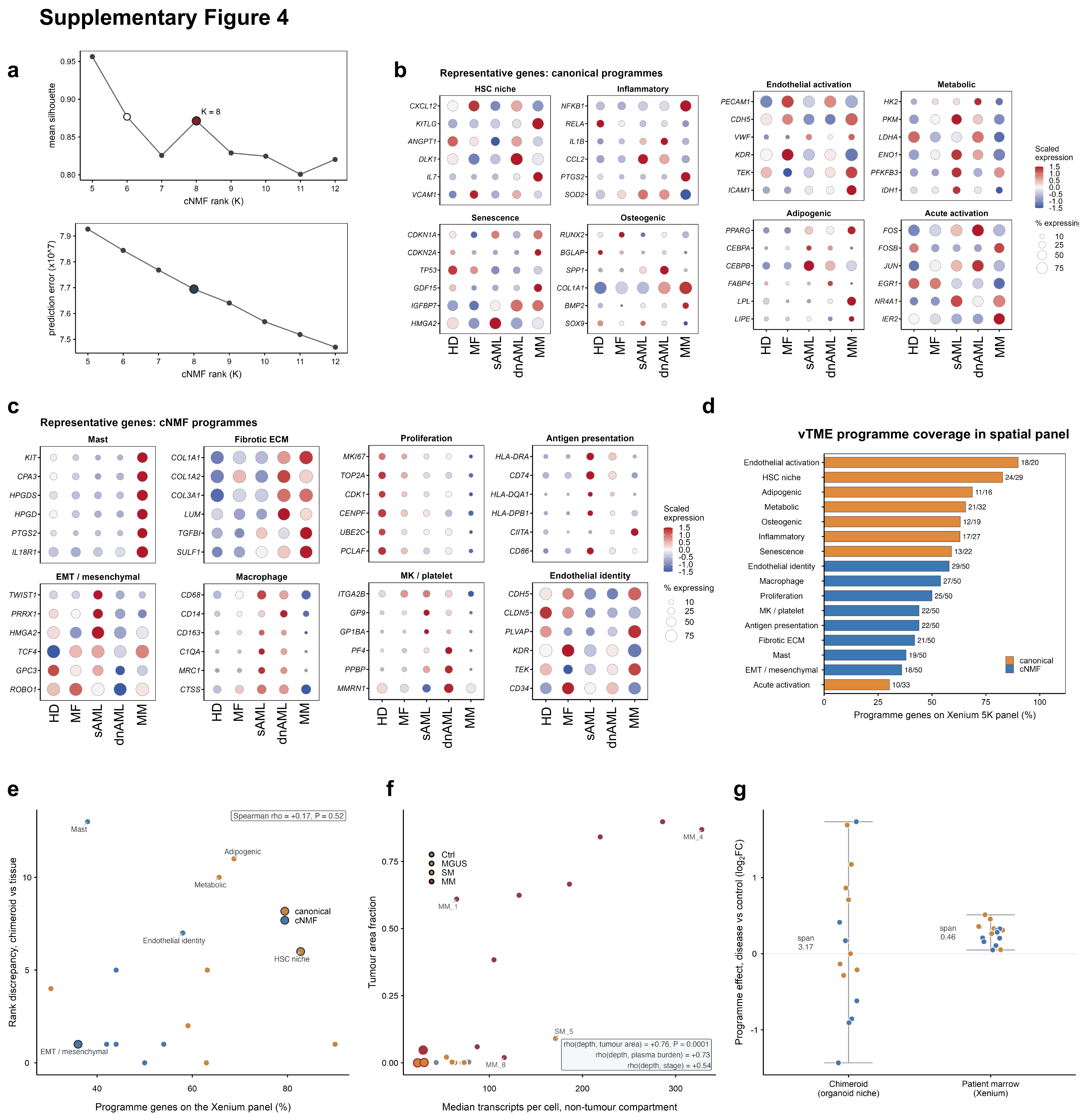

**Supplementary Figure 4. Selection and characterisation of cNMF-derived vTME programmes.** Related to figure 3.

**(a)** Disease effect of consensus non-negative matrix factorisation (cNMF) programmes across factorisation ranks K = 5–12. For each K, the disease effect of a programme is its largest absolute difference in arm-mean programme usage between any disease arm (myelofibrosis, MF; secondary AML, sAML; *de novo* acute myeloid leukaemia, dnAML; multiple myeloma, MM) and healthy-donor (HD) chimeroids; unengrafted organoids were excluded. Top, the largest per-programme effect at each K (strongest programme disease effect); bottom, the mean of the per-programme effects (mean per-programme disease effect). One point per K; dashed line, K = 8. Usage was averaged over cells within each arm (30,000 cNMF input cells). The strongest effect changed little between K = 5 and K = 8 and fell most steeply between K = 8 and K = 9 before levelling off; the mean effect declined at every step as programmes split. K = 8 was chosen based on programme resolution: cNMF stability (mean silhouette) was highest at K = 5 (0.956), K = 8 (0.871) was a local maximum lying 0.005 below K = 6 (0.877), and prediction error fell monotonically from K = 5 to K = 12. Relative to K = 6, K = 8 adds an antigen-presentation programme (HLA class II, CD74) and splits a mixed stromal programme into fibrotic extracellular matrix (ECM) and EMT/mesenchymal components; the mast programme is present at both ranks.

**(b)** Expression of six representative genes for each of the eight literature-curated canonical vTME programmes in hiPSC-derived niche cells from HD, MF, sAML, *de novo* AML (dnAML) and MM chimeroids (n = 5, 4, 4, 2 and 3; unengrafted organoids not shown). Every gene is a member of the programme’s gene set (**Table S3**). Dot fill, arm-mean expression scaled across the five arms within each gene (z-score, capped at ±1.5); dot size, percentage of cells expressing the gene. Each gene is shown in the hiPSC-derived compartment in which its mean expression is highest. Genes were selected from a representative shortlist of 10–11 set members per programme, ranked by how directly they support the programme’s name. After excluding genes detected in fewer than 5% of cells in every arm, the three highest-ranked genes were retained and the remaining three were those with the greatest variance across the 18 engrafted chimeroids. Programmes: HSC niche (*CXCL12, KITLG, ANGPT1, DLK1, IL7, VCAM1*), inflammatory (*NFKB1, RELA, IL1B, CCL2, PTGS2, SOD2*), senescence (*CDKN1A, CDKN2A, TP53, GDF15, IGFBP7, HMGA2*), osteogenic (*RUNX2, BGLAP, SPP1, COL1A1, BMP2, SOX9*), endothelial activation (*PECAM1, CDH5, VWF, KDR, TEK, ICAM1*), metabolic (*HK2, PKM, LDHA, ENO1, PFKFB3, IDH1*), adipogenic (*PPARG, CEBPA, CEBPB, FABP4, LPL, LIPE*) and acute activation (*FOS, FOSB, JUN, EGR1, NR4A1, IER2*). Mature osteoblast markers (*SP7, ALPL, IBSP*) and mature adipocyte markers (*PLIN1, LEP, CIDEC*) were detected in fewer than 5% of niche cells in every arm and are not shown. Haematopoietic stem cell (HSC).

**(c)** As in (b), for the eight cNMF programmes: mast (*KIT, CPA3, HPGDS, HPGD, PTGS2, IL18R1*), fibrotic ECM (*COL1A1, COL1A2, COL3A1, LUM, TGFBI, SULF1*), EMT/mesenchymal (*TWIST1, PRRX1, HMGA2, TCF4, GPC3, ROBO1*), macrophage (*CD68, CD14, CD163, C1QA, MRC1, CTSS*), proliferation (*MKI67, TOP2A, CDK1, CENPF, UBE2C, PCLAF*), antigen presentation (*HLA-DRA, CD74, HLA-DQA1, HLA-DPB1, CIITA, CD86*), MK/platelet (*ITGA2B, GP9, GP1BA, PF4, PPBP, MMRN1*) and endothelial identity (*CDH5, CLDN5, PLVAP, KDR, TEK, CD34*). Full loadings are in **Table S3**.

**(d)** virtual tumour microenvironment (vTME) programme representation in Xenium data. For each of the 16 vTME programmes the coverage of defining genes within the partial panel is reported (colour coded by origin: blue for cNMF derived, and orange for literature curated/canonical). cNMF derived gene sets in particular are poorly represented.

An analysis of drivers of concordance and discordance between chimeroid data and measured Xenium measures.

**(e)** Programme coverage does not explain differences in concordance. Relationship between Xenium gene-panel coverage (horizontal axis) and the absolute difference in programme ranking between chimeroid and patient tissue (vertical axis; 0, identical rank; 15, maximal difference). Gene coverage was not associated with rank concordance (Spearman ρ = 0.17, P = 0.52; using absolute gene counts, ρ = −0.10, P = 0.71). For example, the HSC-niche programme showed high coverage (83%) but differed by six ranks, whereas the poorly represented EMT/mesenchymal programme (36%) differed by only one. Thus, incomplete gene representation alone did not explain differences in programme concordance between systems.

**(f)** Transcript detection is associated with tumour burden. Relationship between median transcripts per non-tumour cell and tumour area fraction across Xenium sections (n = 21). Transcript counts correlated strongly with tumour area (Spearman ρ = 0.76, P = 0.0001) and plasma-cell burden (ρ = 0.73), but less strongly with disease stage (ρ = 0.54). Red outlines identify three sections failing quality control (MGUS_1, MGUS_2 and MM_2), resulting in the exclusion of the MGUS group. As transcript counts were measured after tumour masking, this association raises the possibility of tumour-associated ambient RNA contamination, complicating interpretation of niche programme changes. Smouldering myeloma (SM), monoclonal gammopathy of undetermined significance (MGUS).

**(g)** Patient tissue exhibits a compressed range of programme effects. Comparison of the 16 programme effects in chimeroids and patient Xenium tissue on a common log₂ scale. Chimeroid effects spanned 3.17 log₂ units (−1.43 to +1.73), compared with 0.46 (+0.05 to +0.51) in patient tissue, representing a 6.9-fold narrower range. All patient programme effects were positive, contrasting with the bidirectional changes observed in chimeroids. This reduced dynamic range limits the ability to resolve programme-specific differences in patient tissue. Together, these analyses indicate that the Xenium dataset provides a limited independent test of chimeroid-defined niche remodelling. Incomplete gene coverage does not adequately explain the discordance between systems, while tumour-burden-associated variation in transcript detection and compressed programme effects complicate biological interpretation. More definitive validation would benefit from broader transcriptomic coverage, tumour-burden-matched samples and within-section comparisons of niche states.

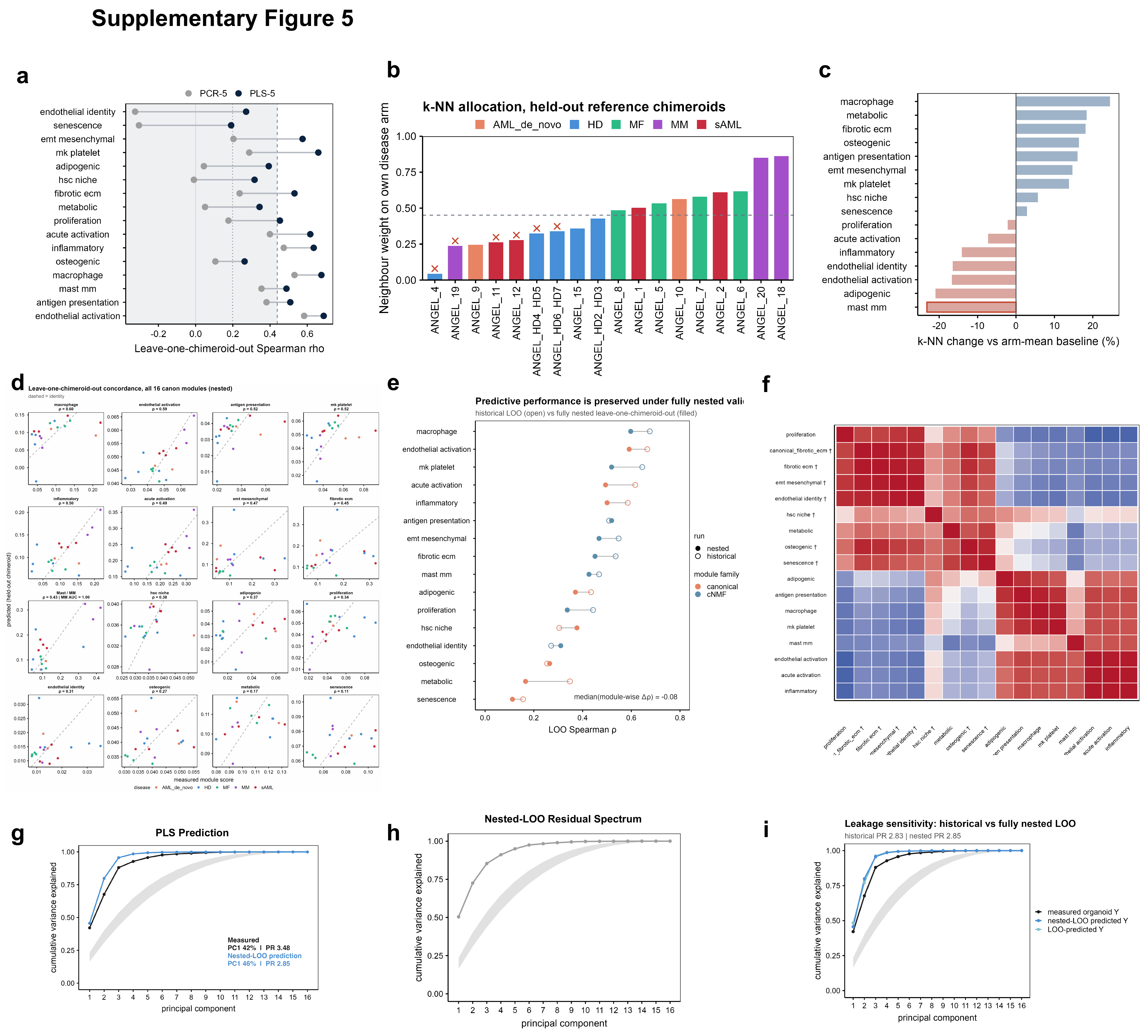

**Supplementary Figure 5. OLiMPUS methodological validation, predictive performance and sensitivity analyses.**

**(a)** Comparison of partial least squares (PLS) and principal component regression (PCR) for OLiMPUS. Leave-one-chimeroid-out (LOO) Spearman correlations between measured and predicted scores for each of the 16 virtual tumour microenvironment (vTME) programmes under rank-5 PLS (supervised) and PCR (unsupervised) mappings. Both approaches use ordinary least squares regression on five latent components, ensuring matched model complexity. Shading and reference lines indicate the distribution of median programme correlations from 200 random orthonormal rank-5 projections (median ρ = 0.199, dotted; 95th percentile ρ = 0.439, dashed). PLS outperformed PCR across all 16 programmes (median ρ = 0.498 versus 0.220; paired bootstrap across 18 chimeroids, Δ = 0.279, 95% CI 0.048–0.524). PCR performance fell within the random-projection distribution, whereas PLS exceeded its 95th percentile.

**(b)** Disease-arm allocation by an initial k-nearest-neighbour (k-NN) estimator. Each held-out chimeroid's haematopoietic cells were matched to reference chimeroids, with niche profiles blended according to neighbour weights. Bars show the proportion of total neighbour weight assigned to the held-out chimeroid's own disease arm (dashed line, mean = 0.451). In 12 of 18 chimeroids, another disease arm received greater weight. Myeloma chimeroids received only 0.237 of their neighbour weight from other myeloma samples, with substantial allocation to the sAML arm, which exhibited low mast-associated scores.

**(c)** Performance of the k-NN estimator relative to the disease-arm-mean baseline. Bars indicate percentage improvement in prediction error (positive values indicate improved performance). The estimator outperformed the baseline for 9 of 16 programmes, with the largest deterioration observed for the myeloma mast-associated programme (−23.2%, red outline). Together with the misallocation observed in (b), these results motivated exclusion of k-NN transfer from the final OLiMPUS model.

**(d)** Fully nested LOO cross-validation of all 16 vTME programmes. Each facet compares measured programme scores (x-axis; sample-level mean AUCell score across hiPSC-derived niche cells) with OLiMPUS predictions (y-axis) for 18 engrafted chimeroids. Each chimeroid was excluded from feature selection, centring and scaling, component selection and model fitting before prediction. Points are coloured by disease, with programmes ordered by Spearman correlation (ρ), indicated above each facet. Correlations ranged from 0.11 (senescence) to 0.60 (macrophage), with a median of 0.44, reflecting rank concordance rather than proximity to the identity line. Disease-arm means were positively correlated across all 16 programmes (median ρ = 0.70 across five arms), whereas within-arm concordance was limited to macrophage (ρ = 0.24), antigen presentation (ρ = 0.22) and mast (ρ = 0.19). Thus, pooled concordance predominantly reflected differences between disease arms. Eleven programmes achieved permutation P < 0.05, of which nine remained significant after Benjamini–Hochberg correction (Table S4).

**(e)** Comparison of fully nested and historical LOO concordance across 16 vTME programmes. Filled circles indicate nested Spearman correlations, as in (d), while open circles indicate historical estimates obtained using the same PLS estimator but with highly variable genes and component number selected across all 18 chimeroids before cross-validation. Programmes are ordered by nested concordance and coloured by family (canonical, orange; consensus non-negative matrix factorisation [cNMF], blue). Nesting reduced median concordance from 0.49 to 0.44 (median programme-wise change, −0.08), with lower estimates for 12 of 16 programmes. The largest reductions occurred for metabolic (−0.18), megakaryocyte/platelet (−0.13) and acute activation (−0.12), while four programmes showed modest increases. Overall, the principal pattern of predictive performance was retained after removing preprocessing leakage.

**(f)** Correlation structure of OLiMPUS-imputed programme scores across patients in the Zavidij multiple myeloma (MM) cohort. The heatmap shows pairwise Pearson correlations, with programmes ordered by Ward hierarchical clustering (ward.D2) using 1 − r as the dissimilarity measure. Two broadly anticorrelated groups were observed, separating stromal, matrix and proliferation programmes from adipogenic, antigen-presentation, macrophage, megakaryocyte/platelet, mast, endothelial-activation, acute-activation and inflammatory programmes. Mast-associated scores correlated positively with inflammatory, acute-activation and endothelial-activation programmes. Because all predictions are linear functions of the same five PLS components, correlations between programmes are expected and should not be interpreted as independent biological observations. Programmes with R²_global ≤ 0 are marked † (Fig. 4c).

**(g)** Dimensionality of measured and predicted vTME programmes. Curves show cumulative variance explained by successive principal components of the measured (black) and nested-LOO predicted (blue) programme-score matrices (18 chimeroids × 16 programmes), calculated from their respective programme–programme correlation matrices. The grey envelope represents the 2.5th–97.5th percentiles from 10,000 permutations independently shuffling each programme across chimeroids, preserving marginal distributions while disrupting cross-programme covariance. Effective dimensionality was quantified using the participation ratio (PR = (Σλ)²/Σλ²), ranging from 1 to 16. The first principal component explained 42% of measured variance (PR = 3.48) and 46% of predicted variance (PR = 2.85), indicating that prediction modestly concentrated the covariance structure while retaining multiple contributing dimensions.

**(h)** Dimensionality of variation not captured by OLiMPUS. Cumulative variance explained was calculated from the nested-LOO residual matrix (measured − predicted; 18 chimeroids × 16 programmes) using the procedure in (g). Residuals retained structured covariance (PR = 3.08), with greater concentration of variance in leading components than the measured-score permutation reference reproduced from (g). The reference envelope was not recalculated from residuals, and participation ratios are not additive; residual PR therefore does not represent a proportion of measured vTME dimensionality.

**(i)** Sensitivity of predicted dimensionality to preprocessing leakage. Cumulative variance spectra are shown for measured programmes (black), nested-LOO predictions (blue) and historical LOO predictions (light blue), alongside the permutation envelope from (g). Historical predictions had a PR of 2.83, compared with 2.85 under nested LOO. The near-identical spectra indicate that the modest concentration of predicted programme covariance was not driven by preprocessing leakage in the historical cross-validation procedure.

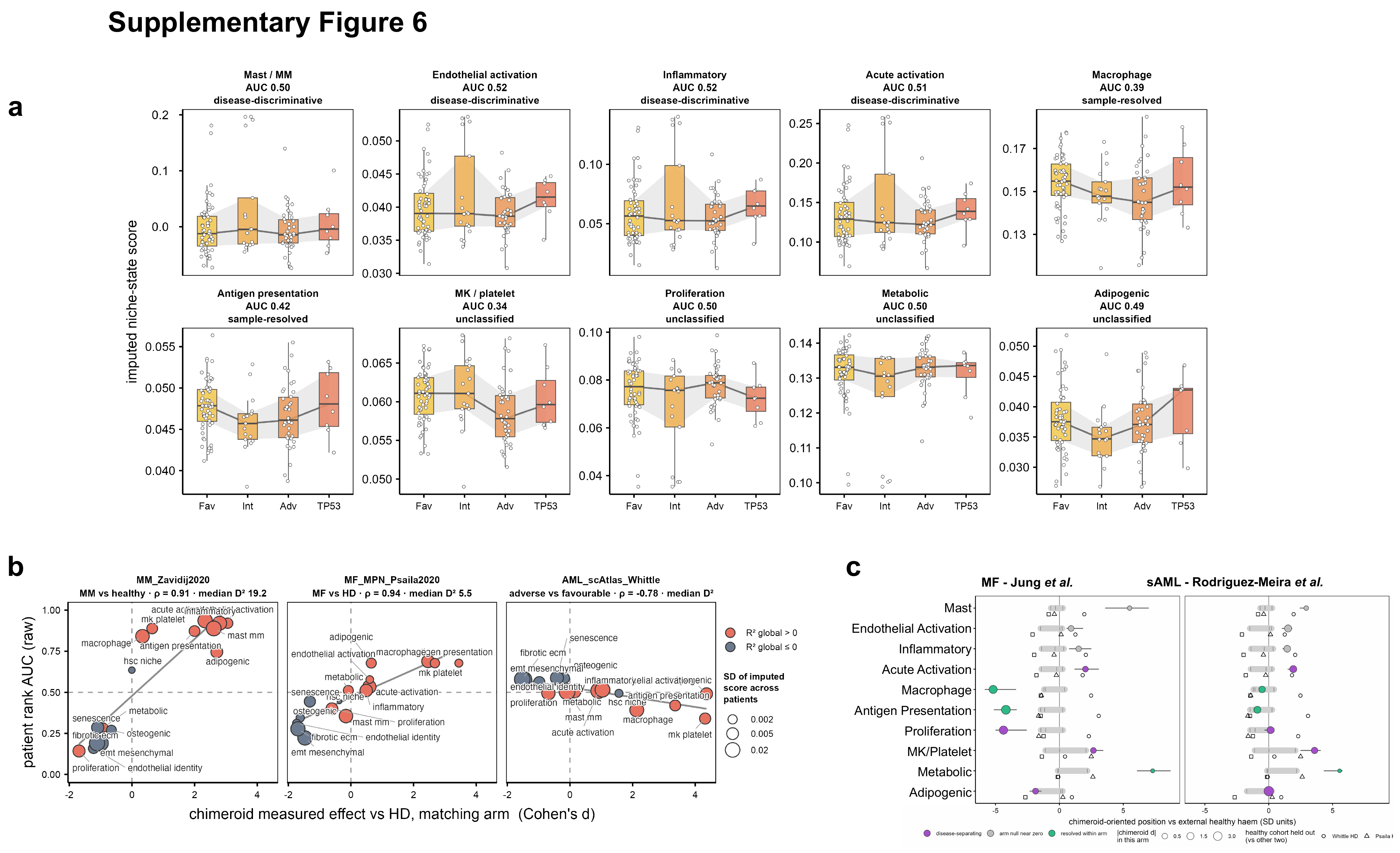
**Supplementary Figure 6. Supplementary data for external cohort projections.**

**(a)** OLiMPUS-imputed programme scores across European LeukemiaNet (ELN) risk strata in the Whittle *et al.* *de novo* acute myeloid leukaemia (AML) cohort. The ten programmes with R²_global > 0 are shown across favourable (Fav), intermediate (Int), non-*TP53*adverse (Adv) and *TP53*-mutant (TP53) disease, excluding healthy donors (n = 46) and patients with unclassified AML. Boxes indicate the median and interquartile range (IQR), with whiskers extending to 1.5 × IQR, and points representing individual patients. The grey line and ribbon show the median and IQR for each stratum (quartiles rather than a confidence interval). Axes are scaled separately for each programme, and absolute scores should not be compared between cohorts. Facet titles report the rank area under the curve (AUC) for adverse disease (non-*TP53* adverse and *TP53*-mutant; n = 46) against favourable disease (n = 56), while subtitles indicate each programme's validation class from the frozen **Fig. 4c** landscape. AUCs ranged from 0.34 for megakaryocyte (MK)/platelet to 0.52 for endothelial activation and inflammatory, providing little evidence of separation between favourable and adverse disease. Notably, the three programmes with the largest measured *de novo* AML chimeroid effects all had AUCs below 0.5: MK/platelet (Cohen's d = 4.32; AUC = 0.34), antigen presentation (d = 3.36; AUC = 0.42) and macrophage (d = 2.13; AUC = 0.39). Thus, programmes strongly altered in the *de novo* AML chimeroid arm did not show corresponding separation of ELN risk groups in this patient cohort.

**(b)** Relationship between measured chimeroid disease effects and patient-level separation. Each point represents one of the 16 programmes, with the x-axis showing Cohen's d for the measured chimeroid score in the corresponding disease arm relative to healthy donors (HD; pooled within-arm SD), and the y-axis showing the raw, unoriented rank AUC for the internal patient contrast in each cohort. Chimeroid comparisons used multiple myeloma (MM, n = 3), myelofibrosis (MF, n = 4) or *de novo* AML (n = 2) against HD (n = 5). Patient contrasts were Zavidij MM (n = 7) versus healthy (n = 9), Psaila MF (n = 15) versus HD (n = 6), and Whittle ELN adverse (n = 46) versus favourable (n = 56). Points are coloured according to whether R²_global was positive (red) or non-positive (grey-blue) in **Fig. 4c**, and scaled by the standard deviation of the imputed score across patients, with smaller points indicating limited variation available for patient separation. The grey line shows a least-squares fit for visual reference, while dashed lines mark d = 0 and AUC = 0.5. Raw AUC was retained rather than orienting it by the sign of d, which would impose part of the expected relationship on the analysis.

Across programmes, measured chimeroid effects were positively associated with patient rank separation in Zavidij MM (Spearman ρ = +0.906, P = 0.0435) and Psaila MF (ρ = +0.941, P = 0.0139), but negatively associated in Whittle AML (ρ = −0.779, P = 0.171). P values were obtained from two-sided permutations of patient labels within each cohort, with all 16 AUCs recalculated jointly after each relabelling to preserve their correlation structure in the null distribution. Permutations were enumerated exactly for Zavidij (11,440 assignments) and Psaila (54,264 assignments), and sampled by Monte Carlo for Whittle (200,000 permutations). Restricting the analysis to programmes with |d| > 1 retained positive correlations in Zavidij (ρ = +0.854; n = 11, P = 0.101) and Psaila (ρ = +0.755; n = 8, P = 0.239), although neither remained statistically significant.

Facet titles also report the median Mahalanobis distance (D²) between each cohort's patients and the training chimeroids in the five-component PLS score space (Zavidij, 19.2; Psaila, 5.5; Whittle, 10.5). These values describe distance from the training distribution, rather than providing a binary assessment of model support. Importantly, this analysis does not constitute independent validation of the chimeroid reference, since both Cohen's d and the PLS model were derived from the same measured chimeroid scores; only the patient data are independent. The results therefore indicate that the disease-arm structure of the reference is reflected in patient rank separation for MM and MF, without establishing an independently validated disease signature. The Whittle comparison is further limited by the absence of a directly matched chimeroid contrast: its x-axis uses the *de novo* AML arm (n = 2), whereas its patient contrast compares adverse with favourable AML.

**(c)** Descriptive projection of the Jung et al. MF (n = 19) and Rodriguez-Meira et al*.* sAML (n = 11) cohorts, neither of which contains an internal healthy comparator. Programme scores were first standardised using the median and standard deviation of healthy donors pooled across the three external cohorts containing healthy samples (Zavidij, n = 9; Psaila, n = 6; Whittle, n = 46). Each standardised score was then multiplied by the sign of the measured chimeroid disease-arm difference relative to HD (MF for Jung; sAML for Rodriguez-Meira). Positive values therefore lie in the direction predicted by the measured chimeroid phenotype, zero represents the pooled external healthy centre, and negative values lie in the opposite direction. Points show cohort medians with IQR whiskers. The grey bar spans the medians of the three individual healthy-donor cohorts, indicated by ticks, and provides a measure of the variation between external healthy references. As these between-cohort offsets exceeded within-cohort disease effects several-fold, programmes falling inside the grey bar cannot be referenced externally. Position outside the bar is likewise not evidence of concordance (see controls below): the bar is the range of three cohort medians, not a prediction interval for a further healthy cohort. The pooled reference is also dominated by Whittle (46 of 61 donors), whose healthy donors lay further from the training chimeroids than its AML patients did (median D² 18.7 versus 8.9).

Programme colours indicate their **Fig. 4c** validation class according to R²_arm: resolved within arm (R²_arm > 0.10; green: macrophage, antigen presentation and metabolic), disease-separating (R²_arm < −0.10; purple: acute activation, MK/platelet, proliferation and adipogenic), or arm null (R²_arm near zero; grey: mast, endothelial activation and inflammatory). Point size represents the magnitude of the measured chimeroid disease effect (|d|) in the corresponding arm. A dagger (†) identifies an arbitrary orientation where the measured chimeroid difference was below 0.005 (adipogenic in MF). Colour does not indicate agreement with the measured disease effect.

In the Jung MF cohort, six programmes lay on the predicted side of the external healthy reference and outside its spread: metabolic (+7.30 SD), mast (+5.50), proliferation (+2.66), acute activation (+2.04), inflammatory (+1.51) and endothelial activation (+0.92). Four lay on the opposite side: macrophage (−5.19), MK/platelet (−4.38), antigen presentation (−4.19) and adipogenic† (−1.87). A similar pattern was observed in Rodriguez-Meira sAML, where metabolic (+5.55), proliferation (+3.59), mast (+2.94), acute activation (+1.92), endothelial activation (+1.52) and inflammatory (+1.45) lay on the predicted side and outside the healthy spread. The remaining programmes fell within the healthy reference range: macrophage (−0.52), antigen presentation (−0.89), MK/platelet (+0.14) and adipogenic (+0.01). Before orientation, the displacement profiles of the two cohorts were strongly correlated across the ten programmes (Spearman ρ = 0.84), and the orientation signs were identical for the MF and sAML arms, so the similarity between cohorts is not disease-specific.

Several features suggest that these displacements reflect cohort-level offsets rather than disease-specific concordance. The metabolic programme, enriched for housekeeping genes and used here as a control, showed the largest displacement in both cohorts. The mast programme, which is associated with MM in the chimeroid reference, was also strongly displaced in MF and sAML despite small measured effects in those arms (|d| = 0.16 and 0.17). Moreover, the orientation sign derived from the median difference was opposite to the mean-based Cohen's d in both arms (−0.16 and −0.17), making its apparent placement on the predicted side uninterpretable. Conversely, macrophage was the programme most strongly resolved within disease arms in the chimeroids and the highest-ranking programme in Psaila MF (AUC = 0.69), with a large measured MF effect (d = 2.46). Yet in Jung MF it lay on the opposite side of the healthy reference (−5.19), alongside MK/platelet and antigen presentation, the other two strongest programmes in Psaila. In Rodriguez-Meira sAML, macrophage instead fell within the healthy reference spread. Three control analyses support this reading. First, when each healthy-donor cohort was held out and referenced to the other two, healthy donors met the same positional criterion as the disease cohorts: 7, 3 and 0 of ten programmes lay on the “predicted” side and outside the healthy spread for Whittle, Psaila and Zavidij healthy donors, respectively, compared with 6 each for Jung MF and Rodriguez-Meira sAML. Displacements were nonetheless larger in Jung (up to 7.3 SD) than in any held-out healthy cohort (up to 3.1 SD). Second, in cohorts with internal healthy donors, external referencing did not reproduce the internally referenced result: in Zavidij MM, all ten programmes lay on the predicted side relative to the cohort’s own healthy donors, but only two of ten relative to external healthy donors. Third, Jung MF was displaced from Psaila MF by 4–9 healthy-donor SD on eight of ten programmes, in a pattern opposite to Psaila’s own MF effect (ρ = −0.95), consistent with differences in cell selection between the two cohorts.

Taken together, absolute programme scores cannot be compared between cohorts without matched healthy controls. These projections neither confirm nor refute the measured chimeroid phenotype, and inference for MF rests on the within-cohort contrast in (H). Open symbols show each healthy-donor cohort (circle, Whittle; triangle, Psaila; square, Zavidij) held out and standardised to the other two, with the same orientation.

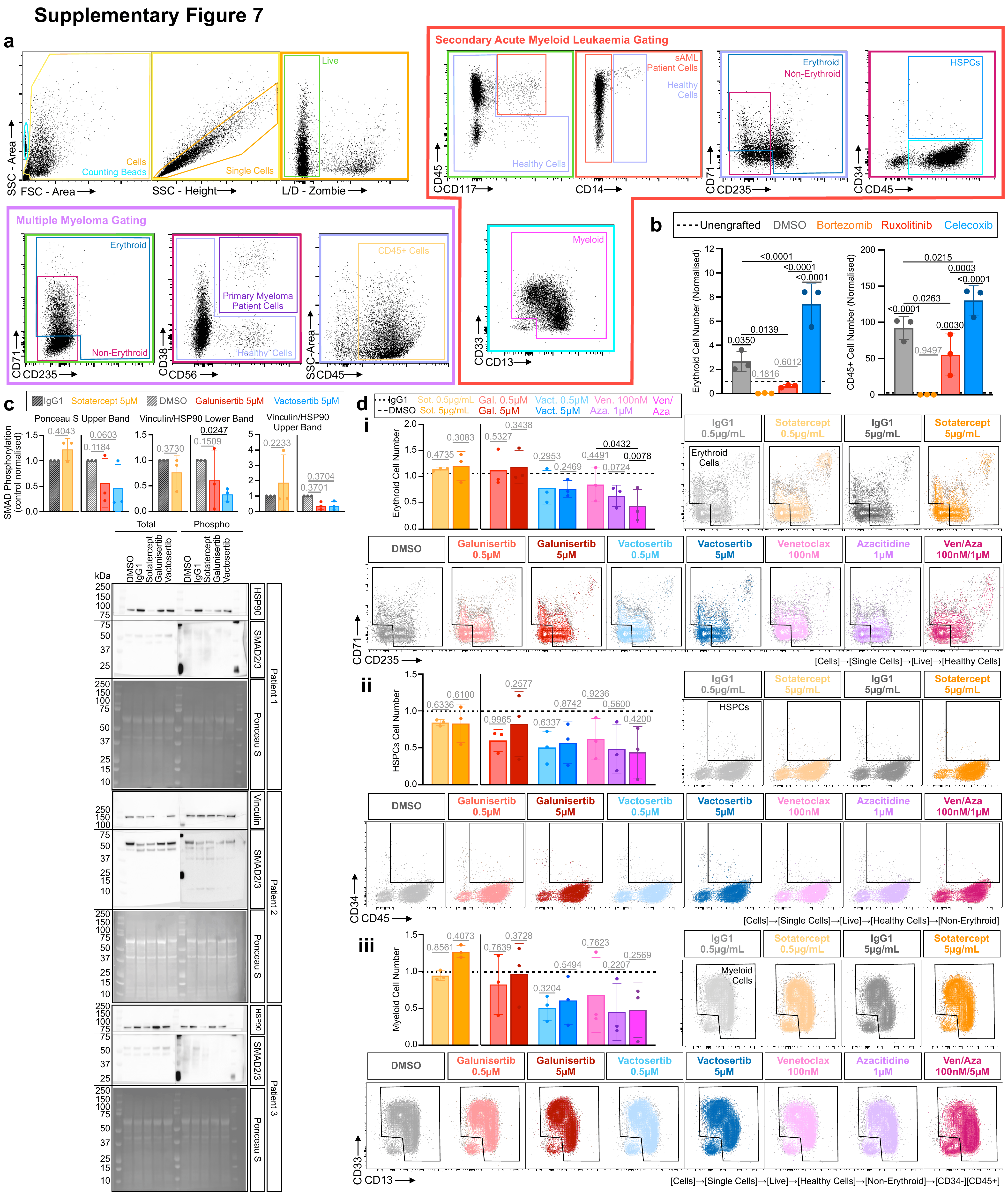
**Supplementary Figure 7. Supplementary flow cytometry and western blot data and information.**

**(a)** Representative flow cytometry plots depicting the gating strategy for both multiple myeloma (MM, boxed in purple) and secondary acute myeloid leukaemia (sAML, boxed in red). The strategy should be read from left to right. The first section shows the selection of living single cells. The MM box shows the selection of erythroid (CD235+, CD71+), non-erythroid (CD235-), primary myeloma patient (non-erythroid, CD56+, CD38+), healthy (non-primary myeloma patient), and CD45+ cells (healthy cells, CD45+). The sAML box shows the selection of sAML patient (CD117+, CD45+, CD14-), healthy (non-sAML patient), erythroid (CD235+, CD71+), non-erythroid (CD235-), HSPCs (non-erythroid, CD34+, CD45+), and myeloid cells (non-erythroid, CD34-, CD45+, CD13+ and/or CD33+). Side scatter (SSC), forwards scatter (FSC), live/dead (L/D).

**(b)** Quantitative plots of non-malignant haematopoietic populations following treatment with DMSO, bortezomib (5 nM), ruxolitinib (100 nM), celecoxib (20 µM). Unengrafted condition has n = 1, remaining conditions have n = 3 biological replicates. Absolute population counts (erythroid or CD45+) were calculated according to the methods section, subsequently normalized to healthy, unengrafted controls and plotted on the y-axis of relevant bar plot. Dashed lines show unengrafted baseline. Celecoxib shows a significant increase in both erythroid (+7 ± 2-fold, P < 0.0001) and CD45+ (+130 ± 20-fold, P < 0.0001) cell numbers compared to the unengrafted control. It also outperforms DMSO (erythroid: 2.7 ± 0.8 normalised cell number, P < 0.0001; CD45+: 90 ± 16 normalised cell number, P = 0.0215) and ruxolitinib (erythroid: 0.6 ± 0.1 normalised cell number, P < 0.0001; CD45+: 60 ± 30 normalised cell number, P = 0.0003). Ruxolitinib shows significant CD45+ expansion relative to unengrafted (P = 0.0030) but does not affect the erythroid population (P = 0.6012). Unlike celecoxib, ruxolitinib underperforms compared to DMSO in both healthy populations (erythroid: P = 0.0139; CD45+: P = 0.0263). Statistical analysis by one-way ANOVA with uncorrected Fisher’s LSD comparisons. Error bars and ranges indicate standard deviation. Significant P values shown in black, unsignificant in grey. P values centred on a single bar plot show that bar’s comparison to unengrafted control. Graphs were generated using FlowJo v10.10.0 and Prism v11.1.0.

**(c)** Total western blots of samples treated with DMSO, IgG1, sotatercept, galunisertib and vactosertib from a total of 3 patients. Bands used for total SMAD2/3 are on the left and p-SMAD2/3 Ser465/467on the right. HSP90, Vinculin or Ponceau S were used as loading control. Graphs show expression levels of p-SMAD2/3 compared to total-SMAD2/3 and subsequent comparison to IgG1 or DMSO control for left: upper SMAD2/3 and p-SMAD2/3 bands normalized to Ponceu S (sotatercept 1.22 of IgG1, P = 0.4043, galunisertib 0.56 of DMSO, P = 0.1184 and vactosertib 0.46 of DMSO, P = 0.1184), center: lower SMAD2/3 and p-SMAD2/3 bands normalized to Vinculin or HSP90 (sotatercept 0.76 of IgG1, P = 0.3730, galunisertib 0.61 of DMSO, P = 0.1509 and vactosertib 0.33 of DMSO, P = 0.0247), right: upper SMAD2/3 and p-SMAD2/3 bands normalized to Vinculin or HSP90 (sotatercept 1.88 of IgG1, P = 0.2233, galunisertib 0.36 of DMSO, P = 0.3701 and vactosertib 0.37 of DMSO, P = 0.3704).

**(d)** Compartment-resolved assessment of treatment responses in sAML-engrafted chimeroids. Representative flow cytometry plots and corresponding quantification show (i) erythroid, (ii) HSPC, and (iii) myeloid absolute normalised cell numbers following treatment with sotatercept, (low: 0.5 µg/mL, or high: 5 µg/mL), galunisertib (low: 0.5 µM, or high: 5 µM), vactosertib (low: 0.5 µM, or high: 5 µM), venetoclax monotherapy (100 nM), azacitidine monotherapy (1 µM), or venetoclax-azacitidine combination therapy (100 nM/1 µM). Absolute counts are calculated according to the methods section, subsequently normalised to match DMSO or IgG1 (5 µg/mL) controls, and plotted on the y-axis of relevant bar plots. All conditions have n = 3 biological replicates. The only significant adverse effects by the aforementioned drugs are in the erythroid compartment following azacitidine monotherapy (0.6 ± 0.2 normalised cell number, -1.573-fold change, P = 0.0432) and venetoclax-azacitidine combination therapy (0.4 ± 0.3 normalised cell number, -2.289-fold change, P = 0.0078. The remaining drugs have no significant effect across the erythroid, HSPC, and myeloid compartments. The resulting erythroid absolute normalised cell number values are: sotatercept low = 1.14 ± 0.03 normalised cell number, sotatercept high = 1.2 ± 0.3 normalised cell number, galunisertib low = 1.1 ± -0.4 normalised cell number, galunisertib high = 1.2 ± 0.3 normalised cell number, vactosertib low = 0.8 ± 0.3 normalised cell number, vactosertib high = 0.8 ± 0.2 normalised cell number, and venetoclax monotherapy = 0.9 ± 0.3 normalised cell number. The HSPC compartment: sotatercept low = 0.84 ± 0.04 normalised cell number, sotatercept high = 0.8 ± 0.3 normalised cell number, galunisertib low = 1.0 ± 0.2 normalised cell number, galunisertib high = 1.4 ± 0.7 normalised cell number, vactosertib low = 0.8 ± 0.4 normalised cell number, vactosertib high = 0.9 ± 0.5 normalised cell number, venetoclax = 1.0 ± 0.5 normalised cell number, azacitidine = 0.8 ± 0.6 normalised cell number, and venetoclax-azacitidine = 0.7 ± 0.6 normalised cell number. Finally, for the myeloid compartment: sotatercept low = 0.94 ± 0.06 normalised cell number, sotatercept high = 1.27 ± 0.08 normalised cell number, galunisertib low = 1.1 ± 0.5 normalised cell number, galunisertib high = 1.3 ± 0.5 normalised cell number, vactosertib low = 0.7 ± 0.2 normalised cell number, vactosertib high = 0.8 ± 0.4 normalised cell number, venetoclax = 0.9 ± 0.7 normalised cell number, azacitidine = 0.6 ± 0.5 normalised cell number, venetoclax-azacitidine = 0.6 ± 0.5 normalised cell number. Statistical analysis by one-way ANOVA with uncorrected Fisher’s LSD comparisons in Prism V11.1.0. Error bars and ranges indicate standard deviation. Significant P values shown in black, unsignificant in grey. P values centred on a single bar plot show that condition’s comparison to relevant controls. Graphs were generated using FlowJo v10.10.0 and Prism v11.1.0.

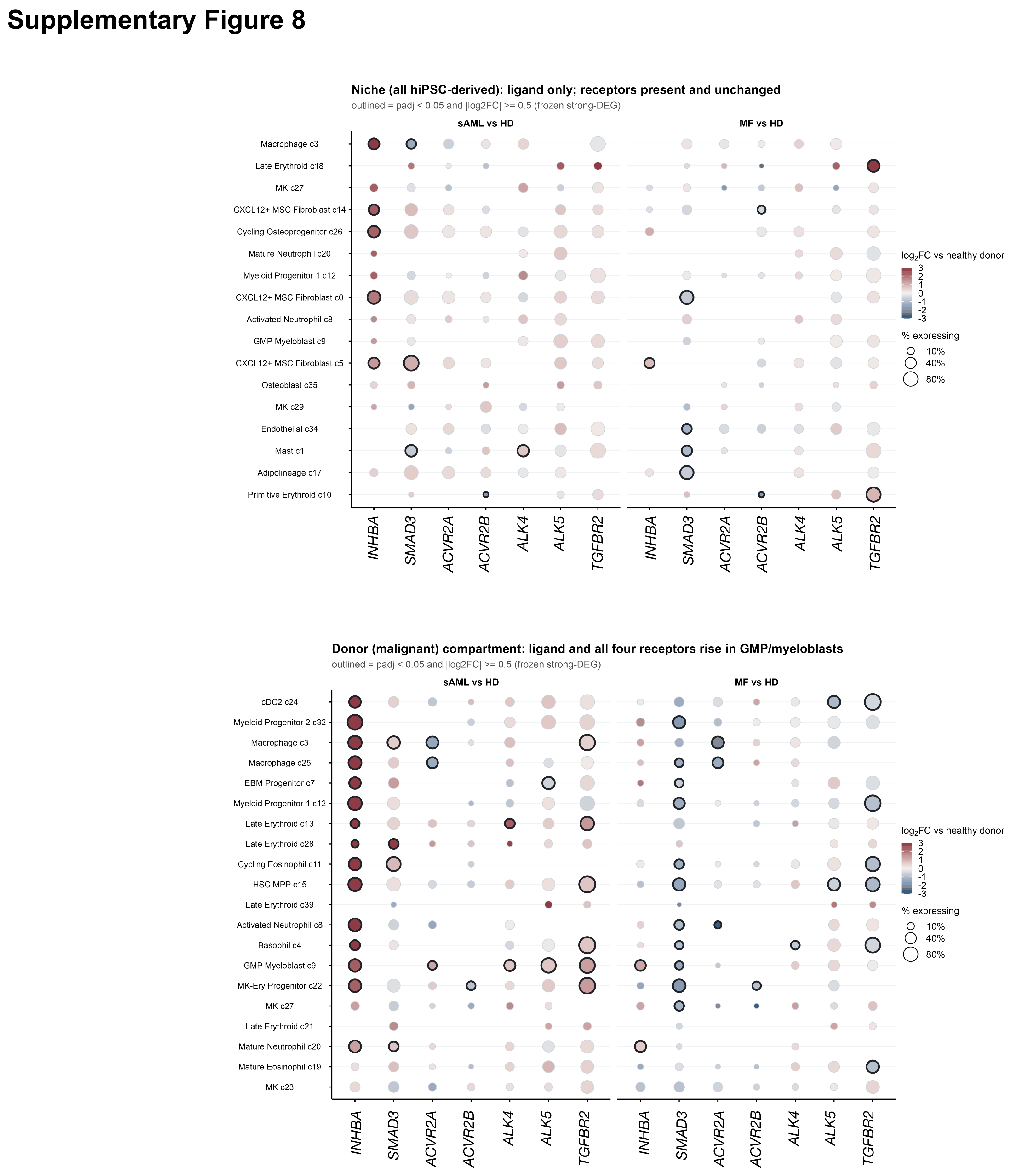

**Supplementary Figure 8. The activin/TGF-β axis is receptor-complete in secondary AML myeloblasts and ligand-only in the niche.** Related to Figure 6.

Expression of the activin/TGF-β ligand INHBA, the signal transducer SMAD3, and the type II (ACVR2A, ACVR2B, TGFBR2) and type I (ACVR1B/ALK4, TGFBR1/ALK5) receptors, tested within each annotated cell cluster against healthy-donor chimeroids. Donor-derived (malignant) compartment, 20 clusters (lower heatmap) and hiPSC-derived niche, 17 clusters (upper heatmap), comprising both stromal and immune populations. In both panels, facets show secondary AML (left) and myelofibrosis (right), each versus healthy donors. Point colour is log₂ fold change, capped at ±3 for display only; point size is the percentage of cells in the disease arm with a detected count; a black outline marks changes meeting the pre-specified strong-DEG threshold (Wilcoxon rank-sum, Benjamini–Hochberg adjusted P < 0.05 and |log₂FC| ≥ 0.5). Blank positions are gene–cluster combinations with too few cells to test. Clusters are ordered by their maximum secondary-AML effect.

In the donor compartment, secondary AML produced 29 threshold-passing increases across 15 clusters. GMP/myeloblasts are the only cluster in either compartment carrying the full receptor complement — TGFBR2 +1.33 (adjusted P = 3.4×10⁻⁵⁷, 75% of cells), ACVR2A +1.20 (5.6×10⁻⁵, 13%), ACVR1B/ALK4 +0.76 (1.7×10⁻¹³, 31%) and TGFBR1/ALK5 +0.67 (5.6×10⁻²⁸, 68%) — alongside INHBA +2.42 (7.5×10⁻⁴²). TGFBR2 additionally rises in five further donor clusters (MK–erythroid progenitor +1.40, late erythroid +1.46, HSC/MPP +0.71, basophil +0.70, macrophage +0.51).

In the niche, secondary AML produced 7 threshold-passing increases across 6 clusters, of which only one is a receptor (ACVR1B in mast cells, +0.69, adjusted P = 5.5×10⁻³). INHBA rose in CXCL12⁺ MSC/fibroblast clusters (+2.40, +1.83, +1.45), cycling osteoprogenitors (+2.38) and macrophages (+4.25). ACVR2A, TGFBR1 and TGFBR2 met the threshold in no niche cluster in either disease arm. Myelofibrosis shows the opposing pattern: SMAD3 is lost across the donor compartment in 11 of 20 clusters (to −1.81), while ACVR2A loss is restricted to myeloid populations (activated neutrophils −3.33, macrophages −2.04 and −1.34) rather than being general. Cluster-level testing is required rather than preferred here: in pseudobulk the ACVR2A increase in myeloblasts and its decrease in macrophages cancel to −0.21 (not significant), and TGFBR2’s six cluster-level increases average to +0.34, below the effect-size floor.
