## Supplementary figures and images for "Organoid-learned inference of microenvironment states reveals niche-directed therapeutic vulnerabilities"

### Supplemental Figure 1

#### Supplementary Figure 1

**a**

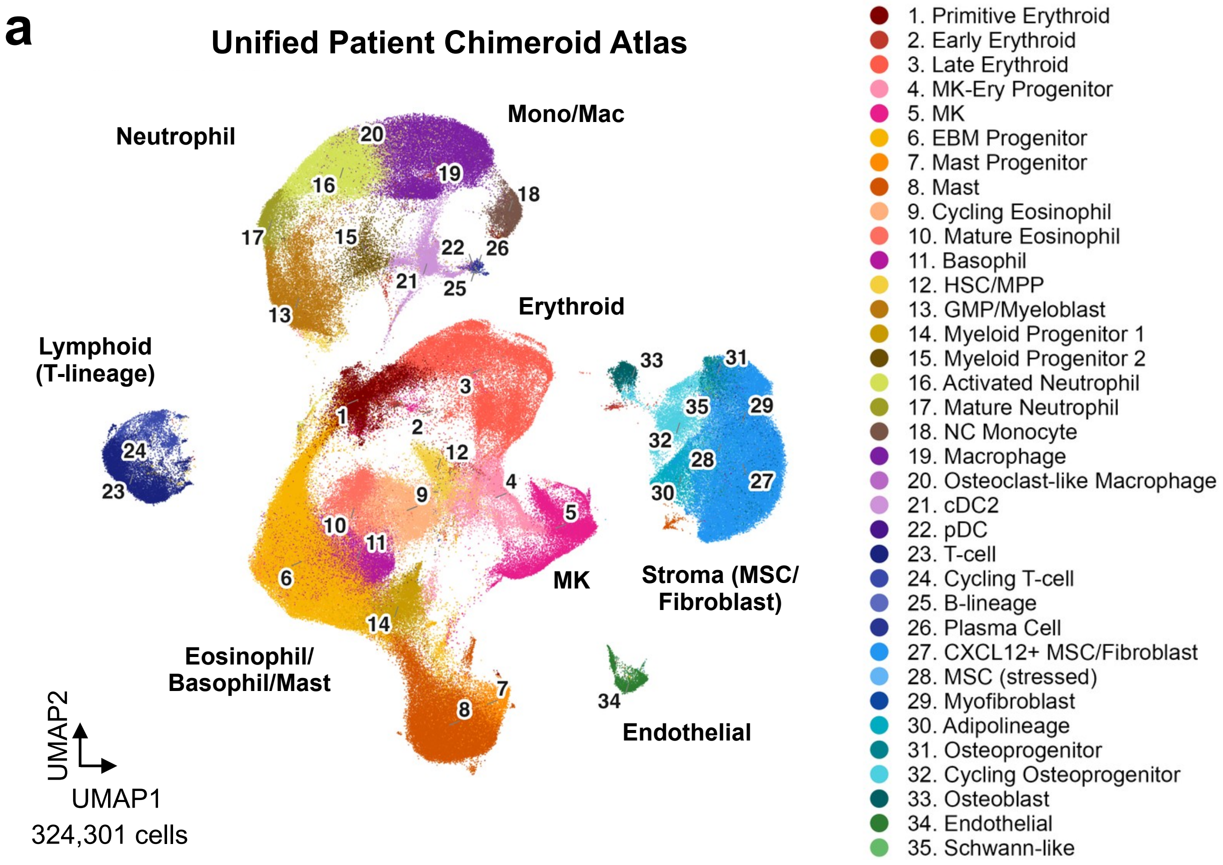


**b**

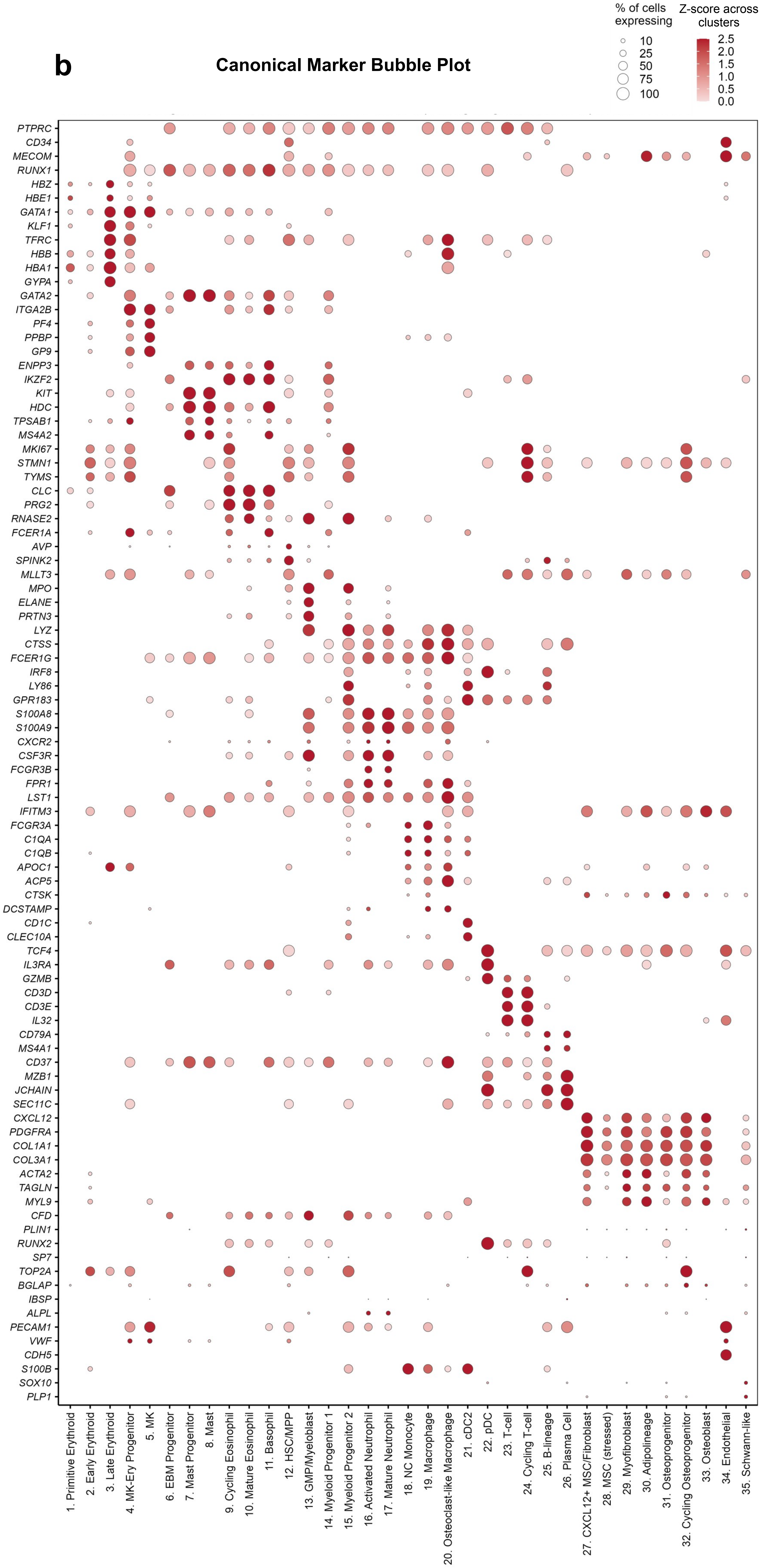


**c**

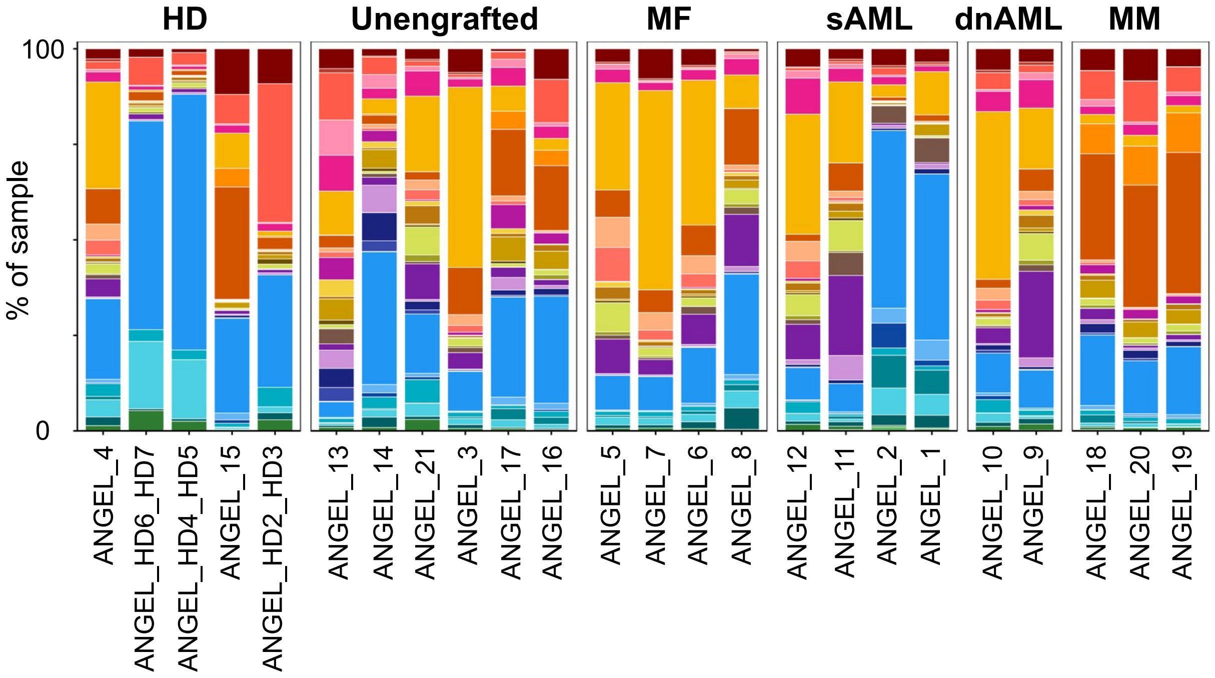


**d**

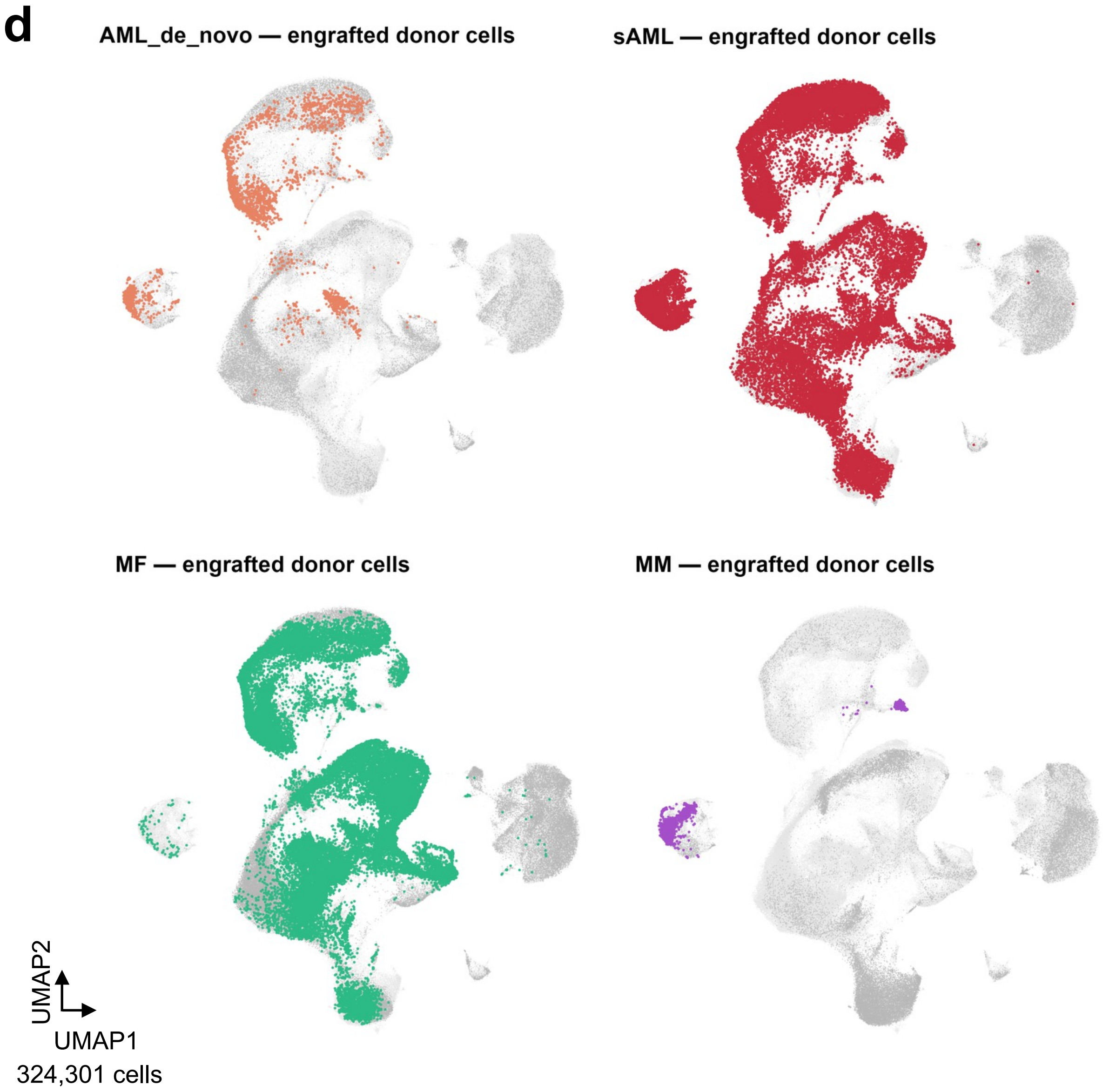

### Supplemental Figure 2

#### Supplementary Figure 2

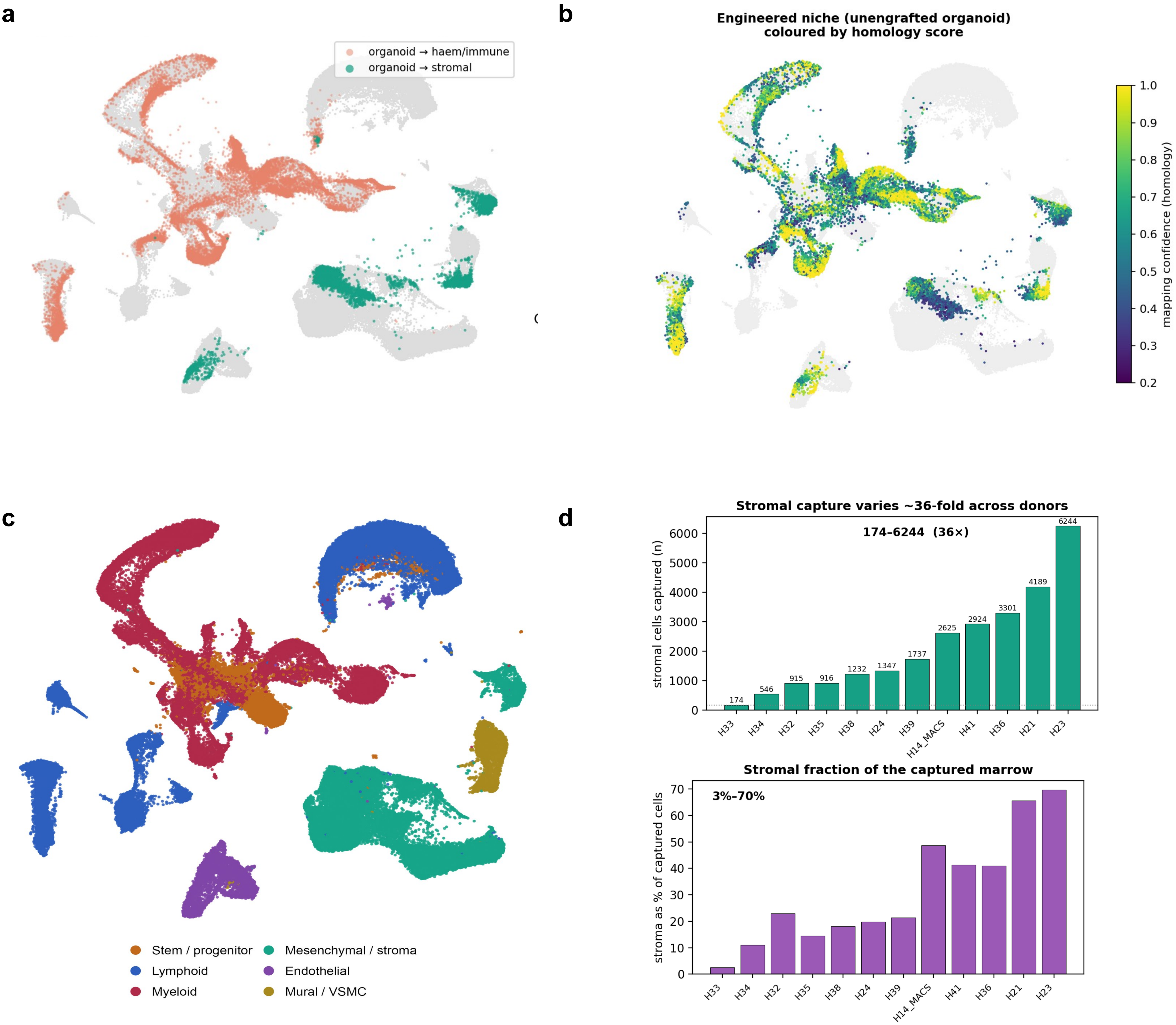

### Supplemental Figure 3

#### Supplementary Figure 3

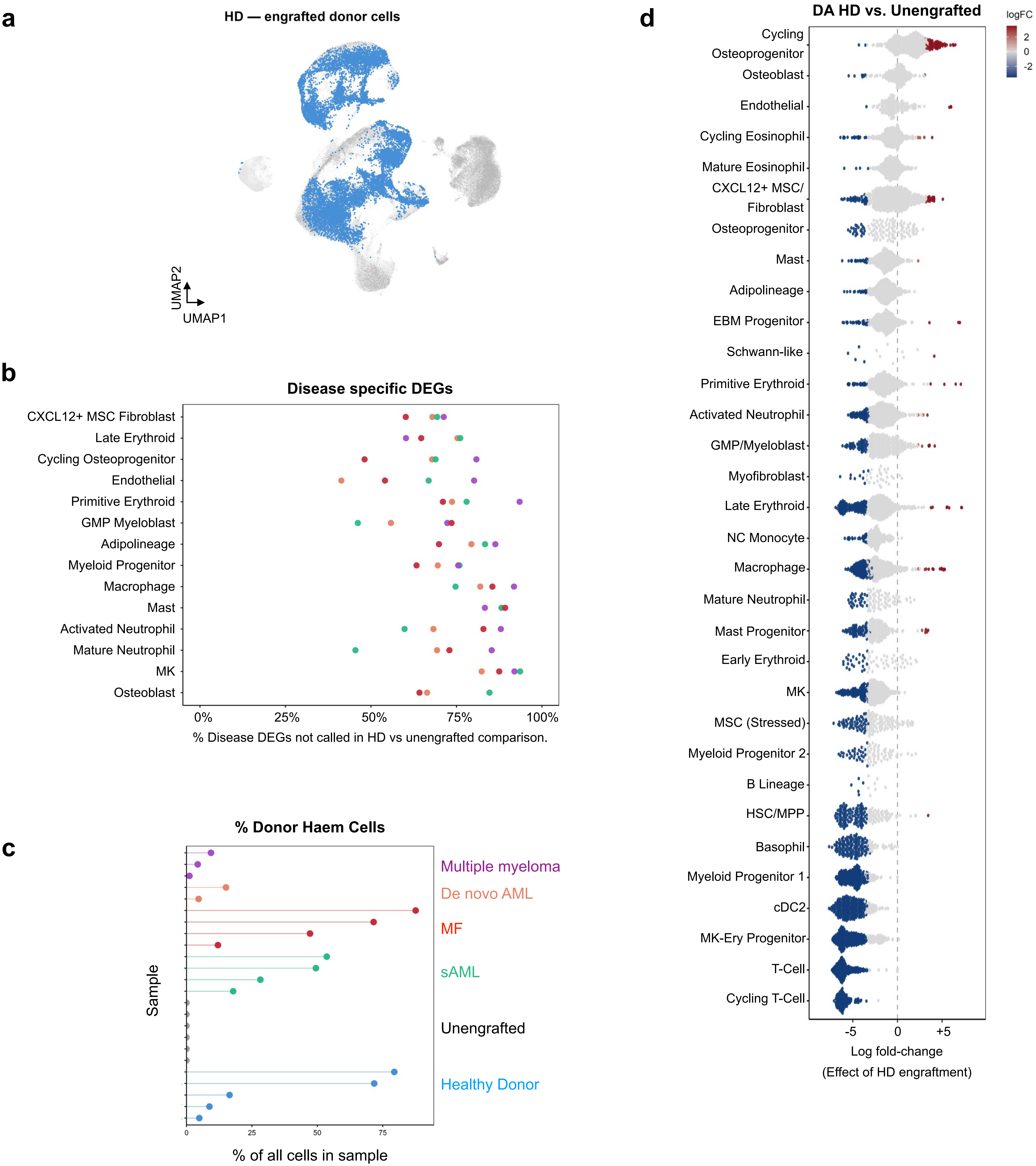

### Supplemental Figure 4

#### Supplementary Figure 4

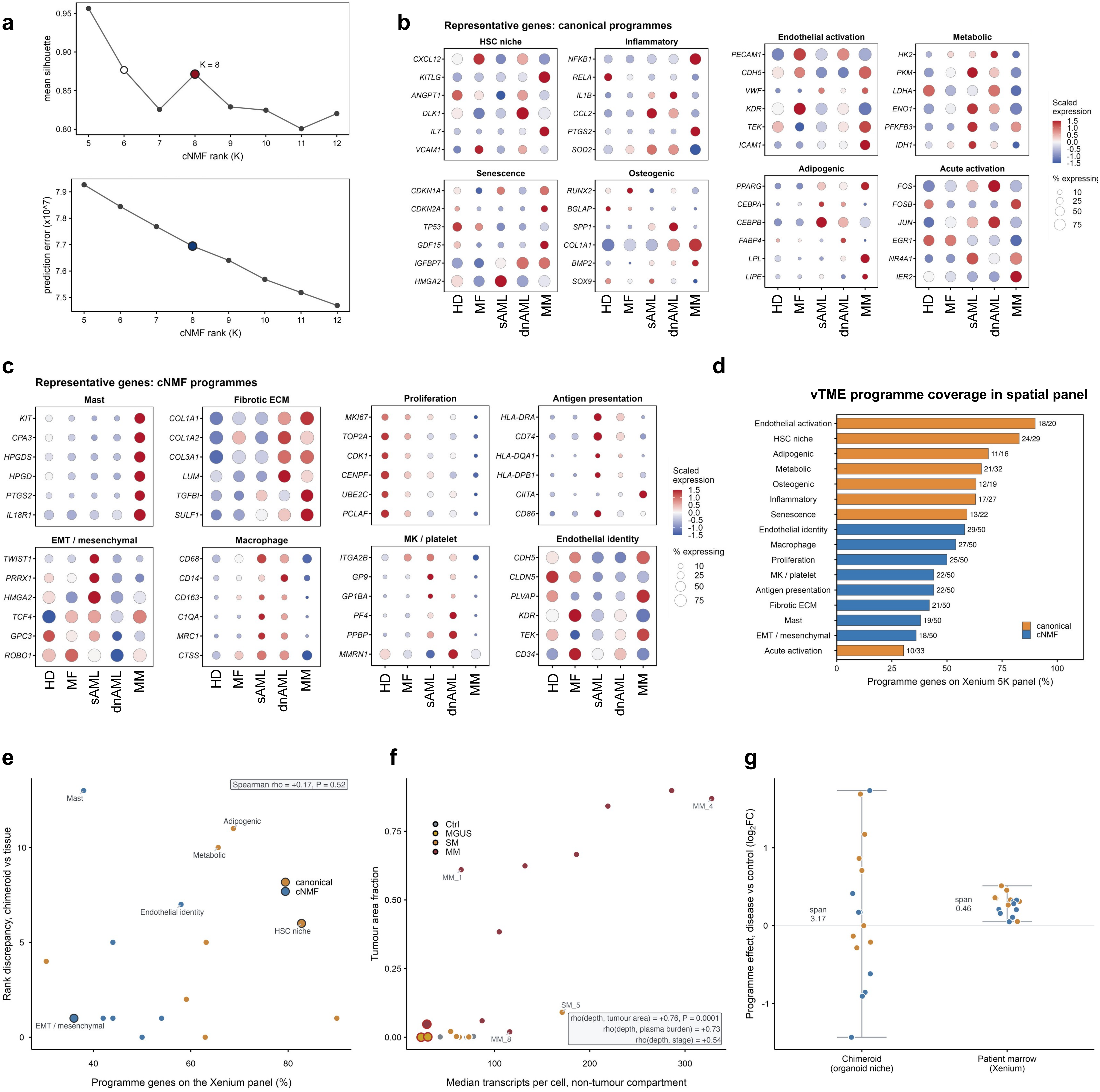

### Supplemental Figure 5

#### Supplementary Figure 5

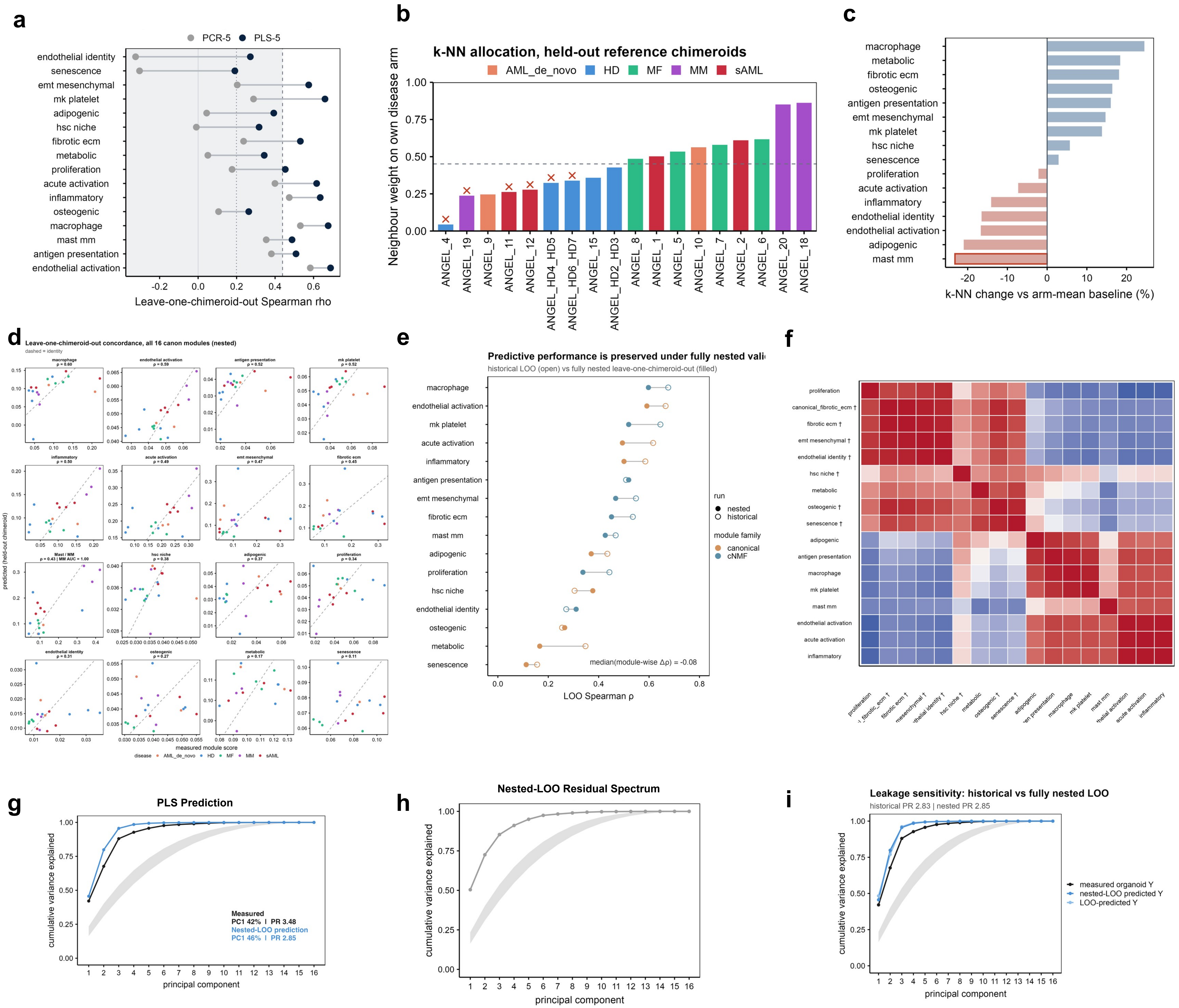

### Supplemental Figure 6

#### Supplementary Figure 6

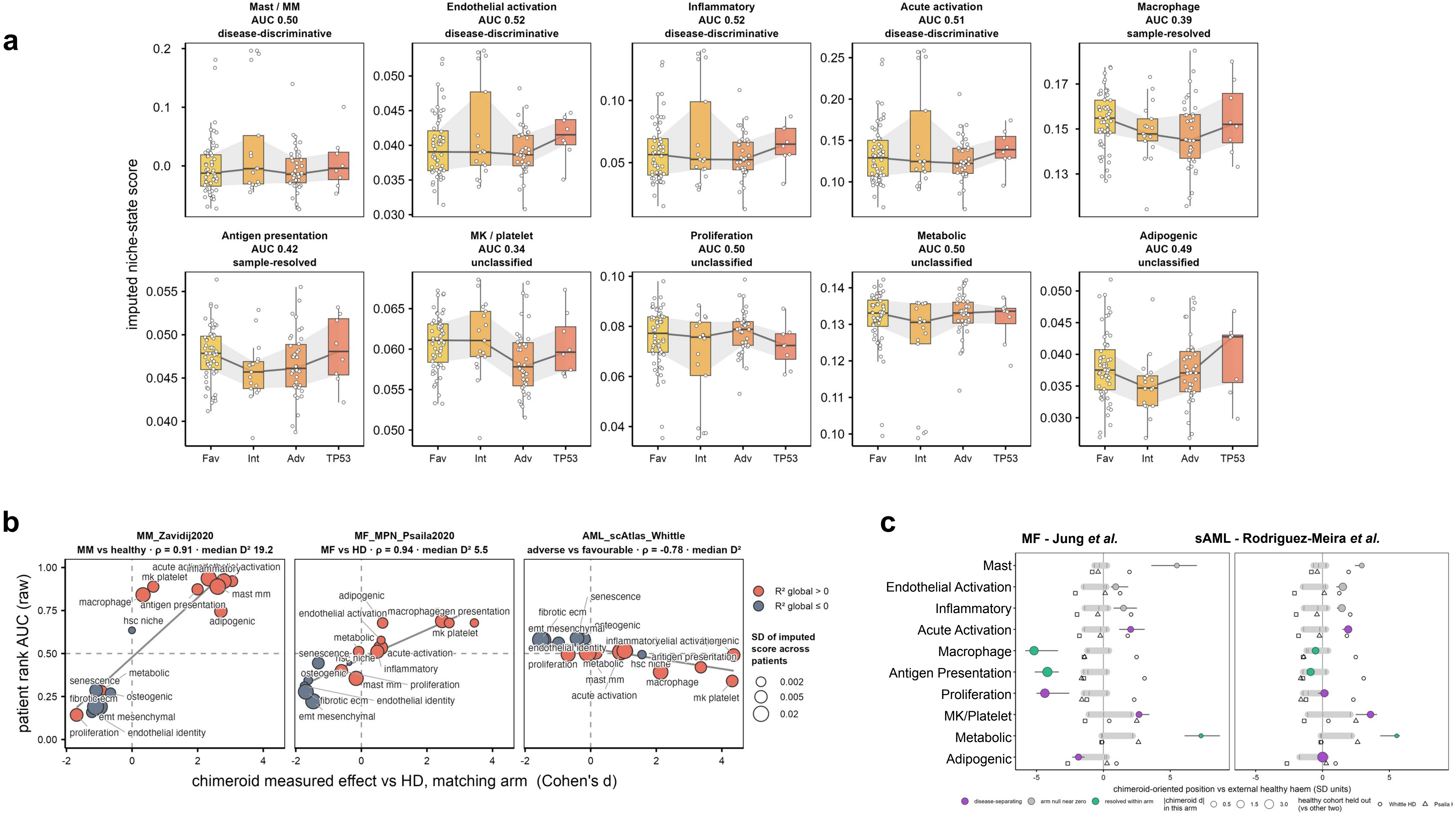

### Supplemental Figure 7

#### Supplementary Figure 7

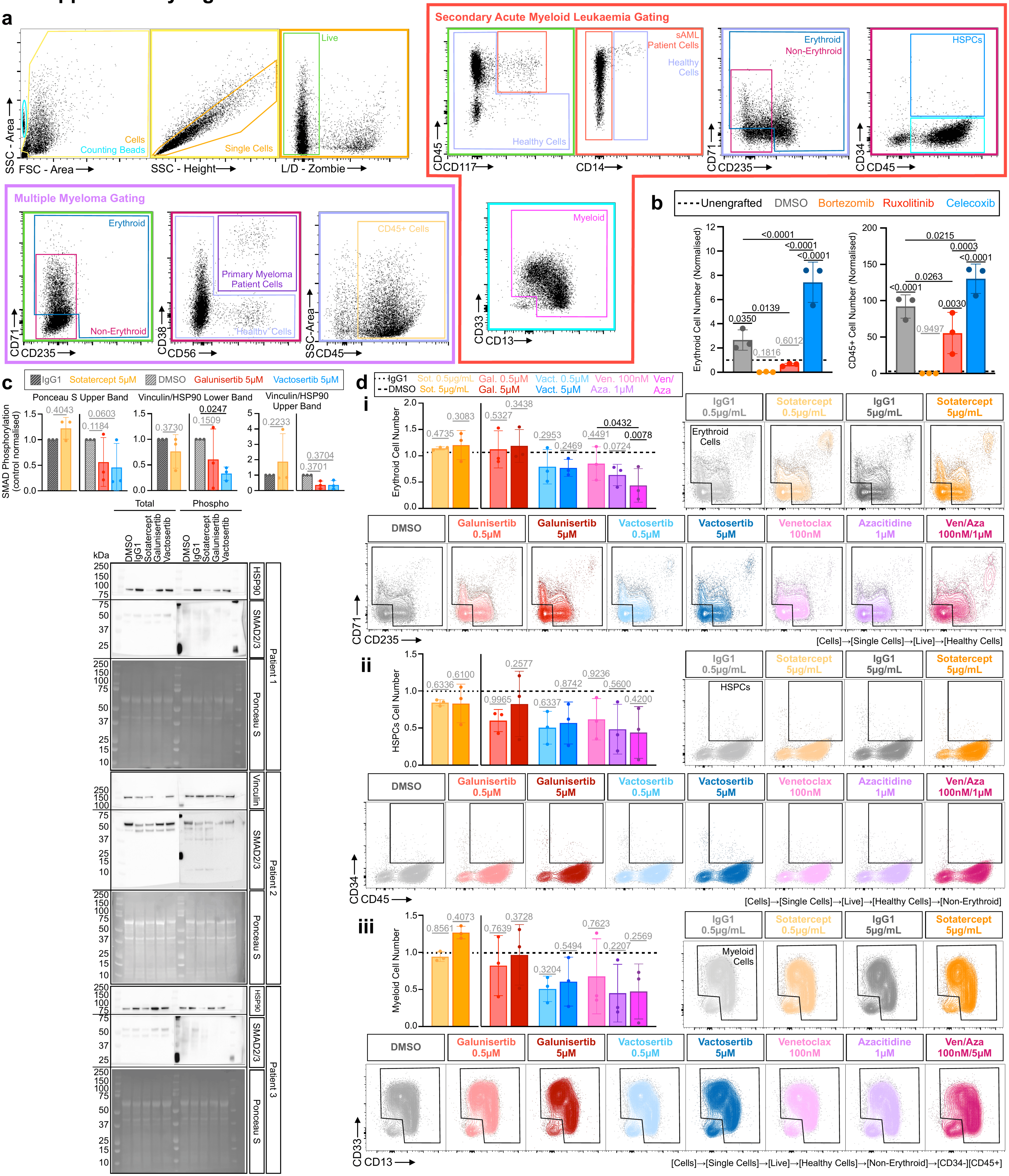

### Supplemental Figure 8

#### Supplementary Figure 8

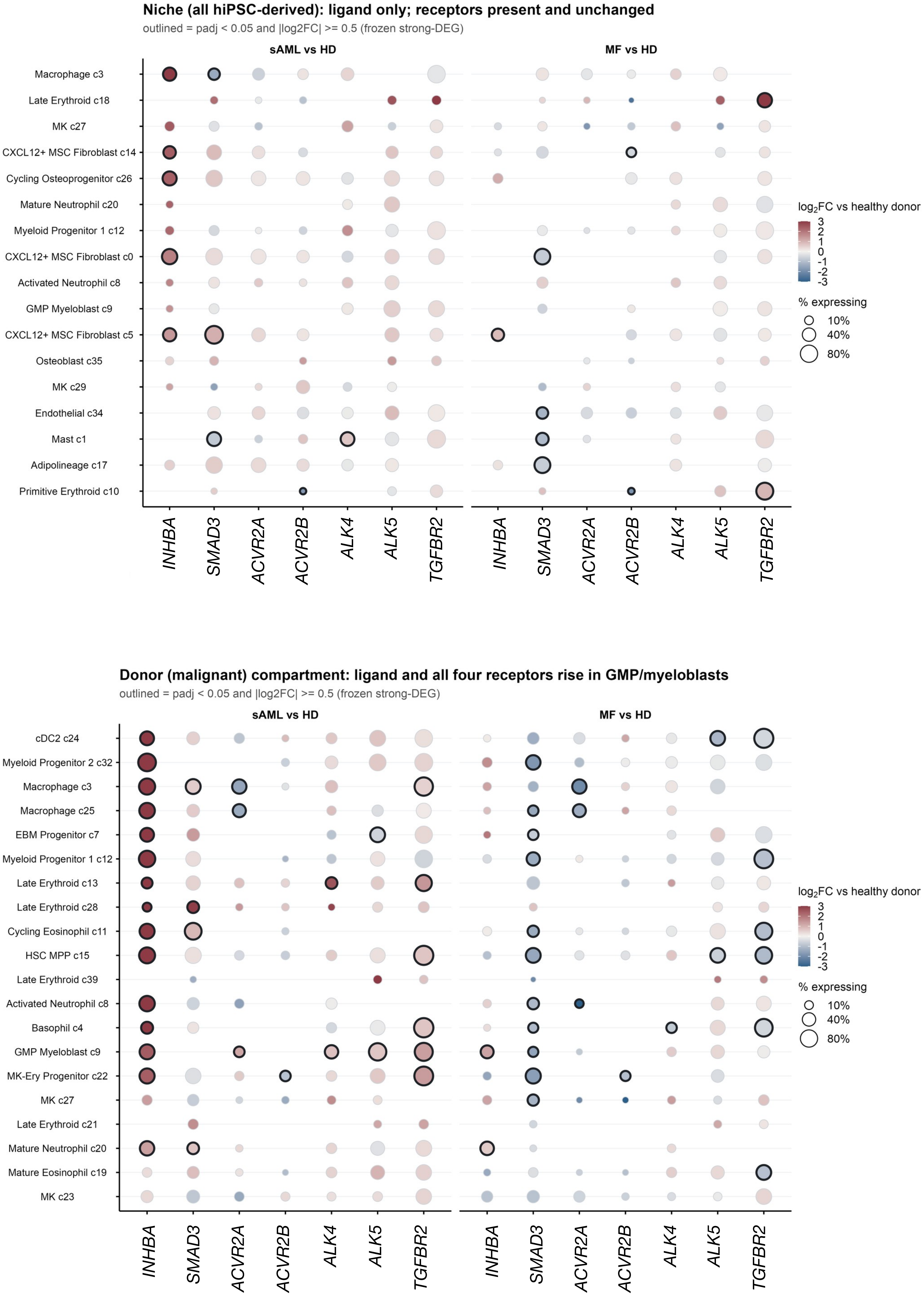
